# A probabilistic language model for phylogenetic timetrees

**DOI:** 10.64898/2026.12.22.775426

**Authors:** Chris Jennings-Shaffer, Ziyue (Cherith) Chen, Kevin Sung, Julia A Palacios, Frederick A Matsen

## Abstract

Phylogenetic trees record population and evolutionary dynamics across scales, from B-cell affinity maturation to viral transmission and macroevolutionary diversification. Traditional likelihood-based models face a tradeoff between biological realism and tractability: simple models are too restrictive for complex dynamics, whereas richer models often have intractable likelihoods. Simulation-based inference bypasses analytical likelihoods, yet existing approaches rely on non-sufficient summary statistics or discriminative tree encoders and do not define a normalized, generative probability distribution over the space of unlabeled timetrees. We introduce `TimetreeLM`, an autoregressive probabilistic language model over unlabeled ranked tree shapes and timetrees. Representing an *n*-leaf tree bijectively as a forward-in-time sequence of *O*(*n*) evolutionary events scales subquadratically to thousands of leaves while extracting training signal from every event in each simulated tree. `TimetreeLM` models lineage attachment as a residual from the universal neutral law shared by homogeneous branching and coalescent processes. A shape-time factorization separates clock-free branching topology from continuous waiting times inside a single differentiable neural likelihood. We prove that this architecture universally approximates any continuous conditional distribution over unlabeled ranked timetrees. Trained once on forward simulations, `TimetreeLM` turns any phylogenetic simulator into a fast, differentiable timetree likelihood supporting Bayesian posterior inference, exact Bayes factors, multi-tree likelihood pooling, and likelihood-based diagnostics. On held-out constant-rate birth–death trees, `TimetreeLM` reproduces exact analytical tree densities to 0.0006 nats per event and approaches the Neyman–Pearson likelihood-ratio ceiling. On viral phylodynamic benchmarks (including a Zurich HIV-1 cluster), it matches fixed-tree Bayesian MCMC while surpassing deep networks trained on 133 × more simulations in model selection and across most parameter estimates. Across empirical macroevolutionary radiations, `TimetreeLM` matches published lineage-heterogeneous MCMC estimates and enables full-tree Bayesian comparison and power analysis for likelihood-free age-dependent speciation models. Heritable rate variation decisively outperforms species-age dependence across 42 bird radiations (both timed and clock-free) and across cetaceans, conifers, and eucalypts in clock-free tree shape. Together, the trained likelihood and its clock-free shape marginal recover non-identifiability ridges via Fisher information analysis, flag clock-calibration artifacts, and map where misspecified branching models fail across tree depth.

## Introduction

A phylogenetic tree records the branching history of a population sample across time. Because demographic and evolutionary processes shape this branching history, phylogenies provide a valuable source of information about the underlying dynamics. Strong host immune selection produces imbalanced ladder-like influenza phylogenies [1], macroevolutionary radiations are consistently more imbalanced than neutral branching predicts [2–4], and B-cell receptor (BCR) lineage trees inside germinal centers reflect clonal expansion and somatic hypermutation [5–7].

Quantitative inference from these trees is ideally founded on a *tree likelihood*: a probability density over phylogenies given evolutionary parameters that supports both likelihood-based and Bayesian inference, exact model comparison, and generative modeling. Yet existing methods cannot evaluate this likelihood for complex, biologically realistic evolutionary processes. (Here *tree likelihood* refers to this density over trees rather than the phylogenetic likelihood of sequence data given a fixed tree.)

Descriptive tree-shape summaries and geometric encodings quantify phylogenetic structure without specifying a probabilistic model over trees. Scalar balance indices, including the Sackin, Colless, and total cophenetic indices [8–10], compress a phylogeny into a single non-sufficient statistic that discards evolutionary signal. On neutral BCR lineages, standard tree-based measures to detect selection versus neutrality yield false positive rates up to 50.3% and 76.7% under mismatched sampling depth and division count [5]. Tree metrics and geometric encodings preserve richer structural information [11, 12], but do not themselves define probability distributions over trees and must be paired with statistical models or simulation-based procedures for parameter inference and hypothesis testing.

Analytically tractable models supply exact tree likelihoods, yet they cover only a narrow range of evolutionary processes. The Yule process, Kingman’s and Tajima’s coalescents, Aldous’s *β*-splitting family, and constant-rate birth–death–sampling models all provide exact tree probabilities or densities [13–18]. However, lineage-homogeneous diversification models all induce the same neutral distribution over branching topologies regardless of evolutionary parameters [17, 19, 20], whereas empirical distributions of node-age rankings depart sharply from lineage-homogeneous birth–death expectations [21]. Adding realistic mechanisms such as non-Markovian age dependence, population structure, or population-size constraints breaks closed-form likelihoods altogether [22–25].

To move beyond analytically tractable likelihoods, deep-learning methods for simulation-based inference (SBI) train directly on forward simulations of evolutionary processes. These discriminative regressors and neural posterior estimators (NPE) often match or exceed maximum-likelihood and Markov chain Monte Carlo (MCMC) baselines on single-tree benchmarks by mapping phylogenies directly to parameters or posteriors [26–34], yet they share four structural limitations. First, although discriminative regressors and NPE can support model comparison and predictive checks through additional simulation or dedicated classifiers, they do not themselves supply an evaluable, normalized tree likelihood. Without an explicit likelihood, they cannot pool log-likelihoods across independent clades, evaluate Bayes factors without retraining a classifier, or support likelihood-based model diagnostics. Second, standard single-tree convolutional neural network (CNN) and summary-statistic pipelines require 10^5^ to 4 × 10^6^ simulated trees per model [26–30] and can fail when empirical phylogenies fall outside the training distribution [31, 33]. Third, feeding branch lengths into a fixed encoder can couple tree structure to branch-length scaling and timing artifacts, so reconstruction errors, near-zero distal branches, or molecular-clock distortions can degrade inference [29, 30, 33]. Fourth, neural likelihood estimation (NLE) has been viewed as difficult to scale to full trees without compressing the phylogeny into low-dimensional summary features [31].

Here we overcome all four limitations by learning a smooth, differentiable proxy likelihood directly over full trees from forward simulations. Rather than mapping an observed tree straight to a parameter estimate or posterior, we simulate trees across parameter space and train a neural network to approximate the simulator’s full tree-space probability density. Once trained, this neural proxy likelihood behaves like an analytical likelihood, supporting both direct likelihood analyses (hypothesis tests, maximum-likelihood fits, and automatic Fisher information) and Bayesian posterior and Bayes factor inference on single or pooled trees without retraining.

To make a full-tree likelihood tractable, we represent phylogenies as unlabeled ranked tree shapes and their timed extensions (unlabeled timetrees). Because evolutionary events unfold in time order, we can build each tree one event at a time, factoring its density autoregressively into a product of discrete branching choices and continuous waiting-time densities. In a rooted binary ranked tree shape, nodes carry a relative time order from root to leaves. In an *isochronous* tree, internal nodes carry ranks 0, …, *n*−2 and all *n* leaves sit at rank *n*−1, whereas in a *fully heterochronous* tree all 2*n*−1 nodes carry a total rank order 0, …, 2*n*−2 (Figure 1a). Our prior work placed both classes in bijection with lower-triangular F-matrices [35–37] and proposed autoregressive entry-by-entry F-matrix probability models intended for neural parameterization [37]. However, serializing an *m* × *m* matrix for transformer attention produces *O* (*n*^2^) tokens with *O* (*n*^4^) attention cost, restricting practical training to roughly 50 leaves.

**Figure 1.**
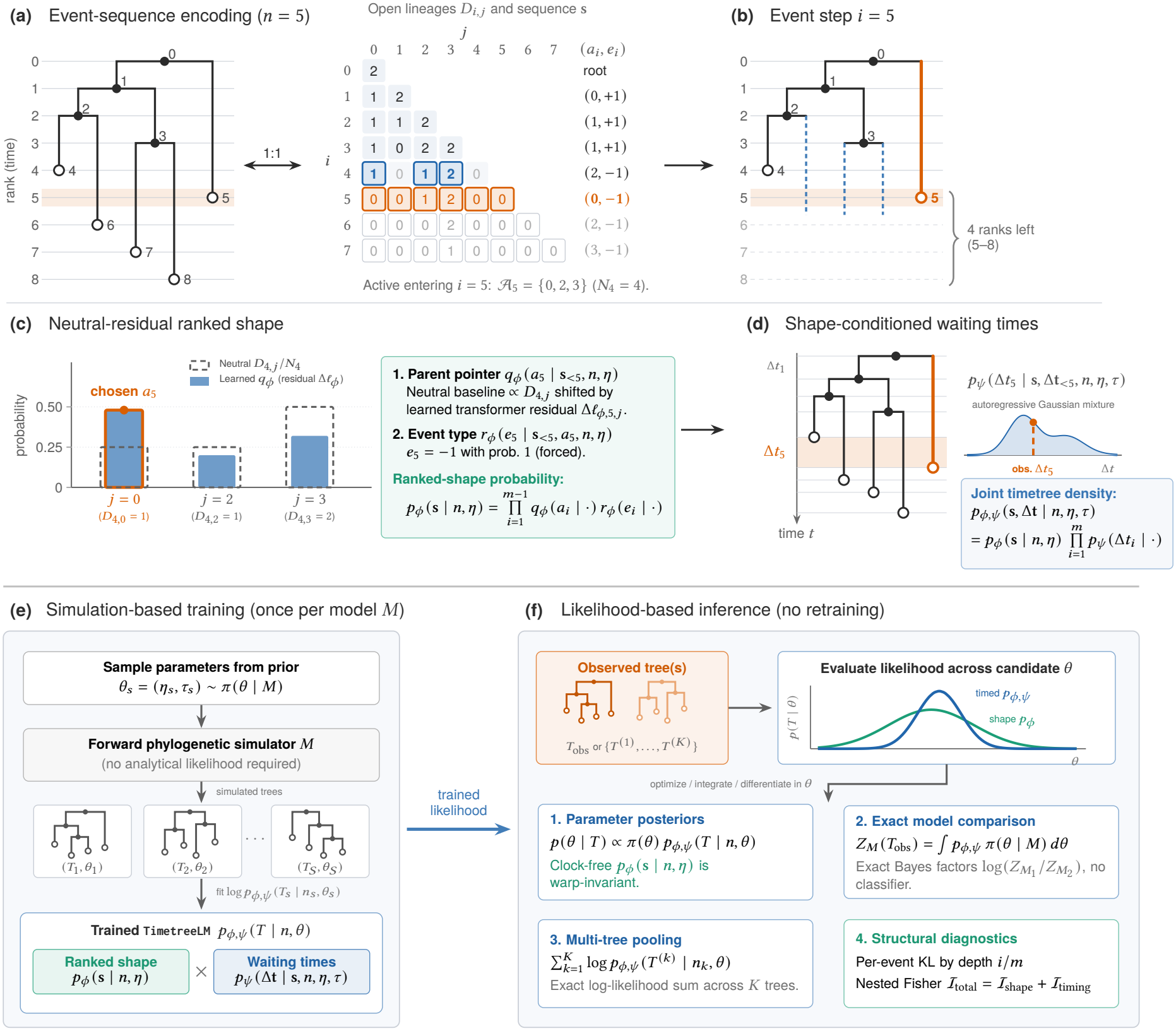
An *O* (*n*) autoregressive event-sequence language model and simulation-based neural likelihood workflow. (a) Event-sequence encoding: a 5-leaf fully heterochronous ranked tree shape (*n* = 5, *m* = 8; filled internal nodes, open leaves) maps bijectively to a length-7 event sequence s and open-lineage counts *D*_*i,j*_ ∈ {0, 1, 2}, with active parents *A*_5_ = {0, 2, 3} (*N*_4_ = 4) entering step *i* = 5. (b) At step *i* = 5, four open lineages must close across the four remaining ranks 5–8, forcing leaf sampling (*e*_5_ = −1). (c) Neutral-residual ranked shape: pointer distribution *q*_*ϕ*_ (blue) shifts mass from the neutral baseline *D*_4,*j*_ / *N*_4_ (dashed) via learned residual Δℓ_*ϕ*,5,*j*_ to select *a*_5_ = 0 (orange); multiplying *q*_*ϕ*_ and *r*_*ϕ*_ across steps yields *p*_*ϕ*_ (s | *n, η*). (d) Shape-conditioned waiting times: an autoregressive Gaussian-mixture head parameterizes each positive waiting time Δ*t*_*i*_ given the full ranked shape s and prior intervals Δt_*<i*_, giving *p*_*ϕ,ψ*_ (s, Δt | *n, η, τ*) . (e) Simulation-based training (trained once per model, then reused without retraining): parameters *θ*_*s*_ = (*η*_*s*_, *τ*_*s*_) ∼ *π*(*θ* | *M*) drive a forward simulator *M* to train the factorized likelihood separating clock-free ranked shape (green) from conditional waiting times (blue). (f) Likelihood-based inference (no retraining): evaluating the trained likelihood *p*_*ϕ,ψ*_ (*T* | *θ*) on one or more observed trees (orange) yields timed and clock-free posteriors, exact Bayes factors without a separate classifier, exact log-likelihood pooling across *K* independent trees, and per-event KL and nested Fisher diagnostics.

To scale this representation to large trees, we introduce `TimetreeLM`, an autoregressive probabilistic language model that represents an *n*-leaf phylogeny as a forward-in-time sequence of *O* (*n*) parent-pointer, event-type, and inter-event waiting-time tokens; it surpasses state-of-the-art deep-learning methods on evolutionary model selection and parameter estimation. Building on bijective tree-shape representations such as binary increasing trees and parent-pointer encodings [36, 38, 39], together with F- and D-matrices [35–37], `TimetreeLM` cuts attention cost to *O* (*n*^2^) with subquadratic empirical scaling through 2,000 leaves. Because each simulated tree supplies *O* (*n*) per-event training targets, it achieves these gains using 133× fewer simulations than single-tree deep networks. Parameterizing the transformer as a learned residual from the universal neutral lineage-attachment law places every model at exact neutrality before training, while a *shape-time factorization* isolates clock-free ranked tree shape from continuous waiting times. We prove that the implemented `TimetreeLM` architecture universally approximates any continuous conditional distribution over unlabeled ranked timetrees, and we derive its exact finite-key-dimension and identifiability limits. On held-out benchmarks, `TimetreeLM` performs near the exact Neyman–Pearson statistical ceiling, and Fisher information from its differentiable likelihood recovers birth–death non-identifiability ridges. Across viral phylodynamics, macroevolutionary radiations, and empirical B-cell receptor tree collections, `TimetreeLM` pairs this trained likelihood with numerical integration for Bayesian posterior estimation, model comparison, and multi-tree pooling, while using the likelihood directly for diagnostic analyses. These diagnostics test robustness to clock distortion, quantify statistical power and parameter identifiability, and localize where misspecified branching models fail.

## Results

### An *O*(*n*) autoregressive event-sequence language model separates tree shape from waiting times

We represent an *n*-leaf ranked tree shape from the root (rank 0) downward as a forward-in-time sequence s = ((*a*_1_, *e*_1_), …, (*a*_*m*−1_, *e*_*m*−1_)) ∈ *S*_*n*_ of length *m*−1, hereafter called the event-sequence (Figure 1a,b; formal bijection in Materials and Methods, Definition 1). Here *m* := *n*−1 for isochronous trees (all non-root events bifurcate) and *m* := 2*n*−2 for fully heterochronous trees (where all non-root bifurcations and leaf-sampling events carry distinct ranks, with the final leaf at rank *m* forced). Each pair (*a*_*i*_, *e*_*i*_) specifies that the *i*-th event is either a bifurcation (*e*_*i*_ = +1) or, in fully heterochronous trees, a leaf sampling (*e*_*i*_ = −1) along an open lineage descending from parent node *a*_*i*_ *< i*.

Conditioned on leaf count *n* and optional evolutionary parameters *θ*, any distribution on *S*_*n*_ factorizes autoregressively into parent-attachment and event-type choices at each step *i*:

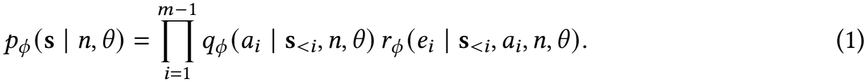

First, the parent-attachment distribution *q*_*ϕ*_ selects an active parent *a*_*i*_ ∈ *A*_*i*_ (a node of rank *j < i* that still has open descendant lineages) given the prefix s_*<i*_. Second, the event-type distribution *r*_*ϕ*_ chooses *e*_*i*_ from the admissible event set ℰ_*i*_: it is identically 1 in isochronous trees and assigns a Bernoulli probability in fully heterochronous trees whenever both branching and leaf sampling remain valid (Figure 1b; Definition 1).

We parameterize *q*_*ϕ*_ and *r*_*ϕ*_ jointly with a shared causal transformer (each step attends only to earlier events) and two output heads, one for each distribution. The transformer encodes the *m* −1 scale-normalized per-event feature vectors (tokens) into hidden states, injecting leaf count *n* and evolutionary parameters *θ* into each layer when conditioned on simulator parameters (Materials and Methods). Under neutral, lineage-exchangeable branching, every open lineage is equally likely to undergo the next event. If active parent *j* ∈ A_*i*_ has *D*_*i*−1,*j*_ ∈ {1, 2} open descendant slots out of *N*_*i*−1_ total open lineages entering step *i*, neutral branching selects *j* with probability *q*^neut^ (*a*_*i*_ = *j* | s_*<i*_ ) = *D*_*i*−1,*j*_ / *N*_*i*−1_. To express non-neutral branching as a deviation from *q*^neut^, we define the unnormalized log-probability (logit) for each active parent *j* ∈ *A*_*i*_ as the neutral term log *D*_*i*−1,*j*_ plus a learned residual Δℓ_*ϕ,i,j*_ :

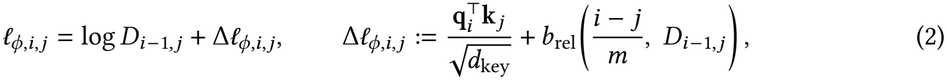

where 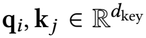 are query and key vectors projected from the transformer hidden states and *b*_rel_ is a learned function of normalized rank lag (*i* − *j*)/*m* and open-slot count *D*_*i*−1,*j*_ . The inner product 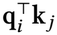 scores parent *j* from the tree history, whereas *b*_rel_ directly reweights *j* by how recently *j* arose (a clock-free proxy for lineage age) and whether *j* already has one child. Because the causal transformer computes each key k_*j*_ once at step *j*, k_*j*_ cannot see whether *D*_*i*−1,*j*_ later drops from 2 to 1, nor can a fixed-rank dot product cheaply express sharp functions of the lag (*i* − *j*) / *m* (Supplementary Figure S3).

Normalizing ℓ_*ϕ,i,j*_ over active parents via softmax yields *q*_*ϕ*_; zero-initializing the residual maps so that Δℓ_*ϕ,i,j*_ ≡ 0 therefore recovers the exact neutral attachment law *q*^neut^ before training. Theorem 1 (Materials and Methods) shows that *q*^neut^ is universal across lineage-exchangeable forward birth–death–sampling processes with arbitrary time-varying rates, Kingman’s and Tajima’s coalescents, and the heterochronous full-cherry coalescent [37]. For fully heterochronous trees, an analogous closed-form baseline initializes the event-type distribution *r*_*ϕ*_ to the exact uniform distribution over all valid sequences of branching and sampling events (Materials and Methods).

`TimetreeLM` extends to unlabeled timetrees *T* = (s, Δt) via a shape-time factorization that separates dimensionless parameters from the overall timescale. Splitting *θ* = (*η, τ*) into dimensionless shape and rate-ratio parameters *η* (such as *R*_0_ or rate dispersion *σ*) and a single timescale *τ >* 0 (such as infectious period 1/*γ* or inverse baseline speciation rate 1/*λ*_0_), we write

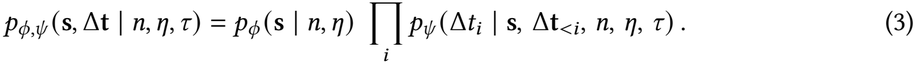

Because ranked tree shape carries no time units, *p*_*ϕ*_ (s | *n, η*) never sees continuous branch lengths and forms an exact clock-free marginal likelihood within the same joint model. A bidirectional encoder first maps the full ranked event-sequence s into per-interval hidden states. Using these hidden states, an autoregressive Gaussian-mixture decoder models each waiting time Δ*t*_*i*_ in terms of the rescaled log coordinate log (*N*_*i*−1_Δ*t*_*i*_ / *τ*), guaranteeing exact equivariance when time units change (Materials and Methods; Supplementary Figure S1b and Table S1).

Training `TimetreeLM` once on simulated trees turns any forward phylogenetic simulator into a fixed, differentiable neural likelihood requiring no retraining at inference (Figure 1e). Placing priors on *η* and *τ* and integrating the trained likelihood by quasi-Monte Carlo over *η* and Gauss–Legendre quadrature over log*τ* yields timed and clock-free Bayesian posteriors, exact Bayes factors, and exact multi-tree pooling (Materials and Methods; Figure 1f). Evaluating and differentiating the trained likelihood directly supports likelihood-ratio tests, maximum-likelihood fits, per-event KL localization, and nested shape-versus-timing Fisher diagnostics.

### TimetreeLM scales subquadratically, approaches the Neyman–Pearson ceiling, and exposes congruence ridges

`TimetreeLM` reproduces exact neutral tree probabilities to floating-point precision before training and closely approximates analytical birth–death densities on held-out test trees after training. By construction, zero-initialized `TimetreeLM` reproduces exact Yule, Kingman, and uniform-event-sequence neutral log-probabilities to relative error ≤ 10^−12^ through *n* = 500 (with cached autoregressive sampling verified To ≤ 10^−11^; Supplementary Section S5). Having verified exact neutral behavior at initialization, we next tested whether trained `TimetreeLM` recovers a nontrivial closed-form density on held-out trees by fitting it to the constant-rate viral birth–death (BD) model. We simulated 30,000 trees across the parameter prior and trained both sub-networks on this shared dataset. To reduce neural training variance, we fit five replicate networks from different random initializations on this training set and combined them into a 5-network ensemble by averaging their per-step conditional distributions, preserving exact normalization (Materials and Methods). We then evaluated this ensemble on the 100 held-out heterochronous birth–death test trees from the PhyloDeep large-tree benchmark (Figure 3 of Voznica et al. [26]; *n* ∈ [200, 500], mean 679.4 intervals per tree). The neural likelihood matched the exact analytical unlabeled birth–death density [17] to a mean absolute error of 0.0006 nats per event (1109.50 vs. 1109.32 nats/tree; per-tree log-likelihood Pearson *r* = 1.00000; full component breakdown in Supplementary Section S5).

Encoding trees as *O* (*n*) event sequences rather than *O* (*n*^2^) matrix cells preserves exact distributional equivalence with F-matrix models while achieving subquadratic empirical scaling across realistic tree sizes. Supplementary Theorem S2 proves that our *O* (*n*) event-level factorization (1) spans the exact same family of ranked-shape distributions as entry-by-entry F-matrix models [37] (verified numerically in Supplementary Section S5 and Table S8). It also cuts self-attention cost from *O* (*n*^4^) to *O* (*n*^2^) and cached autoregressive sampling from *O* (*n*^3^) to *O* (*n*^2^). On fully heterochronous trees ranging from *n* = 50 to *n* = 2,000 tips on an 8 GB GPU, training-step wall time (*O* (*n*^1.83^)), peak memory (*O* (*n*^1.21^)), and cached sampling time (*O* (*n*^1.25^) ) all scale subquadratically (Supplementary Figure S4 and Table S7). At *n* = 50, `TimetreeLM` trains 81× faster and uses 5.9× less memory than a smaller cell-level `FARMRATS` baseline that runs out of memory by *n* = 200, whereas `TimetreeLM` scales smoothly to *n* = 2,000 leaves. Trained directly on empirical human B-cell receptor (BCR) lineage trees (93,627 trees, *n* ∈ [3, 50] ) without any simulator, unconditional `TimetreeLM` beats the best cell-level F-matrix transformers by 0.21–0.45 nats/tree in held-out negative log-likelihood (Supplementary Table S8). Its neutral-deviation diagnostic also isolates sequencing-error polytomies in one empirical BCR dataset (Supplementary Section S6 and Supplementary Figure S5).

We prove that `TimetreeLM` universally approximates any continuous conditional distribution over unlabeled ranked timetrees, whether generated by a Markovian or non-Markovian evolutionary process (Supplementary Section S2, Propositions S1 and S3). For ranked shapes, a sufficiently wide two-block conditioned network approximates any continuous conditional distribution *P* (s | *n, η*) uniformly in KL divergence and *L*^∞^ once *d*_key_ ≥ *m*−1 (Supplementary Proposition S1). For continuous waiting times, the scale-equivariant decoder approximates any continuous scale-equivariant conditional density *p*^*∗*^ (Δt | s, *n, η, τ*) uniformly in *L*^1^ as mixture size and network capacity grow (Supplementary Proposition S3). At fixed key dimension *d*_key_ *< m*−1, forward-in-time pointer keys impose an explicit rank bottleneck (Supplementary Proposition S2). Each node *j* receives its *d*_key_-dimensional key vector k_*j*_ when it arises, before its descendant subtrees exist. When a later step *i* adjusts parent probabilities using events that occurred after rank *j* (for example, inferring that an open lineage belongs to a fast-speciating clade from its sister’s rapid branching), all active parents are reweighted via 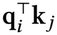, which can *independently* reweight at most *d*_key_ such parents at once. Effects that depend only on parent age or open-slot count bypass this limit through *b*_rel_, and in practice *d*_key_ = 128 suffices through *n* = 700 leaves (Supplementary Figure S2a). At finite mixture size *K*_*m*_, the waiting-time KL divergence is finite if and only if the target intervals have finite second log-moment and differential entropy bounded below, which holds for Yule, birth–death, Gamma, Weibull, and Pareto laws (Supplementary Proposition S3). With *K*_*m*_ = 8, the Gaussian-mixture head approximates non-exponential interval densities (including Weibull and bimodal exponential-mixture distributions) to within ≤ 1.3 × 10^−4^ nats of KL divergence per interval (Supplementary Figure S2b).

An explicit, differentiable tree likelihood directly supports both likelihood-ratio hypothesis testing and local parameter-identifiability analysis. Where exact analytical likelihoods exist, likelihood-ratio tests built from `TimetreeLM` perform near the Neyman–Pearson statistical ceiling (Figure 2a). We tested different values of the basic reproduction number (*H*_0_ : *R*_0_ = 2.0 against *H*_1_ : *R*_0_ = 2.0 (1+*η*)) on constant-rate viral BD with known sampling probability *ρ* = 0.25 and infectious period *τ* = 4.0, across 16 combinations of tip count *n* ∈ {100, 200, 350, 500} and shift *η* ∈ {5%, 10%, 15%, 25%} . In every cell, the trained 5-network ensemble matches the ROC AUC of the exact likelihood-ratio test computed from the closed-form birth–death density [17] within 0.007 (per-tree likelihood-ratio correlation *r* = 0.989–0.999), even at an unseen tree size (*n* = 100, below its [200, 500] training range).

**Figure 2.**
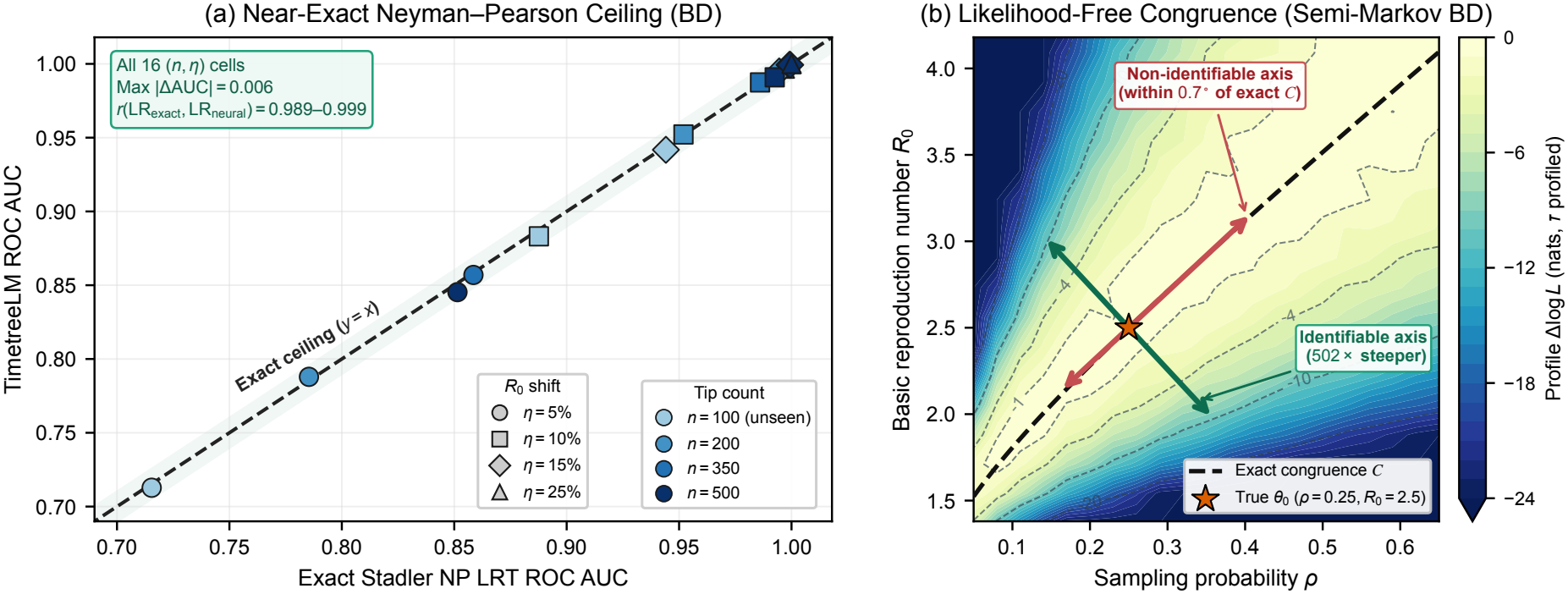
Near-exact Neyman–Pearson efficiency and likelihood-free information geometry of TimetreeLM. (a) Near-exact Neyman–Pearson statistical ceiling on viral BD (known *ρ* = 0.25, 150 trees per hypothesis): trained `TimetreeLM` ROC AUC plotted directly against the exact analytical birth–death likelihood-ratio test across all 16 (*n, η*) cells (shading: ±0.01 around *y* = *x*), matching exact AUC within ≤ 0.007 even at unseen tip count *n* = 100 (*r* = 0.989–0.999). (b) Profile log-likelihood surface and local identifiability axes for a likelihood-free semi-Markov viral BD process (*n* = 300, *τ* profiled; parameters and proof in Supplementary Propositions S4 and S5): although no closed-form likelihood or finite ODE system exists for this simulator, `TimetreeLM` maps its profile log-likelihood landscape and recovers the exact theoretical congruence curve *C* (dashed; true *θ*_0_ marked by star).

**Figure 3.**
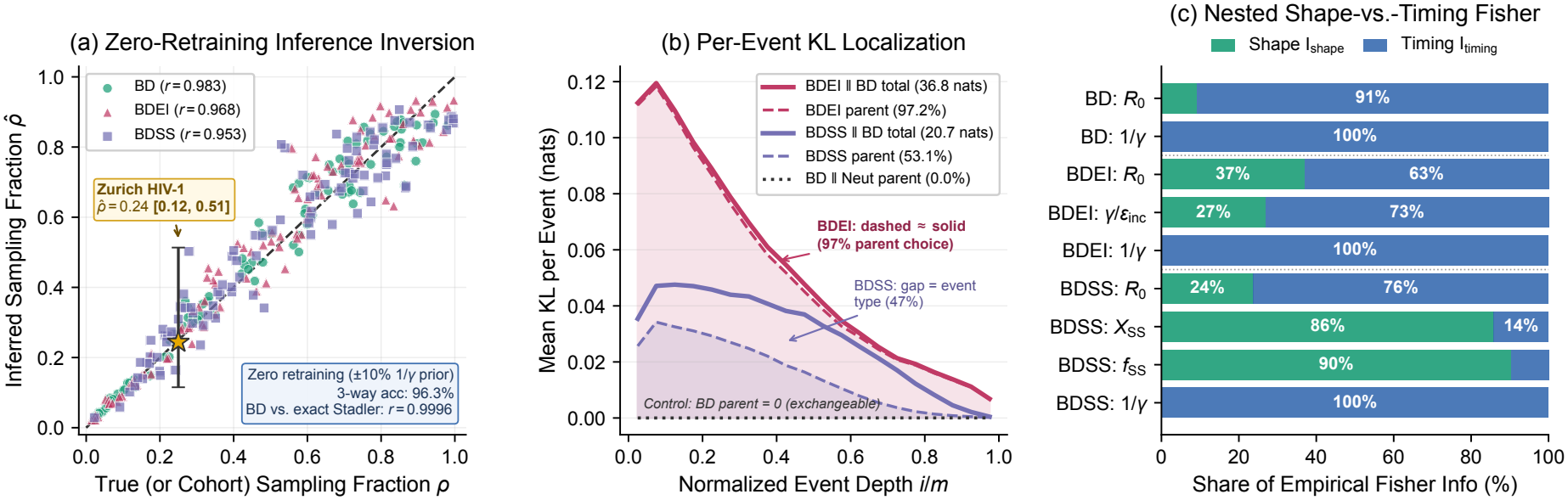
Explicit autoregressive shape-time neural likelihoods enable zero-retraining inference inversion, per-event divergence localization, and nested Fisher decomposition unavailable to discriminative phylodynamic methods. (a) Zero-retraining inference inversion across all 300 PhyloDeep large-tree benchmark trees when sampling fraction *ρ* ∼ Uniform (0.01, 1.0) is unknown and replaced by a clinical ±10% log-normal prior on infectious period 1/*γ*: the same frozen `TimetreeLM` ensembles recover unknown *ρ* across BD (*r* = 0.983, matching exact analytical Stadler BD at *r* = 0.9996), BDEI (*r* = 0.968), and BDSS (*r* = 0.953) with 96.3% 3-way model accuracy, and infer posterior median 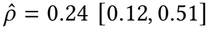 (95% CI) on the empirical Zurich HIV-1 cluster under an external 8.0 yr (±15%) prior (gold star, plotted at the independent cohort estimate *ρ* ≈ 0.25). (b) Additive per-event KL divergence versus normalized event depth *i*/*m* (solid: total KL; dashed: parent-attachment share; model colors match Figure 5): BD versus neutral has 0.0% parent-attachment divergence (confirming lineage exchangeability), BDEI versus BD places 97.2% in early parent attachments, and BDSS versus BD splits 53.1%/46.9% between parent-attachment and event-type (branching vs. sampling) steps. (c) Automatic nested shape-time Fisher decomposition showing that 86% of *X*_SS_ and 90% of *f*_SS_ information reside in clock-free ranked shape, whereas absolute timescale 1/*γ* resides 100% in waiting times.

A central challenge in phylodynamics and macroevolution is parameter non-identifiability, where distinct evolutionary parameter combinations produce identical distributions over trees. Kubo and Iwasa [40] identified parameter submanifolds inducing identical expected lineage-through-time curves under time-varying extant rates, and Stadler and colleagues [41–43] found identical tree distributions for constant-rate, skyline, and sampled-ancestor models with unknown sampling or removal. Louca and colleagues [44, 45] formalized these non-identifiable families generally as congruence classes. No likelihood estimator can separate parameters inside a congruence class, yet a differentiable neural likelihood exposes these symmetries directly through its local information geometry. Along any congruence submanifold *C*, a population-optimal `TimetreeLM` stays constant, placing the tangent to *C* inside the nullspace of its Fisher information matrix (Supplementary Proposition S4).

Even when a model admits no closed-form likelihood or finite ODE system, `TimetreeLM` recovers its likelihood landscape and local information geometry directly from forward simulations (Figure 2b). To test this neural information geometry against an exact benchmark, we extend Stadler’s sampling-rescaling symmetry to any lineage-heterogeneous birth–death–sampling process whose state transitions occur only along branches, with both daughters inheriting the parent’s state at transmission (Supplementary Proposition S5). As a concrete instance, we simulated a two-state semi-Markov viral birth–death (semi-Markov BD) model, in which lineages switch between slow and fast event-rate states (scaling transmission, removal, and sampling rates together) after non-exponential (Weibull) dwell times rather than memoryless exponential times. Unlike homogeneous birth–death models, this process generates strongly non-neutral ranked shapes (separating from constant-rate BD by shape alone with ROC AUC = 1.000) and lacks any closed-form likelihood or finite ODE system (unlike Markovian multi-type birth–death models). Nevertheless, it retains an exact 1D congruence curve *C* when sampling probability *ρ* is unknown. On 300-tip trees, the trained 5-network ensemble stays nearly flat across *ρ*^′^ ∈ [0.05, 0.65] along *C* (mean shift 0.21 nats/tree), while its profile Fisher eigenvector aligns with *C* within 0.7^°^ with 502× steeper transverse curvature (Figure 2b). Constant-rate viral BD shows the same alignment against its closed-form likelihood surface (*r* = 0.996, 0.5^°^; Supplementary Section S2).

### Neural likelihoods surpass phylodynamic deep networks with 133× fewer simulations, invert inference without retraining, and expose rounding artifacts

On the PhyloDeep large-tree viral phylodynamics benchmark (*n* ∈ [200, 500] ) [26], parameter-conditioned `TimetreeLM` outperforms PhyloDeep in model selection and matches or surpasses PhyloDeep and fixed-tree BEAST2 MCMC across most parameter-estimation targets, using 133× fewer simulated trees (Table 1). We evaluated 5-member `TimetreeLM` ensembles across three compartmental epidemic models: constant-rate birth–death (BD), birth–death with an exposed compartment (BDEI), and birth–death with superspreading (BDSS). These models are parameterized by *R*_0_, infectious period 1/*γ*, BDEI incubation period 1/*ε*_inc_ (ratio *γ*/*ε*_inc_), BDSS superspreading ratio *X*_SS_ and fraction *f*_SS_, and known sampling probability *ρ*. For each epidemic model, both the ranked-shape and waiting-time ensembles trained on the same 30,000 simulated trees (133× fewer than PhyloDeep’s 4×10^6^ trees per model for CNN-CBLV and FFNN-SS). For each test tree, we pair the trained neural likelihood with the uniform simulation prior via numerical quadrature, selecting the model with the highest Bayesian marginal likelihood (log-evidence) and estimating parameters by posterior means and 90% credible intervals (Materials and Methods). We evaluated this Bayesian inference on the published PhyloDeep large-tree test set of 300 dated trees (100 per model, from Figure 3 of Voznica et al. [26]) alongside published CNN-CBLV, FFNN-SS, and fixed-tree BEAST2 MCMC posterior medians (Table 1).

**Table 1.** PhyloDeep large-tree viral phylodynamics benchmark (300 dated trees from Figure 3 of Voznica et al. [26], *n* ∈ [200, 500] ). Parameter rows report mean relative error (MRE) followed by the Pearson correlation (*r*) between true and estimated parameters in parentheses. `TimetreeLM` shape discards all branch lengths and `TimetreeLM` timed uses the full shape-time likelihood (3); both perform Bayesian inference via numerical quadrature under the uniform simulation prior, selecting models by marginal log-evidence and reporting posterior means. Published CNN-CBLV, FFNN-SS, and BEAST2 predictions are taken from Voznica et al. [26]. In that study, BEAST2 runs MCMC over epidemiological parameters with each dated tree and *ρ* fixed (`BDSKY` for BD; two-state ODE `BDMM` for BDEI and BDSS) and reports posterior medians. ^*^BEAST2 converged on 98/100 BDEI trees and ^†^85/100 BDSS trees (non-converged chains excluded; BDSS *f*_SS_ MRE 1.069 is computed directly from the released `BEAST2.csv.gz` predictions, which include six chains with *f*_SS_ *>* 0.5; median RE is 0.221, and Voznica et al. Fig. 3c reports 0.43).

| Metric | TimetreeLM<br>shape | TimetreeLM<br>timed | CNN-CBLV | FFNN-SS | BEAST2 |
|---|---|---|---|---|---|
| Training trees / model | 30,000 | 30,000 | 4,000,000 | 4,000,000 | — |
| 3-way model accuracy (%) | 95.0 | **97.0** | 91.7 | 91.7 | — |
| Per-class (BD/BDEI/BDSS) | **97** / 92 / 96 | **97** / **97** / **97** | 91 / 88 / 96 | 93 / 86 / 96 | — |
| BD *R*<sub>0</sub> | 0.078 (0.962) | **0.062** (0.976) | 0.073 (0.970) | 0.070 (0.972) | 0.065 (0.975) |
| BD 1/*γ* | — | **0.053** (0.988) | 0.064 (0.985) | 0.062 (0.985) | 0.056 (0.987) |
| BDEI *R*<sub>0</sub> | **0.079** (0.953) | 0.080 (0.948) | 0.090 (0.937) | 0.082 (0.948) | 0.097<sup>*</sup> (0.921) |
| BDEI 1/*γ* | — | **0.086** (0.976) | 0.100 (0.962) | 0.103 (0.962) | 0.299<sup>*</sup> (0.740) |
| BDEI 1/*ε*<sub>inc</sub> | — | **0.119** (0.983) | 0.132 (0.976) | 0.126 (0.980) | 0.189<sup>*</sup> (0.964) |
| BDEI *γ*/*ε*<sub>inc</sub> | **0.188** (0.938) | **0.188** (0.943) | 0.204 (0.910) | 0.211 (0.917) | 0.236<sup>*</sup> (0.751) |
| BDSS *R*<sub>0</sub> | 0.097 (0.931) | **0.086** (0.942) | 0.095 (0.937) | 0.091 (0.940) | 0.114<sup>†</sup> (0.921) |
| BDSS 1/*γ* | — | **0.083** (0.978) | 0.086 (0.971) | 0.086 (0.972) | 0.097<sup>†</sup> (0.975) |
| BDSS *X*<sub>SS</sub> | 0.125 (0.885) | 0.120 (0.896) | 0.128 (0.891) | **0.110** (0.908) | 0.214<sup>†</sup> (0.856) |
| BDSS *f*<sub>SS</sub> | 0.297 (0.607) | 0.303 (0.584) | 0.259 (0.594) | **0.252** (0.579) | 1.069<sup>†</sup> (−0.078) |

Even without branch lengths, clock-free `TimetreeLM` outperforms both PhyloDeep architectures on 3-way model selection (95.0% vs. 91.7%) while maintaining well-calibrated 90% credible-interval (CI) coverage (81%–96%; Table 1). Appending the waiting-time decoder raises accuracy to 97.0%, cutting classification error by 64% relative to CNN-CBLV and FFNN-SS (3.0% vs. 8.3%). Across all ten continuous parameter targets, timed `TimetreeLM` beats converged BEAST2 on all ten targets, beats CNN-CBLV on nine of ten, beats FFNN-SS on eight of ten, and achieves well-calibrated untempered 90% CI coverage across every target (84%–97%). It trails PhyloDeep only on superspreader fraction *f*_SS_ and FFNN-SS on *X*_SS_. Moreover, BEAST2 evaluates the multitype birth–death likelihood via model-specific numerical ODE integration [23] and failed to converge on 15/100 BDSS trees, whereas `TimetreeLM` applies one generic architecture trained purely from forward simulations.

Because `TimetreeLM` learns the full joint likelihood *p*_*ϕ,ψ*_ (*T* | *R*_0_, 1/*γ*, …, *ρ*) rather than a fixed-direction regression from (*T, ρ*) to parameters, the same frozen networks can invert the inference problem at test time with zero retraining (Figure 3a). In outbreak surveillance, sampling fraction *ρ* is often uncertain, whereas external epidemiological information is routinely used to constrain the infectious duration 1/*γ* [46]. Discriminative networks such as CNN-CBLV and FFNN-SS hardwire *ρ* as an input feature and cannot infer *ρ* or incorporate an external 1/*γ* prior without retraining. Supplying a guessed midpoint 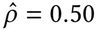 or a 2× underestimate 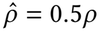 raises their *R*_0_ MRE from 0.070–0.095 to 0.199–0.265 across the 300 benchmark trees. By contrast, placing a uniform prior on *ρ* ∈ [0.01, 1.0] and a clinical ±10% log-normal prior log (1/*γ*) ∼ *N* (log*τ*_true_, 0.10^2^) on the frozen `TimetreeLM` ensembles preserves 96.3% 3-way model accuracy and holds *R*_0_ MRE to 0.042–0.069. Under this inverted prior, the same ensembles recover unknown *ρ* accurately across BD (*r* = 0.983, MRE 0.099), BDEI (*r* = 0.968, MRE 0.125), and BDSS (*r* = 0.953, MRE 0.142; Figure 3a). On constant-rate BD, these inverted neural posterior means match exact analytical Stadler BD inference to *r* = 0.9996 (MAE = 0.0057 for *ρ, r* = 0.9998 for *R*_0_). Fixing 1/*γ* = *τ*_true_ yields identical 96.3% 3-way accuracy and *ρ* correlations *r* = 0.955–0.983, with 87%–96% 90% CI coverage for *ρ*. Applying the same zero-retraining inversion to the empirical Zurich HIV-1 cluster below with *ρ* unknown and an external prior log (1/*γ*) ∼ *N* (log 8.0, 0.15^2^) yr recovers posterior median 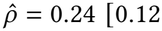, 0.51] (95% CI), closely matching the independent Swiss HIV Cohort estimate (*ρ* ≈ 0.25 [26]). Under this inverted prior, BDSS remains decisively favored (log BF = +18.27 over BD, +31.92 over BDEI), and centering the prior at BEAST2’s published 9.4 yr estimate gives consistent intervals (0.30 [0.17, 0.54] at ±10%; 0.28 [0.18, 0.42] fixed).

Beyond model selection and parameter estimation, `TimetreeLM` pinpoints where competing epidemic models diverge by decomposing total Kullback–Leibler (KL) divergence additively over event steps *i* = 1, …, *m*−1, indexed by normalized rank *i*/*m* (Materials and Methods; Figure 3b). At each step, this divergence splits into a parent-attachment share (which active lineage acts next) and an event-type share (whether the next event is transmission or sampling). As a validation check, constant-rate BD versus the uniform-event-sequence neutral baseline (untrained, zero-initialized `TimetreeLM`) exhibits 0.0% parent-attachment divergence (0.01 of 145.40 nats/tree), confirming exact lineage exchangeability (Theorem 1). By contrast, 97.2% of KL (BDEI ∥ BD) (36.8 nats/tree) concentrates in early parent attachments (*i*/*m* ≈ 0.1), reflecting the refractory exposed period during which newly infected lineages cannot immediately transmit. Meanwhile, KL (BDSS ∥ BD) (20.7 nats/tree) splits nearly evenly between parent-attachment (53.1%) and event-type (46.9%) steps, because superspreaders generate both clustered transmission bursts along individual lineages and altered branching-versus-sampling balance. For viral phylodynamics, this localization identifies which parts of a phylogeny carry the signal for a given mechanism. Detecting an incubation period hinges on resolving early internal branching near the root, whereas detecting superspreading draws distributed evidence from both clade asymmetry and event-type balance across the tree.

Also working directly from the trained likelihood, factoring the joint density into clock-free ranked shape and conditional waiting times partitions the Fisher information matrix additively as ℐ_total_ (*θ*) = ℐ_shape_ (*θ*) + ℐ_timing_ (*θ*) (Materials and Methods; Figure 3c). As expected, the absolute infectious period 1/*γ* resides 100% in waiting times across all three models, and constant-rate BD draws 91% of its *R*_0_ information from waiting times. Superspreading parameters show the opposite pattern, residing predominantly in clock-free ranked shape (86% for *X*_SS_ and 90% for *f*_SS_), whereas BDEI draws substantial signal from both components (37% shape for *R*_0_ and 27% for *γ*/*ε*_inc_). This full-tree partition reconciles a long-standing tension in viral phylodynamics: earlier studies showed that contact heterogeneity imprints on tree topology [47, 48], yet scalar balance indices lose power or suffer sampling-time biases on heterochronous trees and correlate weakly with epidemiological parameters [49–52]. By modeling the complete heterochronous ranked tree shape rather than scalar imbalance summaries, `TimetreeLM` recovers strong clock-free signal for superspreading. At the same time, it confirms that absolute rates and incubation-to-infectious ratios depend heavily on dated branch lengths [52] and remain vulnerable to branch-length and reconstruction errors [29,47] (though severe polytomies in slowly mutating outbreaks still degrade branching order itself [30]).

In outbreak surveillance and comparative epidemiology, multiple independent transmission clusters often arise from the same pathogen dynamics, yet discriminative networks that map one tree to a point estimate can only average noisy per-tree predictions rather than combine statistical evidence directly. Because `TimetreeLM` supplies an explicit likelihood over tree space, pooling evidence across *K* independent outbreaks sharing parameters reduces to summing their log-likelihoods inside the same Bayesian quadrature (Materials and Methods). We tested pooling across *K* ∈ {1, 5, 20} replicate outbreaks (20 groups per model, 1,200 trees; Supplementary Table S3). Exact log-likelihood pooling lifts timed model selection accuracy from 98.3% at *K* = 1 to 100.0% by *K* = 5 and outperforms averaged PhyloDeep estimates on all ten parameter targets at both *K* = 5 and *K* = 20. By *K* = 20, exact pooling roughly halves parameter error relative to averaging PhyloDeep predictions (for example, cutting BDSS *X*_SS_ MRE from 0.086–0.104 to 0.040). Bayesian 90% credible-interval coverage remains well calibrated without post-hoc adjustment, averaging 87.0% across all ten targets at *K* = 20 and matching exact Stadler BD coverage.

Applying the same trained ensembles directly to the empirical Zurich HIV-1 subtype B transmission cluster (*n* = 200 dated tips, *ρ* = 0.25 [26]) confirms superspreading and demonstrates the diagnostic value of separating ranked shape from waiting times. Inspection of the published dated tree reveals 18 near-zero inter-event waiting times caused by 0.01 yr sampling-date rounding. After resolving these artificial ties across replicates (Materials and Methods; full posteriors in Supplementary Section S3), timed `TimetreeLM` decisively favors BDSS over BD (log BF = +19.42) and BDEI ( +19.36), corroborated by clock-free ranked shape alone ( +3.61 over BD, +21.08 over BDEI). Timed BDSS posterior medians and 95% CIs closely match published fixed-tree BEAST2 BDMM MCMC [26] without bespoke ODE integration, including *R*_0_ = 1.56 [1.30, 1.89] (BEAST2 1.41 [1.14, 1.72]) and infectious period 1/*γ* = 9.62 [7.74, 12.27] yr (BEAST2 9.4 [7.6, 11.7] yr), with *X*_SS_ bounded above by the PhyloDeep training box cap of 10. By contrast, scoring the raw published tree with all 18 artificial ties intact flips the timed BDSS-versus-BDEI log-Bayes factor from +19.36 to −24.49 and pulls 1/*γ* down to 8.10 yr. Meanwhile, the clock-free ranked-shape marginal stays essentially invariant (Supplementary Section S3), so comparing timed and clock-free evidence immediately flags the rounding artifact.

### Shape-time neural likelihoods reveal macroevolutionary rate heterogeneity and enable Bayesian comparison of likelihood-free diversification models

Empirical species radiations are consistently more imbalanced than lineage-homogeneous diversification models predict [4, 22, 33], raising a central question: does this imbalance come from heritable diversification rates passed along clades, or from species-age effects in which a lineage’s speciation rate depends on its own age rather than its ancestor’s rate? Comparing these mechanisms directly on full timetrees has been blocked by likelihood intractability: lineage-heterogeneous models such as ClaDS2 [53, 54] require bespoke numerical-ODE or data-augmentation MCMC, while age-dependent speciation (ADS) [22] has no tractable full-tree likelihood or MCMC sampler at all. To test both hypotheses in one framework, we trained 5-member `TimetreeLM` ensembles on 30,000 simulated isochronous trees per model (*n* ∈ [50, 700]) across five diversification models: constant-rate birth–death (CRBD), diversity-dependent diversification (DD), protracted speciation (Protracted [55–57]), lineage-heterogeneous ClaDS2 (hereafter ClaDS, with rate dispersion *σ*, trend α, and turnover *ε*), and Weibull ADS (with Weibull shape *ϕ*_*s*_ and turnover *ε*; priors in Supplementary Table S6). As in viral phylodynamics, we compute Bayesian marginal evidences and posterior means by numerical quadrature, marginalizing the root timescale *τ* = 1/*λ*_0_ under a scale-invariant prior so every Bayes factor is independent of geological time units (Materials and Methods).

On held-out simulations (1,000 test trees; Supplementary Table S4), a trained CRBD shape network stays within 0.0001 nats/tree of the analytical Yule distribution, confirming that `TimetreeLM` does not overfit spurious shape signal when none exists. Under Bayesian model selection, `TimetreeLM` correctly identifies the generating model with 84.6% 4-way accuracy (CRBD/DD/Protracted/ClaDS) and 80.8% 5-way accuracy with ADS, separating the two competing mechanisms for tree imbalance. In a direct pairwise comparison between heritable-rate (ClaDS) and age-dependent (ADS) diversification, neural Bayes factors distinguish ClaDS from ADS with 95.3% accuracy on unlabeled timetrees and 89.5% accuracy from clock-free ranked shapes alone. On strictly likelihood-free ADS trees with extinction, where Hagen et al. [22] fit only *ϕ*_*s*_ under zero extinction via summary statistics, `TimetreeLM` jointly recovers both Weibull shape *ϕ*_*s*_ (*r* = 0.974) and extinction turnover *ε* (*r* = 0.610). On ClaDS trees, it similarly recovers dispersion *σ* (*r* = 0.809) and trend *α* (*r* = 0.854; full RMSEs and shape-only metrics in Supplementary Table S4). Nested Fisher decomposition confirms that most ClaDS information resides in clock-free ranked shape (94% for *σ*, 70% for α), ADS splits signal nearly evenly between shape and timing, and Protracted signal resides 100% in waiting times (Figure 4a). Accordingly, under a quadratic fossil-dating warp (*t ↦ t* ^2.0^), timed ClaDS *σ* recovery falls from *r* = 0.795 to 0.505, whereas clock-free ranked shapes stay bit-for-bit invariant (*r* = 0.699 for ClaDS *σ* and 0.981 for ADS *ϕ*_*s*_ ).

**Figure 4.**
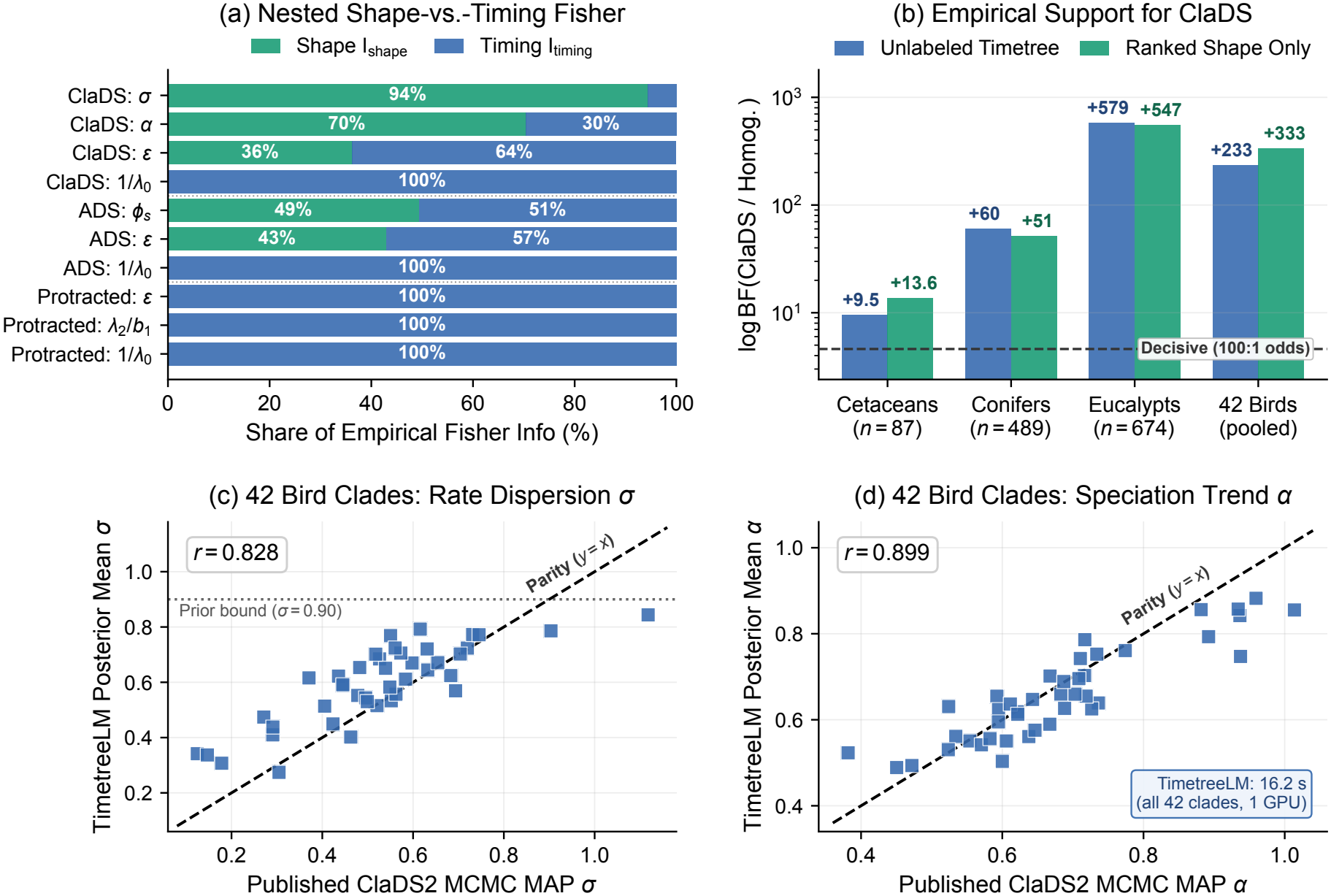
TimetreeLM enables differentiable diagnostics on likelihood-free models, exact multi-clade Bayes factor pooling, and rapid parity with ClaDS2 MCMC. (a) Automatic shape-versus-timing Fisher decomposition across models with ODE-evaluated likelihoods (ClaDS, Protracted) and a strictly likelihood-free non-Markovian simulator (ADS): 94% of ClaDS *σ* and 70% of *α* information reside in clock-free ranked shape, ADS splits *ϕ*_*s*_ (49%) and *ε* (43%) across shape and timing, and 100% of Protracted information lies in waiting times. (b) Clock-free (green) and timed (blue) log-Bayes factors favoring ClaDS over the best lineage-homogeneous model (CRBD/DD) across single clades [33] and exact multi-clade log-evidence pooling over 42 Jetz bird clades (where ClaDS also beats likelihood-free ADS by +282.8 timed and +239.7 shape-only nats). (c,d) Per-clade timed `TimetreeLM` posterior means versus published ClaDS2 MCMC MAP estimates across all 42 bird clades for *σ* (*r* = 0.828, c; dotted line marks training prior upper bound *σ* = 0.90) and *α* (*r* = 0.899, d; single-stage screening finishes in 16.2 s on one GPU at *r* = 0.821 and 0.894 before three-stage `float32` refinement).

We next asked whether heritable rates or age dependence resolve an empirical model-adequacy gap flagged by a recent deep-learning study [33], whose lineage-homogeneous models consistently under-predicted tree imbalance on three benchmark radiations. Across all three clades, both unlabeled timetrees and clock-free ranked shapes decisively favor ClaDS over CRBD and DD (log BF ≥ +9.5) as well as over Protracted (log BF ≥ +6.8 timed, ≥ +13.6 shape-only; Figure 4b and Supplementary Table S5). Because a high Bayes factor measures only relative preference among candidate models, we also ran posterior predictive checks by simulating trees from each model’s posterior and testing whether the 95% interval of normalized Colless imbalance brackets the observed tree. Homogeneous posteriors under-predict imbalance on all three clades (matching the inadequacy noted by Gutiérrez de la Peña et al. [33]), whereas ClaDS resolves it on cetaceans (0.164 vs. [0.062, 0.293]) and eucalypts (0.060 vs. [0.019, 0.087]; Supplementary Table S5). On conifers, where Gutiérrez de la Peña et al. [33] noted recent radiations with near-zero terminal branches alongside clade-specific trajectories, timed ClaDS fits an accelerating regime (*α* = 1.05, *σ* = 0.34) that over-predicts imbalance ([0.063, 0.120] vs. observed 0.032). Pairing relative Bayes factors with posterior predictive checks therefore catches residual misspecification even for a decisively favored model. Comparing ClaDS directly against strictly likelihood-free ADS confirms the empirical imbalance signal reported by Hagen et al. [22], as clock-free ADS beats homogeneous models across all three clades. Yet clock-free ranked shapes favor ClaDS over ADS on every clade (+3.2 to +142.6 nats), as do unlabeled timetrees on cetaceans and conifers (per-clade values in Supplementary Section S3). On eucalypts, however, 105/673 waiting times are clamped at 10^−9^ from resolved simultaneous-split polytomies, allowing timed ADS to exploit the Weibull singularity 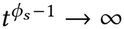 as *t* → 0^+^ (*ϕ*_*s*_ = 0.26) and jump +940.7 nats above ClaDS. This jump reinforces why checking the clock-free shape marginal guards against zero-branch-length artifacts.

Across 42 empirical Jetz bird clades (*n* ∈ [54, 316] ), exact multi-clade log-likelihood pooling resolves the same comparison at scale: although age-dependent ADS improves strongly over CRBD (+138.0 nats timed), heritable rate variation (ClaDS) decisively beats every competing model by at least +232.5 nats timed and +239.7 nats from clock-free shapes alone, winning 33/42 clades individually from clock-free shape alone versus 1/42 for ADS (and 16/42 timed versus 2/42 for ADS; Figure 4b; full breakdown in Supplementary Section S3). The pooled timed ClaDS posterior mean (*σ* = 0.68, *α* = 0.58, turnover near 0) indicates higher rate dispersion and a stronger rate slowdown than the median per-clade MCMC MAP (*σ* = 0.53, *α* = 0.67; credible intervals and shape-only pooled estimates in Supplementary Section S3). At the per-clade level, `TimetreeLM` posterior means closely reproduce published ClaDS2 MCMC maximum a posteriori (MAP) estimates for both *σ* (*r* = 0.828) and *α* (*r* = 0.899) without retraining; an initial single-stage pass finishes in 16.2 s for ClaDS (42.9 s across all five models, already reaching *r* = 0.821 and 0.894) on one GPU versus months for numerical-ODE MCMC [53, 54] or hours per tree for data-augmentation MCMC [54], followed by three-stage float32 refinement (Figure 4c,d; Supplementary Section S3). Slight tail shrinkage reflects bounded-uniform posterior means versus unbounded MCMC MAPs, with MAP-to-MAP slopes on the 40 interior clades reaching 0.95 for *σ* and 0.91 for *α* (Supplementary Section S3).

### Bayesian power and neural Fisher identifiability analyses across intractable simulators

Before applying complex diversification or epidemic models to empirical data, researchers need to know how many tips are required to reliably detect rate heterogeneity or separate competing mechanisms. Classical MCMC power sweeps across hundreds of simulated trees are prohibitive for ODE-likelihood models and impossible for strictly likelihood-free simulators, whereas a trained `TimetreeLM` scores hundreds of trees in seconds without retraining (Figure 5a; Supplementary Section S2). Across the plotted regimes in Figure 5a, timed Bayes factors reach 74–100% power or accuracy by *n* = 200 tips and 86–100% at *n* = 500 tips (92–100% on viral regimes at *n* = 350), both for detecting lineage heterogeneity at a 5% false-positive rate (ClaDS or ADS vs. CRBD; BDEI or BDSS vs. BD) and for 2-way ClaDS-versus-ADS discrimination. Clock-free ranked tree shape alone retains most of this power when heterogeneity is strong. Under misspecification, when ClaDS trees (*n* = 200) are scored solely under homogeneous models, DD rarely beats CRBD falsely (3.3% at BF *>* 10) while a homogeneous Colless posterior predictive check flags 96.7% of trees.

**Figure 5.**
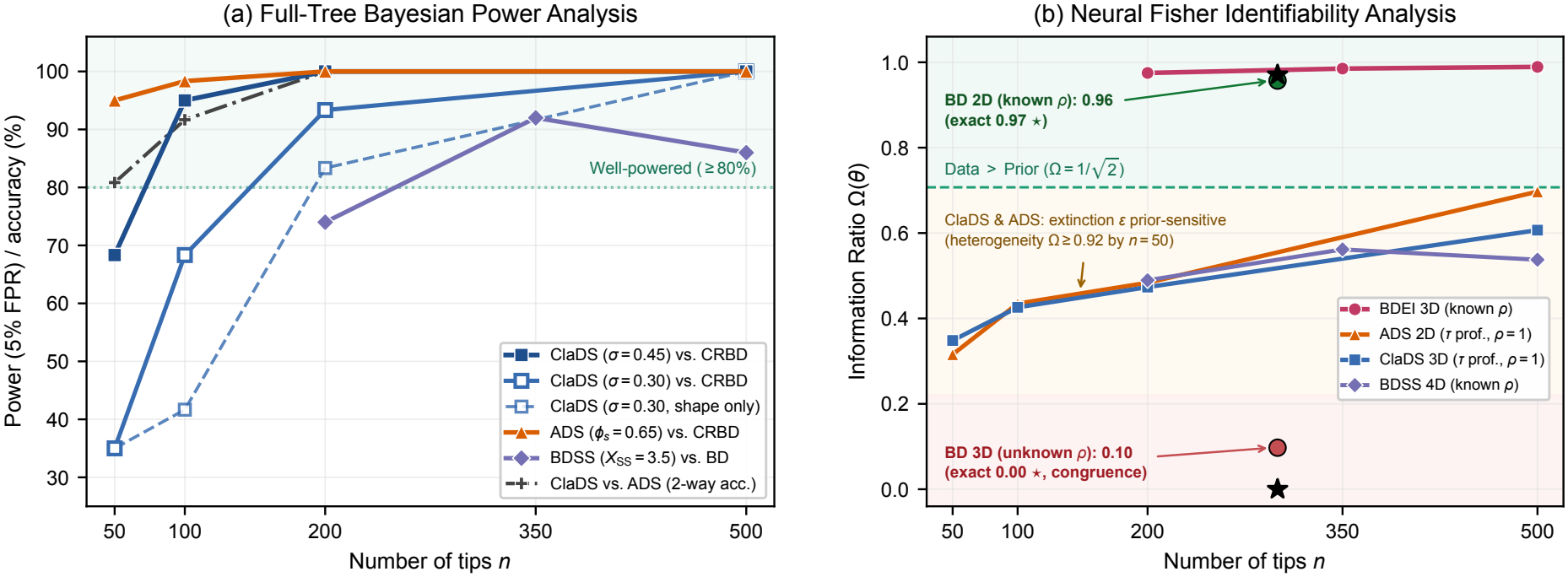
Full-tree Bayesian power and neural Fisher identifiability analyses across ODE-likelihood and strictly likelihood-free simulators. (a) Full-tree Bayesian power analysis across ODE-likelihood (ClaDS, BDSS) and strictly likelihood-free (ADS) simulators, reporting Bayes-factor power calibrated to a 5% false-positive rate and 2-way accuracy for timed (solid) and clock-free shape (dashed) Bayes factors (shared model colors and markers with panel b). (b) Neural Fisher identifiability analysis via Parag et al.’s Information 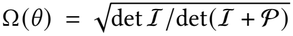 [58]: automatic differentiation reproduces exact analytical values on viral BD (stars) and extends Fisher diagnostics to ODE-likelihood (BDEI, BDSS, ClaDS) and strictly likelihood-free (ADS) simulators (profiling out unknown root timescale *τ* under *ρ* = 1 for macroevolution).

In parallel, because `TimetreeLM` turns any forward simulator into a differentiable tree-space likelihood, automatic differentiation extends Fisher-information identifiability analysis directly to ODE-likelihood and strictly likelihood-free branching processes (Figure 5b). Previously, this analysis was restricted in practice to tractable likelihoods with computable Hessians [58] and was unavailable to discriminative SBI networks.

We evaluated Parag et al.’s Information Ratio 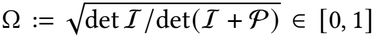 [58], where ℐ is the neural Fisher information matrix at a representative parameter point and *P* is the prior precision matrix. For viral models, all inferred coordinates of *θ* = (*η, τ*) (including infectious period *τ* = 1/*γ*) carry independent Uniform (*a*_*k*_, *b*_*k*_) priors, so we evaluate Ω(*θ*) from the full Fisher matrix ℐ (*θ*) . For macroevolutionary models, *τ* = 1/*λ*_0_ carries a Jeffreys prior and is profiled out, so we evaluate Ω (*η*) from the profile Fisher matrix over the uniformly bounded dimensionless parameters *η*. Because the log-prior Hessian of a uniform prior vanishes inside (*a*_*k*_, *b*_*k*_) (whereas Parag et al. [58] use −*∇*^2^ log *π* for smooth priors), we set *P* = diag (12/(*b*_*k*_−*a*_*k*_) ^2^ ), the inverse covariance of the uniform prior. Under this definition, Ω measures the share of joint posterior precision supplied by the tree rather than the prior (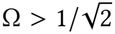 marks data-dominated precision; values depend on prior box width and dimension). On viral BD, neural automatic differentiation closely reproduces exact analytical Fisher values (Ω = 0.96 vs. exact 0.97 when sampling probability *ρ* is known; 0.10 vs. exact 0 when *ρ* is unknown and non-identifiable). Applied to intractable simulators without bespoke derivations, this neural Fisher analysis distinguishes strongly data-dominated BDEI (Ω ≥0.97) from the *X*_SS_–*f*_SS_ trade-off in BDSS (Ω ≈0.49–0.56). For macroevolutionary ClaDS and ADS, profiling out the unknown root timescale τ = 1/λ_0_ (assuming complete sampling ρ = 1) automatically recovers a classic macroevolutionary dichotomy. Diversification-heterogeneity parameters are already data-dominated at *n* = 50 tips (Ω ≥0.92 for σ, α, and ϕ_*s*_), whereas joint precision stays below 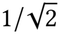 through *n* = 500 (Ω = 0.61 for ClaDS, 0.70 for ADS). Extinction turnover ε alone drives this shortfall, remaining prior-sensitive in extant-only trees (Ω_ε_ ≤0.50 at *n* = 50, rising to 0.71–0.77 at *n* = 500; full per-parameter values in Supplementary Section S2).

### Depth-resolved pointer fingerprints localize where competing fitted models diverge on the same trees

To localize where competing branching processes still diverge even after fitting both to the same data, we generated two benchmark datasets of 100 simulated 200-tip trees each, one under viral BDSS and one under macroevolutionary ClaDS. For each benchmark, we fit both the true process and a misspecified competing model (BDEI on BDSS; ADS on ClaDS) by maximum likelihood on the first 40 trees using our trained ranked-shape `TimetreeLM` ensembles, then evaluate both fitted models across all 100 trees (parameter settings and MLEs in Materials and Methods).

To visualize how two models differ across the tree, we construct a two-dimensional heatmap whose (*i*/*m*, *j*/*m*) bins record the mean parent-attachment log-ratio log [*q*_1_ (*a*_*i*_ = *j* |s_*<i*_)/*q*_2_ (*a*_*i*_ = *j* |s_*<i*_ )] averaged over active parent–event pairs (*D*_*i* −1,*j*_ ≥1; Figure 6). Comparing each fitted model against exact neutrality (*q*_2_ = *q*^neut^, left and middle columns) maps how that model explains departure from lineage exchangeability (whereas constant-rate BD evaluates to flat white, max |log (*q*_BD_ /*q*^neut^) | = 0.015, verifying Theorem 1). Because both fitted models are evaluated on the identical trees, taking their difference yields the exact model-contrast residual log 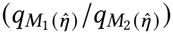 (right column), pinpointing where the misspecified MLE still fails to reproduce the true branching structure.

**Figure 6.**
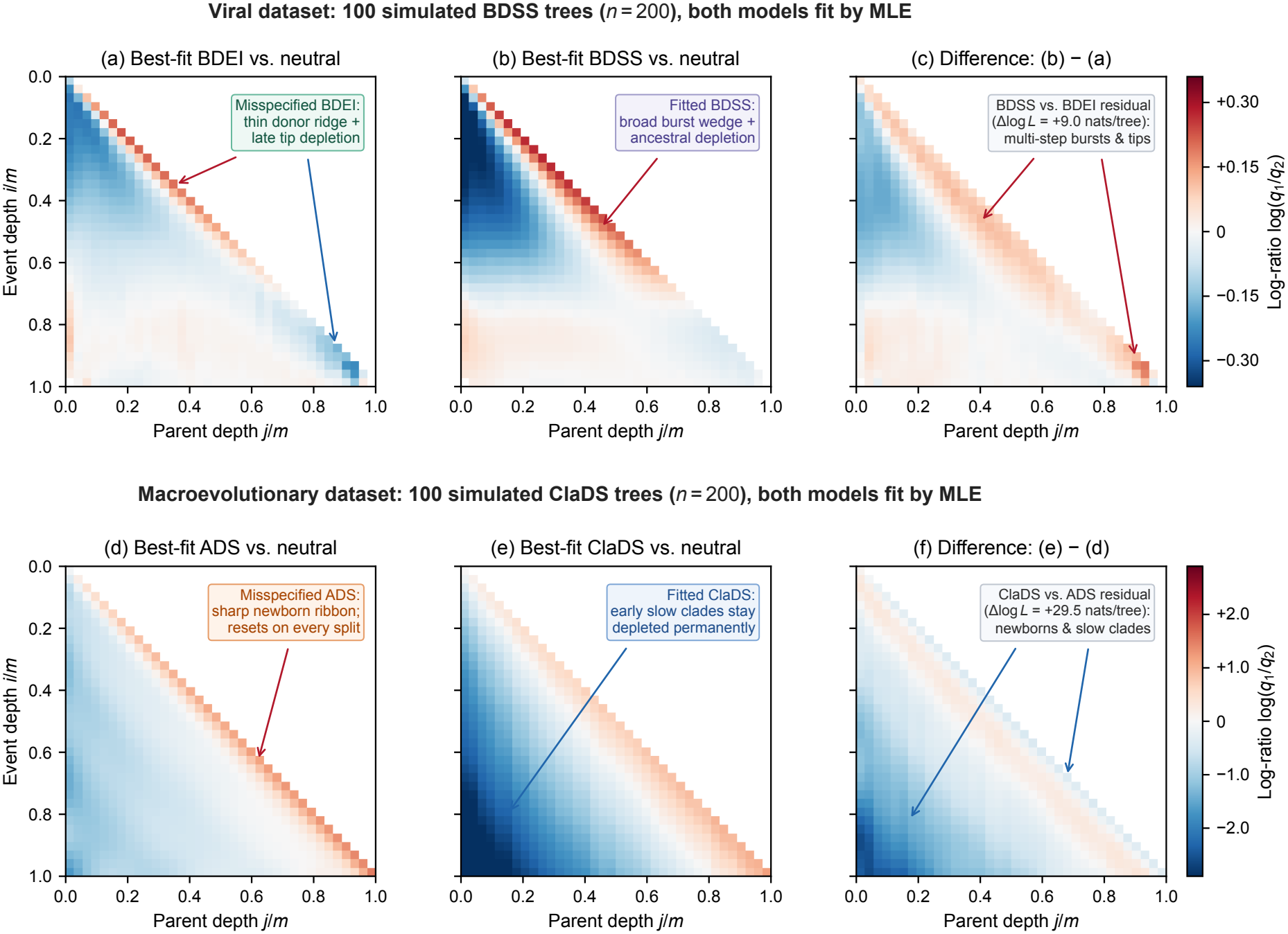
Depth-resolved pointer log-ratio maps localize where competing models diverge when fit by maximum likelihood to the same trees. Each row evaluates two competing models fit by maximum likelihood (on the first 40 trees) across one shared collection of 100 simulated 200-tip trees, averaging the parent-attachment log-ratio log(*q*_1_/*q*_2_) over active parents in normalized (*i/m, j/m*) bins (red: *q*_1_ > *q*_2_; blue: *q*_1_ < *q*_2_; white: *q*_1_ = *q*_2_; parameters in Materials and Methods). Left and middle panels compare each fitted model against exact neutrality (*q*_2_ = *q*^neut^, under which constant-rate BD is flat white); the right panel equals the middle panel minus the left panel, isolating where the misspecified fit fails. (a-c) Viral BDSS dataset fit with BDEI (a) and BDSS (b): misspecified BDEI forces a narrow early donor ridge and late-tip depletion where sampling avoids newly exposed lineages, leaving localized residuals in (c) for multi-step superspreader bursts (red band behind the diagonal) and unsuppressed late tips (bottom-right corner). (d-f) Macroevolutionary ClaDS dataset fit with ADS (d) and ClaDS (e): misspecified ADS concentrates enrichment along a sharp newborn-speciation ribbon because every split resets lineage age, leaving strong negative residuals in (f) along the diagonal (over-predicted newborn splitting) and in the bottom-left corner (persistently slow heritable clades that ADS cannot suppress).

On the viral BDSS dataset, fitting both BDEI and BDSS by maximum likelihood exposes three sharp structural discrepancies despite BDEI adjusting its parameters to match the trees as closely as possible (mean Δ log *L* = +9.01 nats/tree favoring BDSS; Figure 6a–c). Even on BDSS trees, best-fit BDEI predicts a narrow early red subdiagonal ridge (*i* /*m <* 0.6, where an already-infectious donor branches again while its newly exposed daughter stays silent) followed by dark-blue depletion at the bottom-right corner (*i* /*m >* 0.7, where late sampling avoids newly exposed lineages; Figure 6a). By contrast, fitted BDSS distributes enrichment across a broader superspreader burst wedge extending to *i* /*m*≈ 0.75 paired with deep ancestral depletion of normal-spreader lineages (*j* /*m <* 0.25) and no late-tip suppression (Figure 6b). Subtracting (a) from (b) isolates the exact model residual: a red band slightly behind the diagonal (multi-step superspreading bursts BDEI cannot sustain), a blue ancestral wedge (stronger suppression of normal spreaders), and a red bottom-right tip corner (absence of BDEI’s late refractory suppression; Figure 6c). On the macroevolutionary ClaDS dataset, fitting both ADS and ClaDS by maximum likelihood (mean Δ log *L* = +29.53 nats/tree favoring ClaDS) reveals why species-age dependence cannot mimic heritable rate heterogeneity (Figure 6d–f). Because ADS resets the speciation clock on every new daughter rather than passing rates down clades, best-fit ADS concentrates enrichment tightly along a narrow newborn-speciation ribbon while leaving early ancestral ranks only moderately depleted (Figure 6d). Fitted ClaDS instead depletes early slow-rate lineages permanently in the bottom-left corner (down to −4.1 nats, a *>* 50× drop below neutrality) while spreading moderate enrichment behind the diagonal across active fast clades (Figure 6e). Subtracting (d) from (e) pinpoints both discrepancies at once: blue along the narrow diagonal where best-fit ADS over-predicts instantaneous newborn splitting, and deep blue in the bottom-left corner where ADS fails to suppress persistently slow ancestral clades (Figure 6f).

Applied without any parametric simulator to empirical human BCR trees, the same neutral-deviation diagnostic also localizes sequencing-error polytomies (Supplementary Section S6 and Supplementary Figure S5).

## Discussion

We have developed `TimetreeLM`, a probabilistic language model over unlabeled phylogenies that unifies unconditional tree-shape density estimation with simulation-based neural likelihood inference on unlabeled timetrees. Encoding an *n*-leaf tree as a forward-in-time sequence of *O* (*n*) parent-pointer, event-type, and waiting-time tokens yields subquadratic empirical scaling through 2,000 leaves on an 8 GB GPU while preserving exact equivalence to cell-level F-matrix models. Modeling lineage attachment as a residual from the universal neutral law places every model at exact neutrality before training and matches exact analytical birth–death densities to 0.0006 nats per event.

These results close a long-standing gap between bespoke phylogenetic MCMC and discriminative deep learning. Classical Bayesian samplers demand a separate analytical, numerical-ODE, or data-augmentation likelihood evaluator for each evolutionary process, whereas discriminative CNNs, graph networks, and neural posterior estimators drop an explicit density over tree space [26–33]. Notably, Pinotti et al. [31] noted that standard neural likelihood estimation cannot use a learned feature extractor to scale to large data and documented out-of-distribution extrapolation failure under NPE on an empirical tree. By factoring the tree density autoregressively over *O* (*n*) local events and learning a residual from the neutral log *D*_*i*−1,*j*_ logits, `TimetreeLM` turns any forward simulator into a single generic neural likelihood without hand-crafted summary statistics. Because every training tree provides *O* (*n*) per-event training targets rather than one global regression label, `TimetreeLM` trains on 30,000 simulations per model, one to two orders of magnitude fewer than single-tree discriminative pipelines (1–4 ×10^6^ training trees) [26, 27]. Unlike fixed-size encoders, it also scores and generates variable-sized trees directly across an order of magnitude in tip count. Our forward-in-time neural density also complements exact backward-in-time F-matrix Markov embeddings [59] (exact moments up to *n* ≈25 isochronous leaves) by scaling to hundreds or thousands of isochronous or fully heterochronous leaves.

`TimetreeLM` also complements probabilistic and combinatorial frameworks over *tip-labeled* phylogenies, including subsplit Bayesian networks [60, 61], autoregressive leaf-attachment models such as ARTree and ARTreeFormer [62, 63], tree variational autoencoders [64], ordered leaf-attachment encodings [65], and continuous taxon-embedding approximations such as VINE [66]. Whereas those frameworks encode tip-labeled topologies or construct variational posteriors over tip-labeled trees from tree collections or molecular alignments, `TimetreeLM` targets parameter-conditioned likelihoods directly over *unlabeled* ranked timetrees, the natural state space of phylodynamic and macroevolutionary processes invariant to tip relabeling.

Shape-time factorization and explicit tree-space likelihoods supply statistical diagnostics that single-pass discriminators cannot provide. Lineage-homogeneous diversification models cannot depart from Yule exchangeability [3,19,20], whereas lineage-heterogeneous processes imprint informative topological signatures [53, 67] and joint topological–metric structure [68]. Evaluating *p*_ϕ_ (s| η) alongside *p*_ϕ,ψ_ (s, Δt|η, τ) therefore tests whether an empirical claim survives monotone clock distortion, guards against zero-length polytomy or sampling-date rounding artifacts, and partitions Fisher information between topology and timing. Our universal approximation results (Supplementary Propositions S1 and S3) show that `TimetreeLM` can represent any continuous, scale-equivariant conditional distribution over unlabeled timetrees, whether Markovian or non-Markovian. Distributional universality, however, cannot overcome fundamental birth–death non-identifiability [40–42, 44, 45] or finite-tree sample-size and hypothesis-testing limits [69, 70]. Instead, unlike point regressors that collapse silently across unidentifiable ridges, a differentiable neural likelihood exposes congruence submanifolds directly through flat profile surfaces, singular Fisher eigenvectors, and a vanishing Information Ratio Ω (*θ*) (Figures 2b and 5b; Supplementary Propositions S4 and S5) [58]. At the same time, matching exact Neyman–Pearson test AUC within 0.007 and reproducing exact analytical densities to 0.0006 nats/event shows that this architecture approaches the exact likelihood-ratio limit on analytically tractable timetrees. `TimetreeLM` therefore enables full-tree Bayesian comparison even for strictly likelihood-free non-Markovian models such as age-dependent speciation [22].

Our numerical diagnostics also show that scientific probabilistic language models require far tighter numerical precision than general-purpose language models. Text generation tolerates small per-token log-probability perturbations, whereas a scientific neural likelihood has an exact calibration target: Bayes factors, credible intervals, and multi-tree sums accumulate log-likelihoods across *O* (*n*) events and *K* trees. Low-precision evaluation and coarse static quadrature grids therefore introduce systematic errors in marginal log-evidences and credible intervals, making single-precision (`float32`) evaluation and adaptive posterior-focused integration essential for Bayesian inference (Supplementary Section S3).

Three practical limitations remain. First, although our 90% credible intervals remain well calibrated through *K* = 20 pooled outbreaks, small shared surrogate biases will grow linearly across far larger collections (*K* ≫20), motivating post-hoc tempering or misspecification-robust neural likelihood formulations (cf. [71]). Second, zero-length branches (soft polytomies in binary trees) and simultaneous sampling times (partially heterochronous trees) are currently resolved by ancestry-respecting random tie-breaking, whereas hard multifurcations must first be resolved into binary topologies. Extending parent-label string bijections for isochronous multifurcating ranked trees [72] to fully heterochronous trees would allow `TimetreeLM` to model polytomies directly, especially in poorly resolved viral phylogenies [30]. Adding simultaneous-sampling events to the alphabet would likewise accommodate partially heterochronous trees without tie-breaking. Third, *O* (*n*^2^) attention comfortably handles *n*≈ 700–2,000 leaves on workstation GPUs, whereas pandemic-scale trees (*n >* 5,000) will require sparse or linear-attention transformers.

Beyond these limits, turning arbitrary forward phylogenetic simulators into normalized, differentiable densities opens two broad directions for next-generation phylogenetic inference. First, because `TimetreeLM` evaluates log *p*_ϕ,ψ_ (*T*|*θ*) and its gradients directly, it can serve as a plug-in neural tree prior alongside molecular sequence likelihoods inside Bayesian MCMC or variational phylogenetic inference. This coupling propagates topological and dating uncertainty jointly under complex simulators without new analytical derivations. Second, the *O* (*n*) forward-in-time event alphabet extends naturally beyond fixed-size binary unlabeled trees. Adding a learned end-of-sequence stopping probability yields variable-size generative models under fixed observation windows, while a degree-2 sampled-ancestor token (*e*_*i*_ = 0) enters the fossilized birth–death regime where time-varying rates become identifiable under known removal probability *<* 1 [73]. Likewise, tip-trait tokens could bring trait-dependent diversification and phylogeography [27, 29] into the same likelihood framework, and two-parent reticulation tokens could extend autoregressive neural likelihoods to phylogenetic networks.

## Materials and methods

### Event-level parent-pointer space S_*n*_

We model unlabeled rooted binary ranked tree shapes with *n*≥2 leaves, either isochronous (internal nodes ranked 0, …, *n*− 2 and all leaves at rank *n*− 1) or fully heterochronous (all 2*n* −1 nodes carrying distinct ranks 0, …, 2*n* −2 increasing from root to leaves); a full summary of mathematical notation appears in Supplementary Table S1. Set *m* := *n* −1 in the isochronous case and *m* := 2*n*− 2 in the fully heterochronous case. Prior work placed both classes in bijection with lower-triangular integer matrices (F, D, E) to define distance metrics and tree distributions [35–37]. In particular, entry *D*_*i,j*_ ∈ {0, 1, 2} of the lower-triangular D-matrix counts the open descendant edges leaving the rank-*j* node after step *i*, so 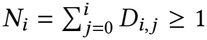 is the total number of extant lineages after step *i* (Figure 1a).

Here we use a compact *O* (*n*) forward-in-time event-sequence s = ((*a*_1_, *e*_1_), …, (*a*_*m* −1_, *e*_*m* −1_)) ∈ *S*_*n*_, closely related to the *t*-string and heterochronous (*t, σ*) string representations of [36, 38] (re-indexed by global event rank 0, …, *m* − 1 rather than internal-node rank) and directly readable from D. Specifically, diagonal entry *D*_*i,i*_ = 0 indicates leaf sampling (*e*_*i*_ = − 1) and *D*_*i,i*_ = 2 indicates bifurcation (*e*_*i*_ = +1). After a bifurcation at rank *j* (*D*_*j,j*_ = 2), column *j* of D stays at 2 until one of its two open lineages acts at a later step 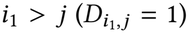, giving 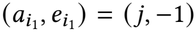 if 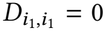 or (*j*, +1) if 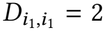(and in an isochronous tree, any cherry remains at 2 until all leaves close at rank *m*). Column *j* then stays at 1 until its second open lineage acts at step *i*_2_ *> i*_1_ (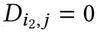, giving 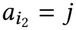 and 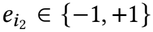 according to 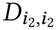)or terminates at the final rank *m*. The following constructive definition specifies the step-by-step causal constraints of *S*_*n*_ used by our autoregressive model.

#### Definition 1

(Valid event-sequences *S*_*n*_). *An event-sequence* s = ((*a*_1_, *e*_1_), …, (*a*_*m*−1_, *e*_*m*−1_)) *belongs to*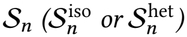 *if, initializing D*_0,0_ := 2 *and N*_0_ := 2, *the following hold for every i* = 1, …, *m* − 1:

1. *a*_*i*_ ∈ *A*_*i*_ := { *j* ∈ {0, …, *i* − 1} : *D*_*i*−1,*j*_ ≥ 1};
2. 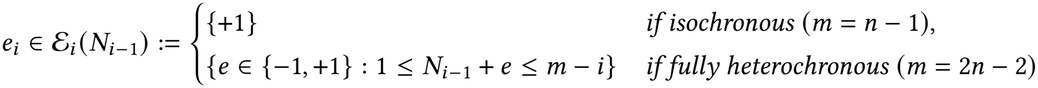
3. *D*_*i,j*_ := *D*_*i*−1,*j*_ − I( *j* = *a*_*i*_) *for* 0 ≤ *j* ≤ *i* − 1 *(where* I(·) *is the indicator function), D*_*i,i*_ := 1 + *e*_*i*_, *and N*_*i*_ := *N*_*i*−1_ + *e*_*i*_ .

In the fully heterochronous case, *N*_*i*_ ≡ *i* (mod 2) and 1 ≤ *N*_*i*_ ≤ *m* −*i* force *N*_*m*−2_ = 2 and *e*_*m*−1_ = −1, leaving *N*_*m*−1_ = 1 open lineage to receive the final leaf *m*. Direct conversion between a ranked binary tree and s ∈ *S*_*n*_ takes *O*(*n*) time (tree construction) and *O* (*n* log *n*) time (rank sorting) without constructing any matrix. When an empirical binary tree contains zero-length branches (soft polytomies) or tied event times, we resolve them into a ranked event-sequence by ancestry-respecting random tie-breaking (hard multifurcations must first be resolved into binary trees).

### Universal neutral attachment law and ballot event-type baseline

Jennings-Shaffer et al. [37, §5.2, Eq. (6)] derived the proportional-to-*D*_*i*−1,*j*_ attachment probability for their diagonal top-down model. The following theorem shows that this same step-by-step conditional law holds universally across lineage-exchangeable forward birth–death–sampling and coalescent processes.

#### Theorem 1

(Exchangeable lineage-attachment law). *Fix n* ≥ 2, *and let P be the distribution on S*_*n*_ *induced by any of the following processes:*

a. *a forward-in-time homogeneous birth–death–sampling process with removal upon sampling, continuous time-dependent rates shared identically across all extant lineages at every time t (including Yule [13] and time-varying isochronous or fully heterochronous birth–death processes), and a stopping rule independent of lineage identities, conditioned on the positive-probability event of n sampled leaves;*
b. *Kingman’s [14] or Tajima’s [15] isochronous coalescent with deterministic effective population size N*_*e*_ (*t*) *>* 0 *satisfying local integrability of* 1/*N*_*e*_ (*t*) *and*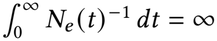
c. *the serially sampled heterochronous Kingman coalescent from a single (one-type) population with varying sampling times (not necessarily all distinct, with any simultaneous sampling times resolved by uniform random tie-breaking) and deterministic N*_*e*_ (*t*) *>* 0 *as in (b), either conditioned on a positive-probability event-type sequence* e = (*e*_1_, …, *e*_*m*−1_) *or unconditionally;*
d. *the fully heterochronous full-cherry coalescent or diagonal top-down model of [37, §5*.*1–5*.*2], either conditioned on* e *or unconditionally*.

*Then for every* 1 ≤ *i* ≤ *m* − 1 *and j* ∈ *A*_*i*_,

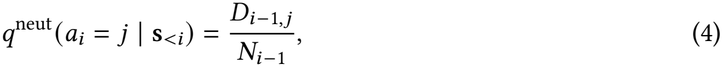

*and in every heterochronous case (a), (c), and (d), r* (*e*_*i*_ | s_*<i*_, *a*_*i*_) = *P* (*e*_*i*_ | e_*<i*_) *is independent of* a_≤*i*_ .

#### Corollary 1

(Exact neutral zero-initialization). *Setting* Δℓ_*ϕ,i,j*_ ≡ 0 *in* (2) *at initialization ensures that the transformer induces the exact neutral distribution q*_*ϕ*_ (*a*_*i*_ = *j* | s_*<i*_) = *q*^neut^(*a*_*i*_ = *j* | s_*<i*_) *for every n* ≥ 2 *(yielding the exact Yule, Kingman, Tajima, and homogeneous birth–death law on*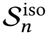*). If in addition, for fully heterochronous trees, r*_*ϕ*_ (*e*_*i*_ | s_*<i*_, *a*_*i*_) *depends on* (s_*<i*_, *a*_*i*_) *only through* e_*<i*_ *(as for the zero-initialized event-type head of* (5)*), then the network recovers the fixed-diagonal uniform distribution of [37, §5*.*2, Prop. 4]:*

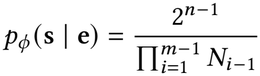

*for every* e *with p*_*ϕ*_ (e) *>* 0.

Proofs of Theorem 1 and Corollary 1 appear in Supplementary Section S1.

For fully heterochronous trees, valid event-type sequences e correspond bijectively to Dyck paths from (1, 0) to (*n* −1, *n* −1) (taking +1 branching as a rightward step and −1 sampling as an upward step) and are counted by the Catalan number 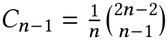 [37, §5.2]. Writing *x* := (*i* + *N*_*i*−1_ − 1)/2 and *y* := (*i* − *N*_*i*−1_ + 1)/2 for the counts of branching (+1) and sampling (−1) events in {0, …, *i* − 1}, let Bal(*x, y*) denote the ballot number counting valid Dyck-path completions from (*x, y*) to (*n* − 1, *n* − 1). Under the uniform distribution *p*_ballot_(e) = 1/*C*_*n*−1_, the sampling transition probability from [37, §5.2] simplifies to 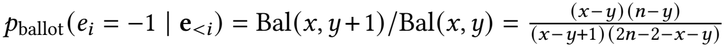, whose log-odds simplify without factorials (Supplementary Lemma S1) to

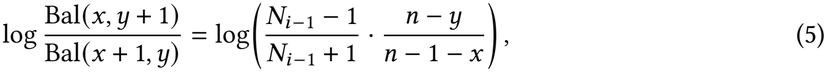

whose argument stays strictly positive and overflow-free for any *n* whenever |*ℰ*_*i*_(*N*_*i*−1_)| = 2. Adding (5) to a zero-initialized event-type residual head therefore initializes *p*_*ϕ*_(e) = 1 / *C*_*n*− 1_ exactly (while zero-initializing Δℓ_*ϕ,i,j*_ in (2) initializes *q*_*ϕ*_ = *q*^neut^).

### The TimetreeLM architecture

#### Event tokens and causal transformer backbone

To predict events *i* = 1, …, *m* − 1 from their preceding histories, both ranked-shape heads read hidden states h_*i*−1_ (Supplementary Figure S1a). The backbone therefore requires only the *m* − 1 prefix tokens (u_0_, …, u_*m*−2_). Each token carries 7 deterministic scale-normalized features computed from s_≤*i*_:

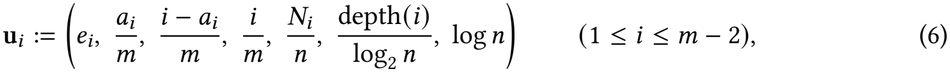

with root-to-node graph depth depth (0) := 0, depth (*i*) := depth (*a*_*i*_ ) +1, and root token u_0_ := (+ 1, 0, 0, 0, 2 /*n*, 0, log *n*) . Here (*e*_*i*_, *a*_*i*_ /*m*) encodes the event observation, *i* /*m* serves as the backbone’s sole positional encoding (no separate sinusoidal or rotary embeddings are used), and log *n* conditions on variable tree size. The remaining three features, (*i* − *a*_*i*_ )/*m, N*_*i*_ /*n*, and depth (*i* )/log_2_ *n*, provide *O* (1) -updated structural shortcuts for rank lag, open-lineage count, and node depth (an ablation study of their importance appears in Supplementary Table S2). A linear input projection maps u_*i*_ ∈ R^7^ to 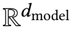, followed by *L*_blk_ pre-LayerNorm causal transformer blocks with Gaussian error linear unit (GELU) feed-forward networks and a final LayerNorm producing (h_0_, …, h_*m* − 2_) (Supplementary Figure S1a). Batches of size *B* with mixed leaf counts are padded with step masks (and length-bucketed during conditioned SBI and timing training), treating isochronous and heterochronous trees identically without fixed-size matrix buffers.

#### Pointer and event-type heads

The pointer head and, in the fully heterochronous regime, the event-type head map the transformer hidden states to parent-attachment and event-type probabilities, respectively. For each step *i* = 1, …, *m* − 1, the pointer head uses a linear query projection *W*_*Q*_ to map 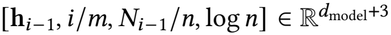 to 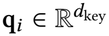 and a key projection *W*_*K*_ to map h_*j*_ to 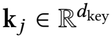 .A two-layer GELU multilayer perceptron (MLP) *b*_rel_ : R^2^ → R (hidden width *d*_rel_ = 32) scores (*δ* /*m, D*_*i* −1,*j*_ )for rank lag *δ* = *i* −*j* over the *O* (*B* · *m* )table of distinct (*δ* /*m, d*) pairs (*d* ∈{1, 2} ). Indexing these scored values into the lower triangle reduces MLP evaluations and hidden activations by a factor of *m*. Unnormalized logits follow (2) on *A*_*i*_ and −∞ outside *A*_*i*_, with *W*_*Q*_ = 0 and zero-initialized final layer in *b*_rel_ satisfying Corollary 1. In the fully heterochronous regime, whenever 1 ≤ *i* ≤ *m* − 3 and 2 ≤ *N*_*i*−1_ ≤ *m* − *i* − 1, a two-layer GELU MLP with a zero-initialized final layer maps 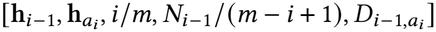 to a scalar residual logit added to the ballot-number baseline (5). Applying a sigmoid to this sum yields *r*_*ϕ*_ (*e*_*i*_ = −1 | s_*<i*_, *a*_*i*_). Cached autoregressive sampling (key–value, or KV, caching) pre-allocates per-layer key and value buffers of shape (*B, H, m*−1, *d*_head_) across *H* attention heads of dimension *d*_head_ = *d*_model_/*H* and updates (*D*_*i*,·_, *N*_*i*_, depth(*i*)) in *O* (1) per step, giving total sampling cost *O* (*m*^2^) = *O* (*n*^2^).

### Conditioned neural likelihood and waiting-time decoder

#### Parameter conditioning via AdaLN

For simulation-based inference under a parametric evolutionary model *M* with parameters *θ* = (*η, τ*), an MLP maps the dimensionless parameter vector 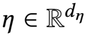 and log *n* to a conditioning embedding 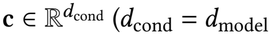 in all experiments). Each causal transformer block injects c via adaptive layer normalization (AdaLN), modulating layer activations with `SiLU`-activated scale, shift, and identity-centered residual gate vectors (1 +*g*) (bidirectional timing-encoder blocks map c linearly without `SiLU` to zero-gated AdaLN-Zero residual gates *g*). The conditioning embedding c is also concatenated to the input features of the pointer query projection *W*_*Q*_, the relative-position bias *b*_rel_, and the event-type head. All softmax and softplus reductions run in float32 under mixed-precision bfloat16 (`bf16`) training to preserve numerical stability across long event sequences.

#### Autoregressive waiting-time decoder and dimensional equivariance

An unlabeled timetree *T* = (s, Δt) has *T*_int_ = *m* positive inter-event intervals for crown-rooted macroevolutionary trees (*i* = 1, …, *m*) and *T*_int_ = *m* + 1 for origin-rooted viral trees (prepending the origin-to-MRCA root stem Δ*t*_0_ with *N* _− 1_ = 1, *i* = 0, …, *m*). Given a characteristic model timescale *τ >* 0 (*τ* = 1 /*γ* in viral models; *τ* = 1 /*λ*_0_ in macroevolution), we transform each waiting time into the dimensionless log-coalescent scale

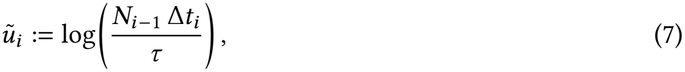

which follows an exact standard minimum-Gumbel (negated Gumbel) distribution (log Exp(1)) under a constant-rate Yule process stopped immediately before the *n*-th speciation event (i.e., before the (*n*+1)-th lineage arises) for every *n* and *λ*_0_. A separate transformer encoder–decoder models all *T*_int_ waiting times (Supplementary Figure S1b). Its 3-block bidirectional AdaLN-Zero encoder first maps 10 timescale-free structural features per interval (root-stem and terminal indicators, event sign *e*_*i*_, *a*_*i*_/*m*, (*i* − *a*_*i*_)/*m, i*/*m, N*_*i*−1_/*n*, log *N*_*i*−1_, normalized depth, and log *n*) into full-shape embeddings 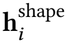conditioned on c = MLP (*η*, log *n*), cached once per (s, *η*) across all *τ* quadrature nodes. Adding a linear projection 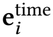 of 1-step-shifted previous-interval features v_*i*_ = [𝕀(first), clamp(*ũ*_*i*−1_, [−20, 20]), log(1 + *t*_*<i*_/*τ*)] (where *t*_*<i*_ is cumulative elapsed time prior to interval *i* and the first interval sees no waiting times) feeds 3 causal AdaLN decoder blocks (using lower-triangular self-attention) producing hidden states g_*i*_. At each interval *i*, a linear *K*_*m*_-component Gaussian mixture head (*K*_*m*_ = 8) maps g_*i*_ to mixture weights, means, and positive scales 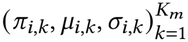, yielding the normalized-scale density 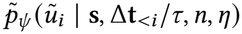 and exact calendar-time log-density via the change-of-variables Jacobian:

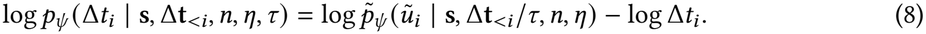

Because the network depends on *τ* solely through Δ*t*_*i*_/*τ*, rescaling all branch lengths and *τ* by any constant *c >* 0 shifts log *p*_*ψ*_ (Δt | s, *n, η, τ*) by −*T*_int_ log*c* identically, preserving the exact dimensional equivariance of continuous-time branching densities. Together with the linear-in-*N*_*i*−1_ rescaling (7), zero-gated shape encoder, and zero-initialized mixture output weights (centers spread across [−2.5, 0.5] ), this builds in a shape-blind, scale-equivariant branching-clock inductive bias before training, complementing the exact neutral baseline on ranked tree shape. Because s and Δt are modeled sequentially in (3), the ranked-shape log-likelihood log *p*_*ϕ*_ (s |*n, η* )and the waiting-time log-likelihood log *p*_*ψ*_ (Δt |s, *n, η, τ*) are trained independently and summed at inference time. Supplementary Section S2 proves conditional universal approximation for both this ranked-shape network (Proposition S1) and this scale-equivariant waiting-time decoder (Proposition S3), alongside the finite-*d*_key_ rank obstruction (Proposition S2).

#### Per-step mixture ensembling

To reduce surrogate variance without breaking exact tree-space normalization, we combine *M*_ens_ = 5 independently seeded checkpoints by averaging their per-step conditional distributions rather than averaging log-likelihoods: at each step *i*, 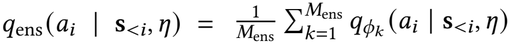 (and analogously for *r*_ens_ and each interval waiting-time density 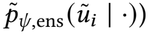. Because every per-step conditional remains a normalized distribution over *A*_*i*_, *ℰ*_*i*_(*N*_*i*−1_), or R_*>*0_ (after the shared change-of-variables Jacobian 1 /Δ*t*_i_ ), the resulting product preserves exact normalization 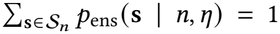 and exact dimensional equivariance under rescaling of time. By Jensen’s inequality, this mixture also lowers expected held-out negative log-likelihood relative to the mean individual ensemble member (strictly whenever member predictions differ).

#### Labeled-versus-unlabeled automorphism offsets

For exact parity against tip-labeled analytical densities [17] under any lineage-exchangeable process, an unlabeled ranked timetree *T* = (s, Δt) maps to tip-labeled ranked timetrees *T*_lab_ with an exact combinatorial multiplicity. This exact multiplicity enables direct likelihood comparison between `TimetreeLM` and existing models defined on tip-labeled trees. In the fully heterochronous regime, all leaves have distinct ranks, so no internal swap fixes the ranked tree and there are *n*! distinct labelings. In the isochronous regime, distinct internal ranks fix every internal node so only the two leaves of each cherry (an internal node whose two children are both leaves) can be swapped, giving *n*! /2^*c* (s)^ distinct labelings for a tree with *c* (s )cherries. Accordingly, log *p*_unlabeled_ (s, Δt )= log *p*_labeled_ (*T*_lab_ )+log (*n*!) in the heterochronous case and log *p*_labeled_ (*T*_lab_ )+log (*n*!) −*c* (s) log 2 in the isochronous case.

#### Posterior inference, Bayes factors, and scale-free timescale marginalization

Rather than running MCMC, we compute Bayesian posteriors and marginal evidences directly by quasi-Monte Carlo (QMC) integration [74], which evaluates the trained likelihood at evenly spaced, low-discrepancy parameter points instead of random Monte Carlo draws. Specifically, we sample the dimensionless parameter space *η* with a scrambled Sobol sequence and, at each point, apply Gauss–Legendre quadrature over an adaptive interval in log*τ*. The scrambled Sobol sequence [75, 76] places *N*_QMC_ points across the prior box (or an importance proposal *q*(*η*)), cutting integration error below random sampling while remaining unbiased and evaluating all points in parallel on a GPU. At each point *η*_*r*_, Gauss–Legendre quadrature integrates out log*τ* to give 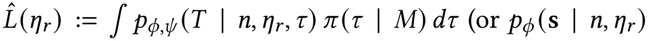 for clock-free shapes, summing 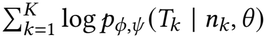 at identical *θ* when pooling *K* trees). Averaging the importance-weighted values 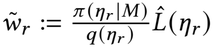 yields the marginal evidence 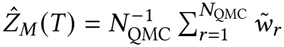 (reducing to a plain average when *q* = *π*, or scaled by the sub-box volume fraction on refined boxes). Normalizing 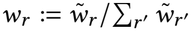 then gives posterior means *Σ*_*r*_ *w*_*r*_ *η*_*r*_ and equal-tailed 90% credible intervals from the weighted empirical distribution, with Gauss–Legendre weights providing the *τ* marginal. Because the likelihood peak in log*τ* narrows as *O* ((*Kn*) ^−1/2^ ), we evaluate all viral timetree benchmarks (single trees, *K* ∈{1, 5, 20} pooling, and Zurich HIV-1) and empirical macroevolutionary clades in `float32` with fixed ensemble weights. Each evaluation uses adaptive log*τ* bracketing (placing Gauss–Legendre nodes across the window within 20 nats of the log*τ* peak) paired with three-stage posterior-focused refinement in *η*. For viral timetrees, the final stage uses a scrambled-Sobol QMC defensive mixture (75% multivariate Student-*t*_5_ plus 25% uniform box; cf. [77]) with cubic-spline upsampling on the canonical Gauss–Legendre grid for continuous *τ* quantiles. For Zurich HIV-1, we average log-evidences and posteriors across five ±0.005 yr uniform tip-date de-rounding replicates at *ρ* = 0.25 over *τ* ∈ [1, 20] yr. For macroevolution, we assign a scale-invariant Jeffreys prior 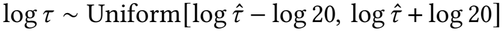 centered on the crown-height Yule estimate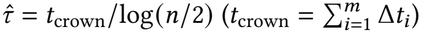, making every Bayes factor invariant to geological time units. Full grid sizes, effective sample size checks, exact Stadler quadrature parity tests, and sensitivity analyses are detailed in Supplementary Section S3.

#### Per-event KL localization and nested Fisher information

Under two conditioned models *M*_1_, *M*_2_ evaluated at parameter vectors *θ*_1_, *θ*_2_, the autoregressive chain rule decomposes the tree-level KL divergence additively over steps *i* = 1, …, *m* − 1:

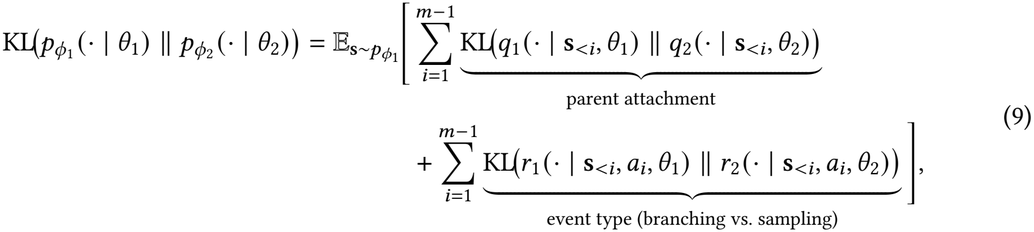

which we aggregate by normalized event depth *i* / *m*. For the viral comparisons, we estimate the outer expectation by averaging over PhyloDeep trees simulated under *M*_1_, each evaluated at its own simulation parameters. Similarly, differentiating (3) with respect to *θ* = (*η, τ*) decomposes the score vector into shape and conditional-timing scores that are orthogonal under the model distribution *p*_*ϕ,ψ*_ (· | *n, θ*) (assuming standard regularity conditions, by iterated expectation because E[∇_*θ*_ log *p*_*ψ*_ (Δt | s, *n, θ*) | s] = 0), so the population Fisher information matrix splits additively as

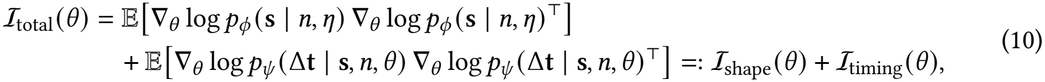

with ∂_*τ*_ log *p*_*ϕ*_ (s | *n, η*) ≡ 0; on finite test samples we compute empirical outer-product estimates 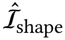 and 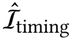 and report each parameter’s shape share as 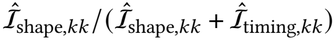.

### Diagnostic heatmaps and model-contrast residuals

Given a trained `TimetreeLM` ranked-shape model (conditioned or unconditional) and a collection of ranked tree shapes, our primary lower-triangular diagnostic computes the mean neutral deviation log (*q*_*ϕ*_ (*a*_*i*_ = *j* |s_*<i*_ )/*q*^neut^ (*a*_*i*_ = *j* |s_*<i*_ )) over all active pairs (*D*_*i*−1,*j*_ ≥1), rendering every neutral law in Theorem 1 identically zero. For comparing two conditioned models *M*_1_, *M*_2_ fit by maximum likelihood to the same tree collection (with shape MLEs 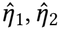,obtained by coordinate-grid refinement on the ranked-shape log-likelihood), subtracting their neutral-deviation maps equals the direct model-contrast residual 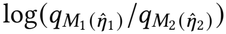 identically. For Figure 6, active pairs are aggregated into 36 × 36 (*i* / *m, j* / *m*) bins over 100 simulated 200-tip trees per dataset, with ranked-shape MLEs fit on the first 40 trees (viral BDSS simulated at *R*_0_ = 2.5, 1/*γ* = 4.0, *X*_SS_ = 7.0, *f*_SS_ = 0.10, *ρ* = 0.25, yielding MLEs 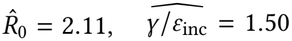 for BDEI and 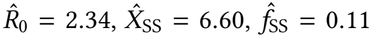 for BDSS, plus a 100-tree BD control at *R*_0_ = 2.5, *ρ* = 0.25; macroevolutionary ClaDS simulated at *λ*_0_ = 1.0, *σ* = 0.45, *α* = 0.85, *ε* = 0.20, yielding MLEs 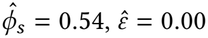, for ADS and 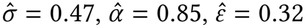 for ClaDS). For unconditional BCR trees (*n* ∈[3, 50 ]), neutral-deviation maps on raw (*i, j*) ranks together with three companion diagnostics (direct pointer/event-type probabilities and hazard-recovered F-matrix cell conditional probabilities and log-likelihoods via (23)) are presented in Supplementary Section S6.

### Data and experimental protocols

All simulator parameter priors, dataset sizes, and neural network training hyperparameters are summarized in Supplementary Table S6.

#### Synthetic benchmarks and human B-cell receptor lineages

Beta-Bernoulli and grape-bunch synthetic protocols are detailed in Supplementary Section S5; in every NLL comparison, `TimetreeLM` and cell-level baselines train without a validation set and are scored at their final epoch. For human BCR repertoires, we analyzed rooted phylograms processed by Johnson et al. [78] from Jaffe (27,710 trees, *n* ∈[3, 50] ) [79] and Tang (65,917 trees, *n* ∈[3, 50] ) [80], clipping the naive outgroup branch, converting root-to-node distances to heterochronous event sequences with ancestry-respecting random tie-breaking, and splitting 80%/20% into train and test sets.

#### Viral phylodynamics (PhyloDeep LARGE and Fig_3)

Following the `LARGE` prior box of Voznica et al. [26] (*n* ∈ [200, 500] ; Supplementary Table S6), we simulated a single shared set of 30,000 training and 1,000 validation timetrees per model at unit timescale 1 / *γ* = 1 used to train both the ranked-shape and waiting-time ensembles. All viral simulations used pure-NumPy Gillespie simulators validated against exact Stadler BD densities and PhyloDeep `Fig_3` summaries. Multi-*K* pooling groups restricted *R*_0_ ∈[1.15, 5.0] and *ρ* ∈[0.05, 1.0] to avoid extinct or sub-sized outbreaks. Published large-tree benchmark trees (the `Fig_3` test set, corresponding to Figure 3 of Voznica et al. [26]) and predictions for CNN-CBLV, FFNN-SS, and fixed-tree BEAST2 MCMC (`BDSKY` for BD; two-state `BDMM` for BDEI and BDSS) were loaded directly from the official PhyloDeep repository [26]. Zero-retraining inference inversion reused the frozen viral ensembles in `float32`, integrating *ρ ∼*Uniform (0.01, 1.0) jointly with the other dimensionless parameters via 3-stage Sobol and defensive Student-*t*_5_ quadrature and integrating log (1 / *γ* )*∼ N* (log*τ*_0_, *σ*^2^ )via 7-point Gauss–Hermite quadrature. We verified these inverted posteriors against exact analytical Stadler BD on all 100 BD trees and contrasted them against live CNN-CBLV and FFNN-SS evaluations under misspecified 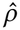.

#### Macroevolutionary diversification and empirical clades

We simulated 30,000 training, 1,000 validation, and 200 test isochronous trees per model (*n* ∈[50, 700] ) across CRBD, DD, Protracted, ClaDS, and asymmetric Weibull ADS [22] (exact priors and training details in Supplementary Table S6). Because CRBD and DD are lineage-exchangeable, they use the exact analytical Yule ranked-shape law (verified against a trained CRBD control network), while Protracted, ClaDS, and ADS train 5-member ranked-shape ensembles and all five models train 5-member waiting-time ensembles. Empirical phylogenies for cetaceans, conifers, and eucalypts were loaded from the published `deep_birth_death` repository [33], and all 42 Jetz bird clades together with their published ClaDS2 MCMC MAP estimates were loaded from the public ClaDS repository (https://github.com/OdileMaliet/ClaDS). Normalized Colless posterior predictive checks simulated 200 trees per clade from each model’s refined posterior matching the observed tip count *n*.

#### Implementation and availability

`TimetreeLM` is implemented in Python 3.12 and PyTorch in the `timetreelm` package (https://github.com/matsengrp/TimetreeLM), with an isolated compatibility shim for F-matrix conversion and reference testing against the cell-level F-matrix codebase `farmrats`. Machine-checked Lean 4 proofs (with zero `sorry`s and standard axioms only) of the discrete combinatorial core (Corollary 1, Supplementary Lemmas S1–S4, and Supplementary Theorems S1–S2), the complete fixed-*d*_key_ rank obstruction (Supplementary Proposition S2), the deterministic Volterra core of the semi-Markov congruence theorem (Supplementary Proposition S5), the Fisher linear-algebra core (Supplementary Proposition S4), and the algebraic and information-theoretic core of Supplementary Proposition S1 are provided in the `lean/` directory of the `TimetreeLM` repository. All lightweight experiment summaries and reproduction scripts are archived in the `TimetreeLM-experiments` repository (https://github.com/matsengrp/TimetreeLM-experiments). Single-GPU scaling benchmarks, synthetic parity tests, and human BCR analyses were executed on an NVIDIA GeForce RTX 5050 (8 GB video RAM, VRAM), and 30,000-tree 5-member SBI ensembles were trained and evaluated on NVIDIA RTX PRO 6000 Blackwell GPUs (96 GB VRAM).

#### Use of generative artificial intelligence

During the preparation of this work, the authors used large language model coding and writing assistants (Anthropic Claude Opus via Claude Code and Google Gemini via Antigravity) under author direction to assist with software engineering, benchmark and figure scripting, Lean 4 proof formalization, LaTeX formatting, and prose editing. All empirical analyses used published phylogenetic datasets, and all training trees were generated by mechanistic forward simulators. The discrete combinatorial theorems, the fixed-*d*_key_ rank obstruction, and the deterministic Volterra and Fisher congruence cores are machine-checked in Lean 4, while neural architecture constructions and continuous-time stochastic bridges are verified against constructive PyTorch witnesses, 2D Volterra solvers, exact analytical baselines, and automated unit tests. The human authors reviewed the mathematical results, numerical validations, and manuscript text and accept full responsibility for the integrity and accuracy of the work.

## Supplementary Materials

**Table S1.**
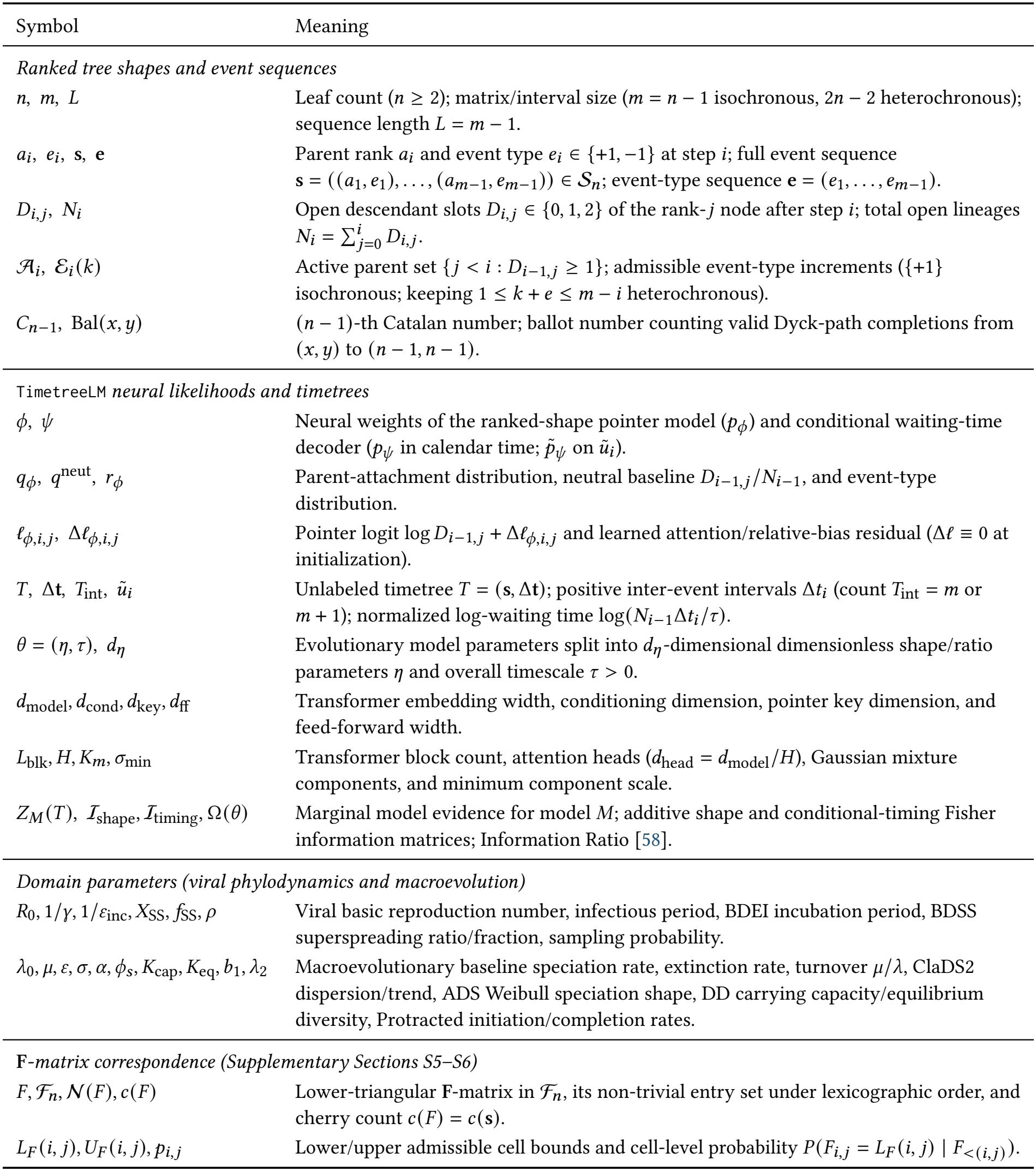
Summary of mathematical notation used across the main text and Supplementary Materials.

**Figure S1.**
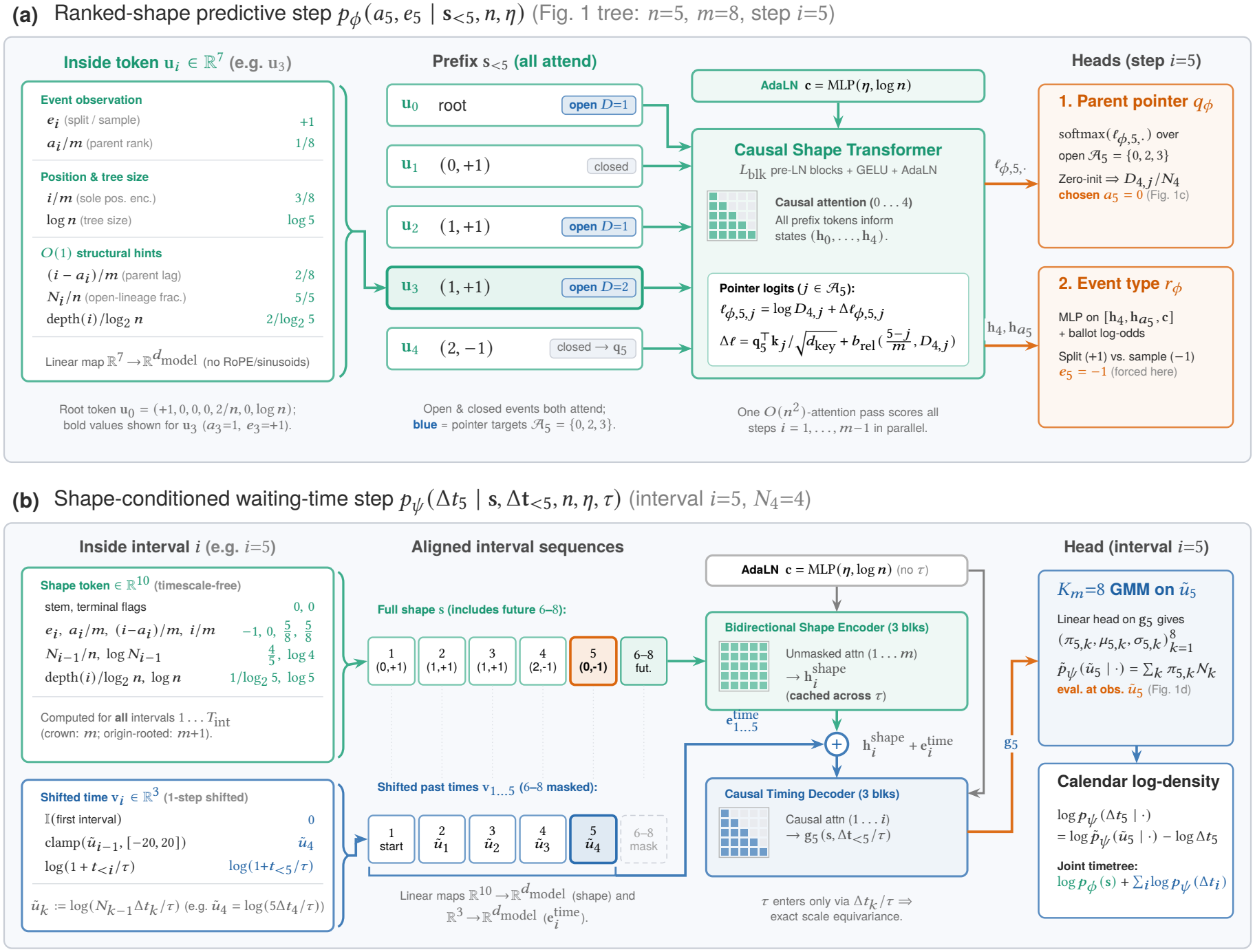
Token features and single-step predictions of TimetreeLM for ranked tree shape and waiting times. Both panels trace step *i* = 5 on the *n* = 5 (*m* = 8) heterochronous tree of Figure 1 (distributions in Figure 1c– d). (a) **Ranked-shape predictive step** *p*_*ϕ*_ (*a*_5_, *e*_5_| **s**_*<*5_, ***n, η*** ). To predict (*a*_5_, *e*_5_) from **s**_*<*5_, each prefix token **u**_*i*_ ∈ ℝ^7^ (6) stores the event, normalized rank *i*/*m* (the only positional input), log *n*, and three *O*(1) summaries (left; values for **u**_3_, *a*_3_ = 1, *e*_3_ = +1). Both open and closed events enter the causal transformer so it sees the full history; closed node 4 still supplies **h**_4_ to form query **q**_5_. Parameters enter every block through **c** = MLP (*η*, log *n*) via adaptive layer normalization (AdaLN), and one *O* (*n*^2^) pass computes (**h**_0_, …, **h**_4_) in parallel. Only open parents (*A*_5_ = {0, 2, 3}, blue badges; *N*_4_ = 4) can receive the next event. For each *j* ∈ *A*_5_, the pointer head shifts log *D*_4,*j*_ by the zero-initialized residual Δ*l*_*ϕ*,5,*j*_ (dot product plus lag bias *b*_rel_), so softmax gives *q*_*ϕ*_ (*a*_5_|·) starting at the neutral law *D*_4,*j*_ /*N*_4_ (Figure 1c). Given *a*_5_ = 0, the event-type head shifts the ballot log-odds using 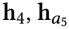, and c when both branching and sampling remain valid. Here four open lineages across ranks 5–8 force leaf sampling (*e*_5_ = −1). (b) **Shape-conditioned waiting-time predictive step** *p*_*ψ*_ (Δ*t*_5_ |s, Δt_*<*5_, *n, η, τ* ). To predict Δ*t*_5_, the model sees the full ranked tree shape s (including future events 6–8) but only earlier waiting times Δt_*<*5_. We rescale each waiting time to ũ_*k*_ := log (*N*_*k*−1_Δ*t*_*k*_ /*τ*) and shift the sequence forward by one step so Δ*t*_5_ cannot leak into its own prediction. Slot *i*’s past-time vector v_*i*_ ∈ ℝ^3^ (bottom left) therefore holds a start flag for interval 1 (no prior waiting time), the clamped previous value ũ_*i*−1_, and cumulative elapsed time log (1 +*t*_*<i*_ /*τ* ). Interval 5 thus sees only ũ_1_, …, ũ_4_ across slots 1–5, with intervals 6–8 masked. In parallel, the 3-block bidirectional shape encoder reads 10 structural features per interval (top left; *i* = 5, *N*_4_ = 4) across all *T*_int_ intervals. Because neither c nor the shape features depend on *τ*, the encoder computes 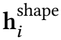 once per (s, *η*) and reuses it across all *τ* quadrature points. Adding the projected past-time vector 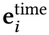 to 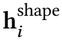 feeds a 3-block causal decoder (attending only to 1 … *i*) to produce g_5_. Rescaling branch lengths and *τ* together leaves every ratio Δ*t*_*k*_/*τ* and g_5_ unchanged, which ensures exact scale equivariance. From g_5_, an 8-component Gaussian mixture scores the observed ũ_5_ (Figure 1d), and subtracting log Δ*t*_5_ gives the calendar-time log-density log *p*_*ψ*_ (Δ*t*_5_ | ·). Summing log *p*_*ψ*_ (Δ*t*_*i*_ | ·) over all *T*_int_ intervals with log *p*_*ϕ*_ (**s** | *n, η*) yields the joint timetree log-likelihood.

## S1. Proofs of main-text results

The discrete algebraic identities of Theorem 1, Corollary 1, and the full proof of Lemma S1 are machine-checked in Lean 4 (zero `sorry`s, standard axioms only) in `lean/TimetreeLM/Neutral.lean` and `Ballot.lean` of the `TimetreeLM` repository.

### Proofs of main-text Theorem 1 and Corollary 1

*Proof of Theorem 1 and Corollary 1*. In (a), prior to conditioning on the stopping rule and total leaf count *n*, the full post-*t*_*i*−1_ subtrees descending from lineages extant at *t*_*i*−1_ are conditionally i.i.d. under shared calendar-time rates; conditioning on the permutation-invariant stopping rule, the *N*_*i*−1_ lineages with sampled descendants, and total leaf count *n* preserves conditional exchangeability across those *N*_*i*−1_ reconstructed subtrees. By permutation symmetry, given the reconstructed prefix s_*<i*_ and event times (*t*_0_, …, *t*_*i*−1_), each of the *N*_*i*−1_ extant lineages is equally likely (probability 1/*N*_*i*−1_) to undergo event *i* independently of (*t*_*i*_, *e*_*i*_), summing to *D*_*i*−1,*j*_ /*N*_*i*−1_ over parent *j*, while the conditional law of (*t*_*i*_, *e*_*i*_) depends on the past only through (*t*_0_, …, *t*_*i*−1_, e_*<i*_) and not on a_≤*i*_; by induction on *i*, the joint density factors out 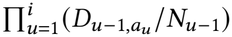 independently of (*t*_0_, …, *t*_*i*_, *e*_*i*_), so (*t*_0_, …, *t*_*i*−1_) is conditionally independent of a_≤ *i*_ given e_*<i*_ and marginalizing over event times gives *q*^neut^ (*a*_*i*_ = *j* | s_*<i*_) = *D*_*i* − 1,*j*_ / *N*_*i* − 1_ and *r* (*e*_*i*_ | s_*<i*_, *a*_*i*_) = *P* (*e*_*i*_ | e_*<i*_). In (b), Kingman’s and Tajima’s isochronous coalescents assign every 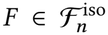 positive probability 2^*n*−1−*c* (*F* )^ /(*n* – 1) !, where *c*(*F*) is the cherry count; evaluating 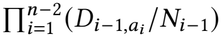 yields denominator 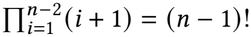 and numerator 2^*n*−1−*c* (*F* )^ because each of the *n* − 1 − *c*(*F*) non-cherry internal nodes is chosen as an internal parent either once (factor 2) or twice (factors 2 · 1 = 2), while each of the *c*(*F*) cherries is never chosen (empty product 1). Because *P* has full support on 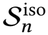, uniqueness of the chain-rule factorization yields *q* (*a*_*i*_ = *j*| s_*<i*_ ) = *D*_*i* − 1,*j*_ /*N*_*i* − 1_. In (c), set *e*_0_ := +1 for the root merge (*N*_0_ = 2). For any fixed heterochronous diagonal e (including simultaneous sampling times resolved by uniform random tie-breaking, which preserves backward-in-time exchangeability among all lineages extant at each sampling time), each of the *n* − 1 coalescent steps *i* ∈ {0, …, *m* − 1} with *e*_*i*_ = +1 merges a uniform pair among *N*_*i*_ lineages with probability 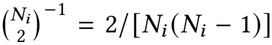, giving 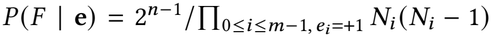. In 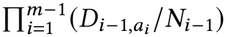 every branching node begins with 2 open lineages and ends with 0 or 1 (since *N*_*m*−1_ = 1), so every one of the *n* − 1 branching nodes is chosen at least once and contributes 2 (once: 2; twice: 2 · 1), yielding numerator 2^*n*−1^. For the denominator, along the ±1 lattice path (*N*_0_, …, *N*_*m*−1_) from *N*_0_ = 2 to *N*_*m*−1_ = 1, every level *k* ≥ 2 has equal counts of up-steps *k* → *k* + 1 (contributing *N*_*i*−1_ = *k*) and down-steps *k* + 1 → *k* (contributing *N*_*i*−1_ = *k* + 1), while level *k* = 1 has one extra down-step 2 → 1 (contributing 2 = *N*_0_(*N*_0_ − 1)); pairing up-steps with down-steps gives 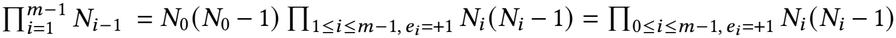 identically. Case (d) shares the same fixed-diagonal uniformity 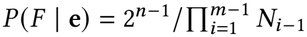 by Eq. (5) and Proposition 4 of [37]. In (c) and (d), because 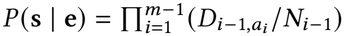 and *P*(**s**) = *P*(**e**) *P*(**s** | **e**), multiplying 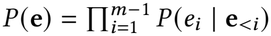 yields 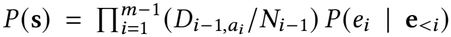, so chain-rule uniqueness on all positive-probability prefixes proves *q*(*a*_*i*_ = *j* | **s**_<*i*_) = *D*_*i*−1,*j*_/*N*_*i*−1_ and *r*(*e*_*i*_ | **s**_<*i*_, *a*_*i*_) = *P*(*e*_*i*_ | **e**_<*i*_). Corollary 1 follows immediately because 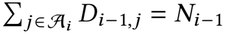, and on 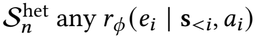 any *r*_*ϕ*_(*e*_*i*_ | **s**_<*i*_, *a*_*i*_) depending only on **e**_<*i*_ factors out of 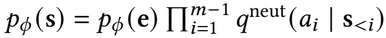, leaving 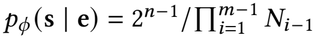 whenever *p*_*ϕ*_(**e**) > 0. □

#### Lemma S1

(Factorial-free ballot transition and log-odds; following [37, §5.2]). *Fix n ≥ 2 (m = 2n − 2). For any valid heterochronous prefix* e_<*i*_ (1 *≤ i ≤ m −* 1*), let x := (i + N*_*i−*1_ *−* 1*)/*2 *and y := (i − N*_*i−*1_ *+* 1*)/*2 *count branching (+*1*) and sampling (−*1*) events in* {0, …, *i −* 1*} (with e*_*0*_ *:= +*1*), and let* 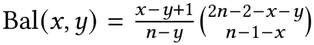 *be the ballot completion count from* (*x, y*) *to* (*n* − 1, *n* − 1) *[37, §5*.*2] (with* 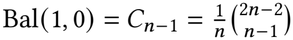. *Then:*

1. *Whenever* |ℰ_*i*_ (*N*_*i*−1_) | = 2, *we have N*_*i*−1_ − 1 ≥ 1 *and n* − 1 − *x* ≥ 1, *the sampling transition probability simplifies without factorials to*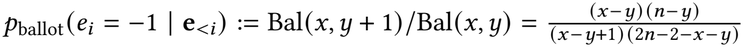, *and its log-odds simplify to* 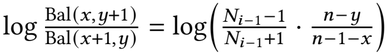, *yielding* (5).
2. *Defining p*_ballot_(*e*_*i*_ = −1 | e_*<i*_) := Bal(*x, y* + 1)/Bal(*x, y*) *for every i* = 1, …, *m* − 1 *(including forced steps where* |ℰ_*i*_ (*N*_*i*−1_) | = 1*) telescopes to p*_ballot_(e) = 1/*C*_*n*−1_ *for every valid heterochronous event-type sequence* e.

*Proof*. When |ℰ_*i*_(*N*_*i*−1_)| = 2, both *N*_*i*−1_ − 1 ≥ 1 and *N*_*i*−1_ + 1 ≤ *m* − *i* = 2*n* − 2 − *i* hold by Definition 1, so *x* − *y* = *N*_*i*−1_ − 1 ≥ 1, *n* − 1 − *x* = (2*n* − 1 − *i* − *N*_*i*−1_)/2 ≥ 1, and *n* − *y* ≥ 2. Applying the ballot formula from [37, §5.2] to (*x, y*), (*x, y* + 1), and (*x* + 1, *y*) cancels all factorials via 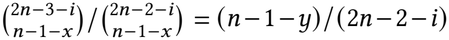 and 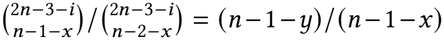, giving both simplified ratios directly. Finally, Bal(*x, y*) = Bal(*x, y* + 1) + Bal(*x* + 1, *y*) (with Bal(*x*′, *y*′) := 0 outside {*y*′ ≤ *x*′ ≤ *n* − 1}), so the transition probabilities telescope from (1, 0) to (*n* − 1, *n* − 1), giving Bal(*n* − 1, *n* − 1)/Bal(1, 0) = 1/*C*_*n*−1_. □

## S2. Expressivity, universal approximation, and identifiability limits of **TimetreeLM**

Here we characterize precisely the class of probability distributions over unlabeled phylogenetic timetrees that `TimetreeLM` can approximate, establish a sharp finite-*d*_key_ rank obstruction for strictly causal pointer keys, and formalize the boundary between distributional universal approximation and statistical parameter identifiability under birth–death congruence classes [40–42, 44, 45]. For systematic verification, `lean/TimetreeLM/` machine-checks the complete proof of Proposition S2 (`RankObstruction.lean`), the deterministic Volterra and post-order tree-induction core of Proposition S5 (`SemiMarkovCongruence.lean`), and the Fisher linear-algebra and algebraic information-theoretic cores of Propositions S4 and S1 (`CongruenceFisher.lean`). Complementing these formal proofs, executable `pytest` suites verify the explicit PyTorch layer constructions of Propositions S1 and S3 (`tests/test_prop_s1_constructive_uat.py`) as well as every intermediate inequality of Proposition S2 and a 2D Stieltjes–Volterra solver and Monte Carlo bridge for Proposition S5 across *k*_*w*_ ∈ { 0.5, 1.0, 2.0} (`tests/test_prop_s2_s5_verification.py`).

Throughout, fix a leaf count *n* ≥ 2 (*m* := *n* − 1 isochronous, *m* := 2*n* − 2 heterochronous), a compact parameter domain 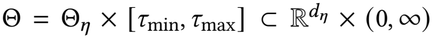, with 0 *< τ*_min_ ≤ *τ*_max_ *<* ∞, and let 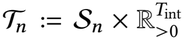 denote the space of unlabeled binary ranked timetrees. In the implementation, the conditioning encoder maps (*η*_std_, log *n*) to 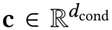 (*d*_cond_ = *d*_model_ in all experiments). For any density family *P*(s, Δt | *n, θ*) on *T*_*n*_, Supplementary Theorem S2 and the probability chain rule yield the exact shape-time autoregressive factorization *P* (s, Δt | *n, θ*) = *P* (s | *n, θ*) ∏_*i*_ *p* (Δ*t*_*i*_ | s, Δt_*<i*_, *n, θ*) with 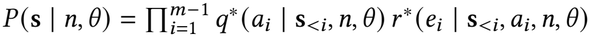.

### Proposition S1

(Conditional universal approximation on S_*n*_ × Θ_*η*_). *Fix n* ≥ 2 *and a compact parameter domain* 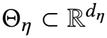 . *Let* {*P* (· | *n, η*) : *η* ∈ Θ_*η*_ } *be any family of probability mass functions on S*_*n*_ *such that η* ↦ *P* (s | *n, η*) *is continuous on* Θ_*η*_ *for every* s ∈ *S*_*n*_. *Then for every ε >* 0, *there exists a conditioned* `TimetreeLM` *ranked-shape network p*_*ϕ*_ (· | *n, η*) *with L*_blk_ = 2 *causal AdaLN transformer blocks, single-head attention (H* = 1*), conditioning dimension d*_cond_ ≥ *d*_*η*_ + 2, *key dimension d*_key_ ≥ max(1, *m* − 1), *and sufficiently large embedding width d*_model_ *and feed-forward width d*_ff_ *such that*

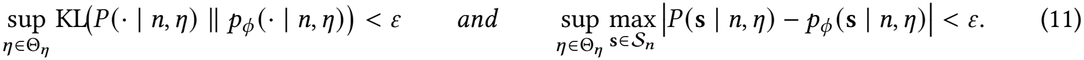

*Proof. Step 1 (Positive mixture smoothing and logit-tolerance reduction)*. If *n* = 2 and the regime is isochronous, then 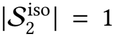 and *p*_*ϕ*_ (s | 2, *η*) = 1 = *P* (s | 2, *η*) identically, so assume *m* − 1 ≥ 1. Set 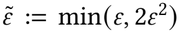 and 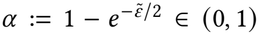, and define the strictly positive continuous mixture *P*_*α*_ (s | *n, η*) = (1−*α*)*P* (s | *n, η*) +*α*/|*S*_*n*_ |. For every 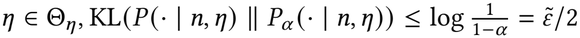. If *p*_*ϕ*_ satisfies 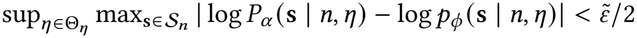, then

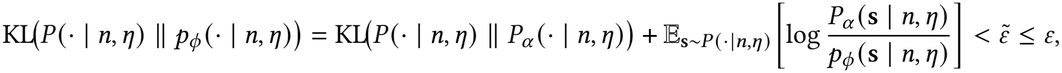

and Pinsker’s inequality gives 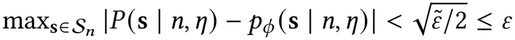, establishing (11).

Because *S*_*n*_ is finite and *P*_*α*_ (s | *n, η*) ≥ *α*/|*S*_*n*_ | *>* 0 is continuous on compact Θ_*η*_, every step conditional 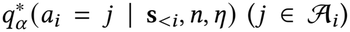 and every non-trivial diagonal conditional 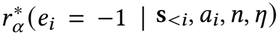 is bounded away from 0 and 1 and continuous on Θ_*η*_. Define the continuous target residual logits

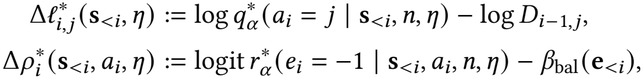

where *β*_bal_ denotes the closed-form ballot log-odds (5). By Lipschitzness of log-softmax and binary log-likelihood, | log softmax(*l*)_*a*_−log softmax(*l*^*\**^)_*a*_ | ≤ 2∥*l*−*l*^*\**^∥_∞_ and | log sigmoid(±*ρ*)−log sigmoid(±*ρ*^*\**^) | ≤ |*ρ* − *ρ*^*\**^| . Hence approximating every 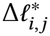 and 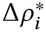 uniformly to tolerance 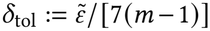 guarantees 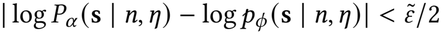.

### Step 2 (Injective conditioning encoder on Θ_η_)

We construct a two-block `TimetreeLM` network realizing tolerance *δ*_tol_ explicitly, matching the exact layer structure of the implementation (including the `LayerNorm` stability constant *ε*_LN_ *>* 0 and the `SiLU` nonlinearity inside `ada_ln`). Inside the conditioning encoder (`Linear` → `SiLU` → `Linear` → `LayerNorm` with width *d*_cond_ ≥ *d*_*η*_ + 2), choose a constant *B >* 0 so that *η*_std,*k*_ + *B* ≥ 0 for all *η* ∈ Θ_*η*_ and 1 ≤ *k* ≤ *d*_*η*_. Set the first linear layer to output *h*_*k*_ = SiLU(*η*_std,*k*_ + *B*) for 1 ≤ *k* ≤ *d*_*η*_, constant anchor 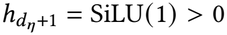, and 0 in remaining coordinates, and set the second linear layer to output the exact zero-mean vector 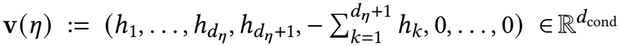. After standardization by `LayerNorm`, coordinate *d*_*η*_ + 1 equals SiLU(1)/*s*(*η*) *>* 0, where 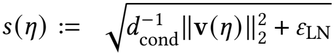, which recovers *s* (*η*) uniquely and therefore recovers 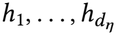 uniquely; because SiLU is strictly increasing on [0, ∞), the standardized map is strictly injective on Θ_*η*_. Setting the affine parameters of the conditioning `LayerNorm` to scale 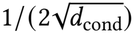 and shift +1 places every coordinate of c (*η*) in [1 /2, 3 /2] ⊂ (0, ∞), on which the `SiLU` activation inside each block’s `ada_ln` is a smooth diffeomorphism; thus *η* ↦ SiLU (c (*η))* is a homeomorphism from Θ_*η*_ onto a compact subset of 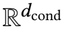. *Step 3 (Two-block causal prefix memorization and query synthesis)*. Let *d*_act_ := 6 (*m* −1) + *d*_cond_ + 11, and partition the first *d*_act_ coordinates of the residual stream 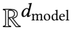 (*d*_model_ ≥ *d*_act_ chosen in Step 4, with all remaining *d*_model_ − *d*_act_ padding coordinates kept identically 0 throughout) into disjoint coordinate blocks: raw token coordinates ℬ _in_ (7 dims), a scalar anchor coordinate ℬ _anc_ (1 dim), a linear mean-cancellation coordinate ℬ _mean_ (1 dim), rank one-hot key coordinates ℬ _key_ (*m* − 1 dims), per-rank token-slot coordinates ℬ_slot_ (2 (*m* – 1) dims), gathered prefix coordinates ℬ _pref_ (2 (*m* – 1) dims), conditioning-injection coordinates ℬ_cond_ (*d*_cond_ dims), output query coordinates ℬ _qry_ (*m* – 1 dims), and two nonlinear balancing coordinates ℬ_bal_ (2 dims). Note that for any remaining coordinates with sum *S* and squared Euclidean norm *Q*, choosing 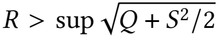 yields continuous real balancing coordinates 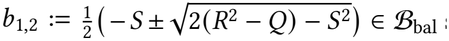 satisfying *b*_1_ +*b*_2_ +*S* = 0 and 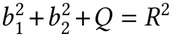 identically. Because every prefix token u_*t*_ (0 ≤ *t* ≤ *m* − 2) carries the exact rank fraction *t*/*m* and (*a*_*t*_ /*m, e*_*t*_ ) (with *a*_0_ := 0, *e*_0_ := +1), the input linear projection writes u_*t*_ into ℬ_in_, constant 1 into ℬ_anc_, and 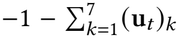 into ℬ_mean_ (all other blocks 0). In Block 1, set `attn.out_proj` = 0 (so attention acts as an identity skip, making `block1.norm1` vacuous) and set `ada_ln` = 0 (identity residual gates). Because the input vector has zero mean and fixed anchor 1 in ℬ_anc_, `block1.norm2` is strictly injective on the finite set of distinct token values {u_*t*_ } across all s ∈ *S*_*n*_ and 0 ≤ *t* ≤ *m* − 2. By universal approximation of one-hidden-layer GELU MLPs on finite sets, set the Block 1 FFN output rows for ℬ_anc_, ℬ_pref_, ℬ_cond_, ℬ_qry_ and all padding coordinates identically to 0, and choose its remaining weights so that the FFN cancels ℬ_in_ and ℬ_mean_, writes the one-hot indicator e_*t*_ ∈ ℝ^*m*−1^ into ℬ_key_, writes (*a*_*t*_ /*m, e*_*t*_ ) into coordinates (2*t*, 2*t* + 1) of ℬ_slot_ (and 0 elsewhere), and writes the balancing entries (*b*_1_, *b*_2_) ∈ ℬ_bal_ giving exact mean 0 and fixed Euclidean norm *R*_1_ *>* 0 (uniformly to error *ϵ*_1_ *>* 0 chosen small below, while preserving exact B_anc_ = 1 and ℬ_cond_ = 0). Thus `block2.norm1` acts as fixed scalar multiplication by 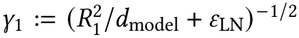 up to *O* (*ϵ*_1_).

In Block 2, set the attention query and key projections to 0 (giving uniform causal attention weights *α*_*i*−1,*t*_ = 1/*i* for 0 ≤ *t* ≤ *i* − 1), set `shift_msa` = `scale_msa` = `gate_msa` = 0 (unit residual gate 1 + 0), and set the value/output projections (absorbing 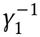) to read ℬ_slot_, write into ℬ_pref_, and write the negative sum of ℬ_pref_ into ℬ_mean_ while leaving all other blocks identically untouched. At position *i* − 1 (1 ≤ *i* ≤ *m* − 1), ℬ_pref_ then holds (up to *O* (*ϵ*_1_))

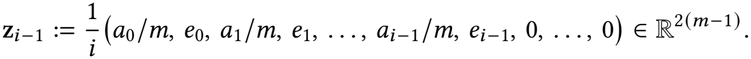

Because *e*_*t*_ ∈ {−1,+1} is nonzero for *t* ≤ *i* − 1 and 0 for *t* ≥ *i, i* is uniquely determined from z_*i* − 1_ and the finite set {z_*i* − 1_ : 1 ≤ *i* ≤ *m* − 1, s_*<i*_ ∈ *S*_*n,<i*_} has positive minimum pairwise separation ≥1/ [*m* (*m* − 1)] . Choosing *ϵ*_1_ sufficiently small preserves this separation; because the pre-`block2.norm2` vector has mean 0 (up to *O*(*ϵ*_1_) ) and exact anchor 1 in ℬ_anc_, `block2.norm2` is strictly injective on the finite prefix set 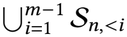. In Block 2’s FFN sublayer, set `scale_mlp` = 0, `gate_mlp` = 0, and set `shift_mlp` to map SiLU (c( *η*)) identically into ℬ_cond_ (which is identically 0 in the residual stream). The input to Block 2’s GELU MLP is therefore a continuous injective embedding of the compact space 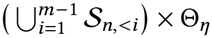. By universal approximation of one-hidden-layer GELU MLPs on compact sets, set Block 2’s FFN output rows for ℬ_key_, ℬ_pref_ and all padding coordinates identically to 0, and choose its remaining weights to write 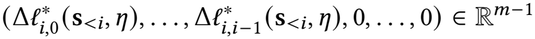 into ℬ_qry_ and update ℬ_bal_ continuously so that the post-Block-2 residual vector has mean 0 and fixed norm *R*_2_ *>* 0 uniformly over (s_*<i*_, *η*) (up to arbitrarily small *ϵ*_2_ *>* 0). Setting the affine parameters of `final_norm` to weight 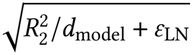 and bias 0 makes `final_norm` the identity on the active manifold up to *O* (*ϵ*_2_ ).

### Step 4 (Head readouts and non-circular width selection)

In the heterochronous case, the event-type head MLP (hidden width *d*_model_) receives 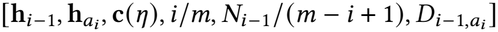, where on the exact (*ϵ*_1_ = *ϵ*_2_ = 0) active coordinates h_*i* −1_ injectively encodes s_*<i*_ via ℬ_pref_, 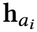 encodes *a*_*i*_ via ℬ _key_, and c (*η*) injectively encodes *η*. Choose a one-hidden-layer GELU event-type head of width *W*_diag_ (depending only on the active blocks) approximating 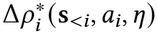 to tolerance *δ*_tol_ /2 on the exact active coordinates, and fix *d*_model_ ≥ max(*d*_act_,*W*_diag_) (zero-padding excess coordinates and unused hidden units, which preserves *R*_1_, *R*_2_ and the `final_norm` identity). Set *b*_rel_ ≡ 0, set *W*_*K*_ to extract 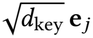 from ℬ_key_ into the first *m* − 1 coordinates of 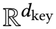 (valid since *d*_key_ ≥ *m* − 1), and set *W*_*Q*_ to extract ℬ_qry_ (with zero weights on its auxiliary conditioning columns). Finally, choose (*ϵ*_1_, *ϵ*_2_) sufficiently small (and zero-pad the smaller block FFN to a shared width *d*_ff_ ) so that both 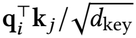 and the continuous event-type head approximate 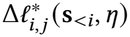 and 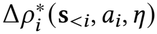 uniformly to tolerance *δ*_tol_ for every 1 ≤ *i* ≤ *m* − 1, *j* ∈ *A*_*i*_, s ∈ *S*_*n*_, and *η* ∈ Θ_*η*_. □

Proposition S1 relies on *d*_key_ ≥ *m* − 1. In practice, `TimetreeLM` holds *d*_key_ fixed (e.g., *d*_key_ = 128) as tree size *n* grows into the hundreds or thousands (*m* ≫ *d*_key_). The next result proves that fixed *d*_key_ imposes a sharp, global, architecture-intrinsic rank obstruction that cannot be removed by increasing transformer depth, embedding width *d*_model_, head count *H*, or relative-bias capacity *b*_rel_.

#### Proposition S2

(Fixed-*d*_key_ rank obstruction and retroactive subtree bottleneck). *Fix d*_key_ ≥ 1 *and consider any* `TimetreeLM` *ranked-shape network with pointer head* (2) *of key dimension d*_key_, *regardless of transformer depth L*_blk_, *embedding width d*_model_, *head count H, or relative-bias capacity b*_rel_.

1. *For every tree* s ∈ *S*_*n*_ *and parameter η, the bilinear logit residual matrix* 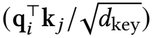 *over* 1 ≤ *i < m*, 0 ≤ *j < m* − 1 *has rank at most d*_key_.
2. *Fix any integer K*_par_ *> d*_key_ + 1 *and any leaf count n* ≥ 4*K*_par_ + 2, *and set r*_0_ := 2*K*_par_ − 1. *Consider the valid branching distribution P on* 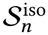 *constructed as follows:*
  - *ranks* 1, …, *r*_0_ *follow the deterministic complete-binary prefix a*_*t*_ = ⌊(*t* − 1)/2⌋, *leaving reservoir root j*_0_ := *K*_par_ − 1 *with* 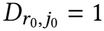 *and K*_par_ *target parents j*_*u*_ := *K*_par_ − 1 + *u (u* = 1, …, *K*_par_*) each with* 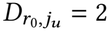;
  - *ranks r*_0_ +*u (u* = 1, …, *K*_par_*) deterministically choose* 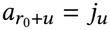, *dropping every j*_*u*_ *to* 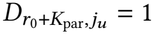 *and creating its first child* 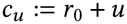*with* 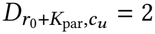;
  - *at ranks r*_0_ + *K*_par_ +*u (u* = 1, …, *K*_par_*), draw z*_*u*_ ∼ Bernoulli(1/2) *independently: if z*_*u*_ = 1, *branch* 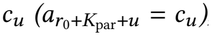, *and if z*_*u*_ = 0, *branch the newest open node in the disjoint reservoir subtree rooted at j*_0_ *(preserving* ≥ 1 *open reservoir slot at every step);*
  - *at step i* := *r*_0_ + 2*K*_par_ + 1 = 4*K*_par_ ≤ *m* − 1, *select among* 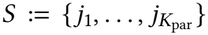 *with retroactive sibling-dependent probabilities*

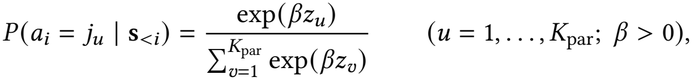 *and zero mass outside S (any remaining steps i* + 1, …, *m* − 1 *follow q*^neut^).
  *Then every* `TimetreeLM` *network with key dimension d*_key_ *incurs a strictly positive irreducible step-i KL divergence bounded below globally by*

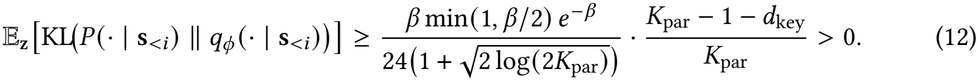

*Moreover, whenever K*_par_ ≥ 4(*d*_key_ + 1), *there exists a positive constant* κ(*β*) *>* 0 *independent of K*_par_ *and d*_key_ *such that* E_z_ [KL(*P* (· | s_*<i*_) ∥ *q*_*ϕ*_ (· | s_*<i*_))] ≥ κ(*β*).

*Proof*. Part (1) is immediate because q_*i*_, 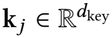.

*Step 1 (Tree-prefix feasibility and causal key/bias invariance)*. For Part (2), verify feasibility first: after step *r*_0_ = 2*K*_par_ − 1, 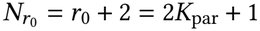, with 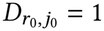 and 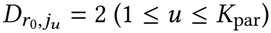. Each reservoir split replaces one open reservoir slot with two, keeping the reservoir subtree non-empty for all *K*_par_ draws; and *n* ≥ 4*K*_par_ + 2 ensures *i* = 4*K*_par_ ≤ *n* − 2 = *m* − 1. Across all 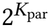 realizations of 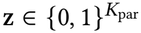, the prefix 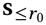 is identical. Because `TimetreeLM` is strictly causal, each key 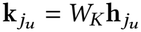 depends solely on 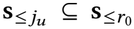 and is therefore constant across all z. Likewise, at step *i* = 4*K*_par_, every *j*_*u*_ ∈ *S* has identical lag (*i* − *j*_*u*_)/*m* and identical open-lineage count 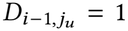 across all z, so the vector b := 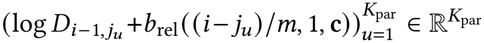 is independent of z. Write 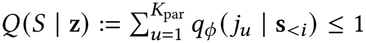 and define the renormalized distribution 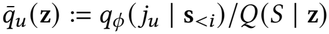 on *S*. Since *P* (*a*_*i*_ ∈ *S* | s_*<i*_) = 1,

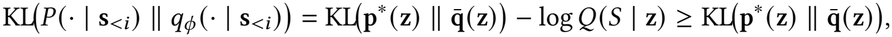

where 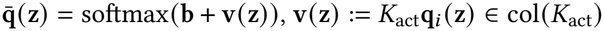, and 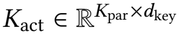 has rows 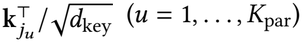.

### Step 2 (Global rank-constrained KL duality and odd-perturbation entropy bound)

Let 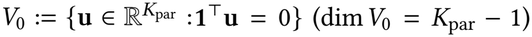, let 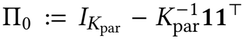, let *W* := col(Π_0_*K*_act_) ⊆ *V*_0_ (dim*W* ≤ *d*_key_), and let *W* ^⊥^ be the orthogonal complement of *W* inside *V*_0_ (dim*W* ^⊥^ ≥ *K*_par_ − 1 − *d*_key_ ≥ 1). For any fixed z and any probability vector 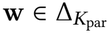 satisfying w − p^*\**^ (z) ∈ *W* ^⊥^, note that ⟨w − p^*\**^(z), v (z) ⟩ = ⟨w −p^*\**^ (z), Π_0_v (z) ⟩= 0 (since w − p^*\**^∈ *V*_0_ ⊥ 1 and Π_0_v ∈*W* ). Expanding 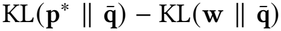cancels the log-normalizer of 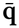and yields the exact global duality identity

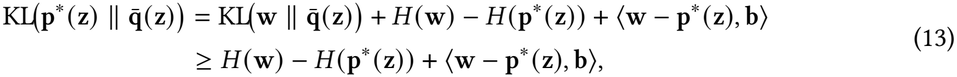

where *H* (p) := − ∑_*u*_ *p*_*u*_ log *p*_*u*_ is Shannon entropy. Set 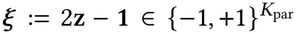 (i.i.d. Rademacher coordinates), so log 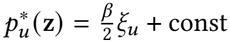 and 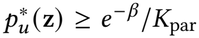for all *u*, z. Consider any perturbation w(*ξ* ) := p^*\**^ (z) + ***δ*** (*ξ* ) where ***δ*** (*ξ* ) ∈ *W* ^⊥^ is an odd function of *ξ* (***δ*** (−*ξ* ) = −***δ*** (*ξ* )) satisfying 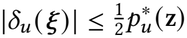 for all *u*. Then 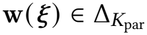(since 1^*⊤*^***δ*** = 0 and 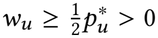), oddness yields E_*ξ*_ [⟨***δ*** (*ξ* ), b⟩] = 0 identically, and the elementary inequality (1+*x*) log(1+*x*) ≤ *x* +*x*^2^ for all *x >* −1 (applied to 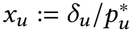 gives

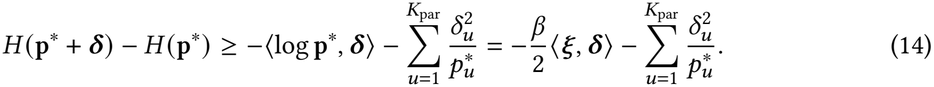

### Step 3 (Global bound (12) for every K_par_ > d_key_ + 1)

Let 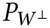 denote orthogonal projection onto *W* ^⊥^, set 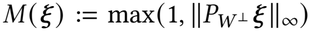(even in *ξ* ), and choose 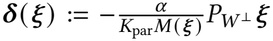 with 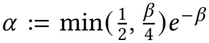. Then 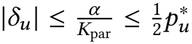, and substituting into (14) using 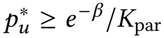, *M* ≥ 1, and *αe*^*β*^ ≤ *β*/4 yields

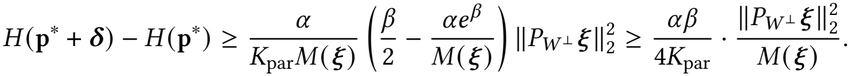

Set 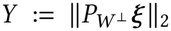. Taking expectations over *ξ* and applying Cauchy–Schwarz gives E[*Y* ^2^/*M*] ≥ (E[*Y* ])^2^/E[*M*]. Expanding E[*ξ*_*u*_*ξ*_*v*_*ξ*_*a*_*ξ*_*b*_] with 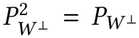 yields E[*Y* ^4^] ≤ 3(dim*W* ^⊥^)^2^; by Hölder’s inequality, E [*Y* ^2^] = E [*Y* ^2/3^*Y* ^4/3^ ] ≤ (E [*Y*]) ^2/3^ (E [*Y*^4^])^1/3^, so 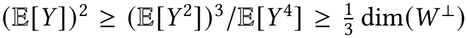. Finally, Hoeffding’s maximal inequality gives 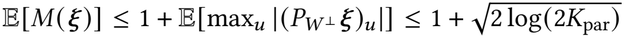 (since each row of 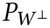 has *l*_2_-norm ≤ 1), establishing (12) via (13).

### Step 4 (Dimension-free lower bound κ(β) > 0 for K_par_ ≥ 4(d_key_ + 1))

When *K*_par_ ≥ 4(*d*_key_ + 1) (so *K*_par_ ≥ 8), let u_0_(*ξ* ) maximize ⟨u, *ξ* ⟩ over {u ∈ *W* ^⊥^ : ∥u∥_∞_ ≤ 1}, define the odd maximizer 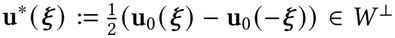 (which remains feasible with ∥u^*\**^ ∥_∞_ ≤ 1 and optimal by symmetry of the feasible set), and set 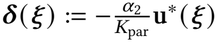 with *α*_2_ *>* 0 chosen below. Fixing the convention sign(0) := +1, Hahn–Banach / linear-programming duality on 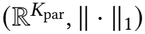 gives

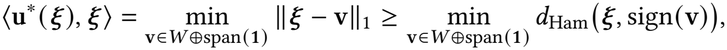

since |*ξ*_*u*_ − *v*_*u*_ | ≥ 1 whenever *ξ*_*u*_ ≠ sign(*v*_*u*_) (including *v*_*u*_ = 0). Because 1 ∈ *W* ⊕ span(1), perturbing any v to v + *ϵ*1 for sufficiently small *ϵ >* 0 eliminates all zero coordinates without altering sign(v), placing every realizable sign(v) inside the strict hyperplane-chamber set of *W* ⊕ span(1). Because dim(*W* ⊕span(1)) ≤ *d*_key_+1, Cover’s hyperplane sign-counting theorem bounds the number of realizable sign vectors 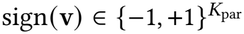 by

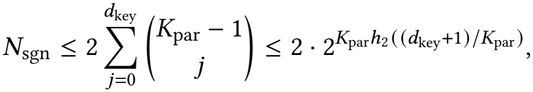

where *h*_2_ is binary entropy. For *K*_par_ ≥ 44, *h*_2_((*d*_key_ + 1)/*K*_par_) ≤ *h*_2_(1/4) *<* 0.812, so a Hamming ball of radius 0.02*K*_par_ around all *N*_sgn_ sign vectors covers at most 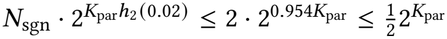 points, giving 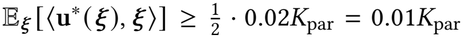. For 8 ≤ *K*_par_ *<* 44, substituting the feasible vector u = *P*_*W*^⊥^_ *ξ* /*M* (*ξ* ) ∈ *W* ^⊥^ (∥u∥_∞_ ≤ 1) into Step 3 directly gives 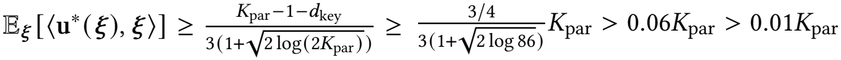. Hence E_*ξ*_ [⟨u^*\**^ (*ξ* ), *ξ* ⟩] ≥ *c*_0_*K*_par_ holds with explicit *c*_0_ = 0.01 for every *K*_par_ ≥ 4(*d*_key_ + 1). Substituting 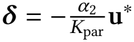 into (14) with |*δ*_*u*_ | ≤ *α*_2_/*K*_par_ and 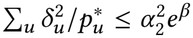 gives 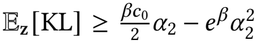; choosing 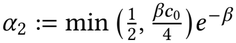 yields a strictly positive constant κ(*β*) *>* 0 independent of *K*_par_ and *d*_key_. □

#### Biological interpretation of Proposition S2

Why does *d*_key_ = 128 nonetheless achieve near-exact densities on viral and macroevolutionary trees with *n* = 500–700 (*m* = 673–998)? Lineage-age effects (ADS Weibull hazards, BDEI exposed refractory periods) depend primarily on (*i* – *j*) /*m* and *D*_*i* − 1,*j*_, which enter directly through *b*_rel_, while propensities determined by a node’s ancestry up to rank *j* (such as an unopened node *D*_*i*−1,*j*_ = 2 before either child splits) need only *O* (1) key dimensions. The rank obstruction arises specifically when more than *d*_key_ active half-open parents (*D*_*i*−1,*j*_ = 1) require independent *retroactive* posterior rate updates from the post-*j* descendant subtrees of their first children. Empirically, *d*_key_ = 128 does not limit accuracy across our viral and macroevolutionary benchmarks through *n* = 700.

##### Proposition S3

(Waiting-time decoder universality and KL moment condition). *Fix n* ≥ 2 *and a compact parameter box* Θ = Θ_*η*_ × [*τ*_min_, *τ*_max_]. *Let p*^*\**^(Δt | s, *n, η, τ*) *be any scale-equivariant conditional density family satisfying* 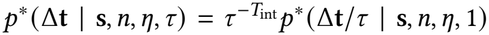 *whose dimensionless log-coalescent joint density* 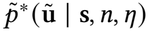 *and step conditionals* 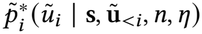 *(under ũ*_*i*_ = log(*N*_*i*−1_Δ*t*_*i*_/*τ*)*) are continuous in* (ũ, *η*).

1. (*L*^1^/total-variation universality.) *As the mixture size K*_*m*_ → ∞, *minimum component scale σ*_min_ → 0^+^, *causal input clamp C* → ∞ *(hardcoded to C* = 20 *in the current implementation), and transformer encoder/decoder capacity grow, there exists a sequence of waiting-time decoder networks p*_*ψ*_ *satisfying exact dimensional equivariance such that*

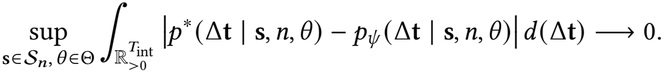
2. (KL finiteness condition.) *For any fixed finite K*_*m*_ ≥ 1 *and σ*_min_ *>* 0, *the step-i KL divergence* 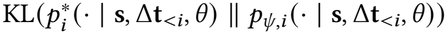 *is invariant under* Δ*t*_*i*_ ↦ *ũ*_*i*_ *and is finite if and only if the target has finite second log-moment* 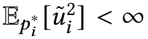 *and finite lower differential entropy*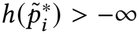. *In particular, KL is finite for constant-rate Yule/birth–death (ũ*_*i*_ ∼ *Min-Gumbel), Gamma, Weibull (ϕ*_*s*_ *>* 0*), and Pareto waiting times, but diverges for super-heavy log-Pareto waiting times with* E[(log Δ*t*_*i*_)^2^] = ∞.

*Proof*. Because Δ*t*_***i***_ ↦ *ũ*_***i***_ = log(*N*_***i*−*1***_Δ*t*_***i***_/*τ*) is a smooth diffeomorphism of ℝ_**>0**_ onto ℝ with shared Jacobian 1/Δ*t*_***i***_, both *L*^1^ distance and KL divergence are invariant under transforming from Δ**t** to **ũ**.

For Part (1), fix *ε* ∈ (0, 1) without loss of generality (indexing the *T*_**int**_ intervals as 1, …, *T*_**int**_). Because 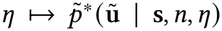 is continuous on compact Θ_***η***_, Scheffé’s lemma implies that 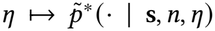 is continuous in 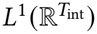; hence the family 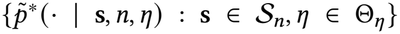 is *L*^1^-compact and therefore uniformly tight. Choose a first radius *R*_**1**_ > 0 such that 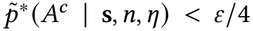 uniformly, where 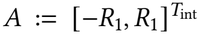, and set the causal input clamp *C* > *R*_**1**_. Next, for each step *i*, continuity of 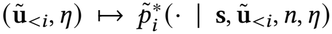 together with Scheffé’s lemma implies uniform tightness over the compact domain *S*_***n***_ × [−*R*_**1**_, *R*_**1**_]^*i*−*1*^ × Θ_***η***_. Choose a second radius *R*_**2**_ ≥ *R*_**1**_ such that 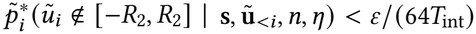 uniformly over *S*_***n***_ × [−*R*_**1**_, *R*_**1**_]^*i*−*1*^ × Θ_***η***_. Truncate 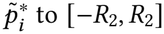, renormalize to a probability density 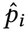 on [−*R*_**2**_, *R*_**2**_], convolve with 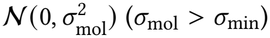, discretize the convolution integral over [−*R*_**2**_, *R*_**2**_] via a *K*_***m***_-point uniform Riemann sum with centers *μ*_***k***_ ∈ [−*R*_**2**_, *R*_**2**_] and weights *π*_***k***_, and floor the weights via 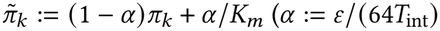 so that 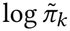 is continuous and bounded on *S*_***n***_ × [−*R*_**1**_, *R*_**1**_]^*i*−*1*^ × Θ_***η***_. For sufficiently small *σ*_**mol**_ and large *K*_***m***_, this continuous conditional *K*_***m***_-component Gaussian mixture 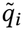 satisfies 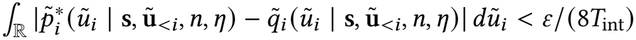 uniformly on *S*_***n***_ × [−*R*_**1**_, *R*_**1**_]^*i*−*1*^ × Θ_***η***_.

Inside the waiting-time decoder, setting the zero-gated linear `ada_lin` gate biases in two bidirectional encoder blocks to 1 and following the `LayerNorm` and balancing construction of Proposition S1 gives an injective bidirectional encoding of **s** (preserving step indices via the shape token’s position fraction). In two causal decoder blocks, setting 0-indexed column 2 of `time_proj` (the cumulative elapsed-time feature) to 0 allows Decoder Block 1’s FFN to route each unclamped scalar *ũ*_***t*−*1***_ on *A* into its step-indexed slot *t*, after which Decoder Block 2’s uniform causal attention gathers **ũ**_***<i***_ into orthogonalized slots and its `ada_ln` sublayer injects SiLU(**c**(*η*)) as in Proposition S1, enabling the decoder FFN and `gmm_head` to approximate 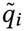 so that 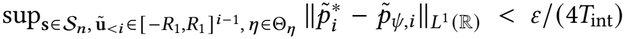. Finally, because 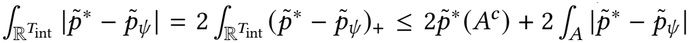 and 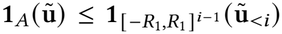 holds for every *i*, telescoping the product difference inside *A* yields

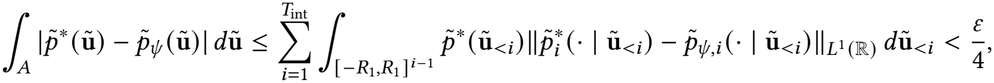

giving 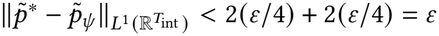 uniformly.

For Part (2), for any fixed *K*_***m***_-component Gaussian mixture 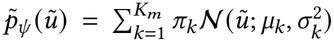 with *σ*_**min**_ ≤ *σ*_***k***_ ≤ *σ*_**max**_ < ∞, there exist constants *a*_**1**_, *a*_**2**_ > 0 and *b*_**1**_, *b*_**2**_ ∈ ℝ such that 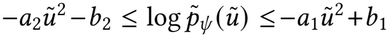 for all *ũ* ∈ ℝ. To avoid ∞ − ∞ indeterminacy, apply the Donsker–Varadhan variational formula to the bounded test function 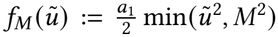: because 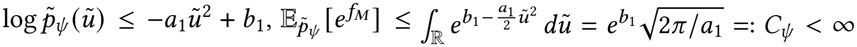 independently of *M*, so 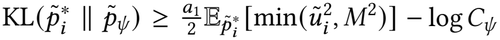, and letting *M* → ∞ by monotone convergence shows 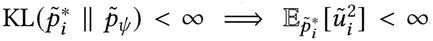. Conversely, whenever 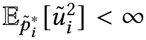, Gaussian maximum entropy ensures 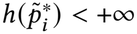 and the quadratic bounds ensure 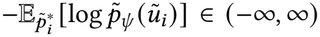, so the identity 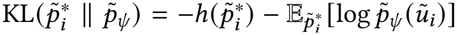 holds without indeterminacy and is finite if and only if 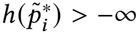. For Weibull 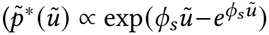 for any *ϕ*_***s***_ > 0, reducing to Min-Gumbel at *ϕ*_***s***_ = 1) and Gamma 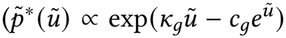 for shape *κ*_***g***_ > 0, rate *c*_***g***_ > 0), the left tail decays exponentially and the right tail super-exponentially, giving E[*ũ*^2^] < ∞ and finite 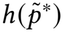. For Pareto (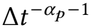 on [*t*_**0**_, ∞), *α*_***p***_ > 0), *ũ* has an exponential right tail 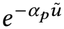 on [log(*Nt*_**0**_/*τ*), ∞), again giving E[*ũ*^2^] < ∞ and finite 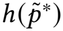. □

Finally, we formalize why universal approximation of tree-space densities does not bypass fundamental phylogenetic identifiability limits [40–42, 44, 45, 73], and show how TimetreeLM’s differentiable neural Fisher information matrix directly diagnoses congruence classes via Parag et al.’s Information Ratio [58].

##### Proposition S4

**(Congruence-class invariance, Fisher nullspace, and Information Ratio)**. *Let* {*P*_***θ***_(· | *n*) : *θ* ∈ *Θ*} *be a finite-dimensional parametric family of strictly positive unlabeled timetree densities on T*_***n***_ (*for example, finite-dimensional parametric subfamilies of homogeneous extant birth–death [40, 44], homogeneous serially sampled birth–death–sampling [42, 45], unknown-ρ constant-rate birth–death [41, 42], or unknown-removal-probability sampled-ancestor and fossilized birth–death [43, 73]*) *such that *θ* ↦ P*_***θ***_(*T* | *n*) *is continuous and C*^1^ *on int*(*Θ*) *with square-integrable scores and dominated-convergence regularity justifying differentiation under* ∫ *p*(Δ**t** | **s**, *n, θ*) *d*(Δ**t**) *= 1. Let C* ⊂ *int*(*Θ*) *be a smooth congruence submanifold of dimension d*_***C***_ ≥ *1 on which P*_***θ***_(· | *n*) *is constant for all θ* ∈ *C, and suppose a continuous C*^1^ `TimetreeLM` *family p*_***ϕ***,***ψ***_(· | *n, θ*) *attains the unconstrained* (*zero-KL*) *population forward-KL optimum* E_***θ∼π***_*[KL*(*P*_***θ***_(· | *n*) ∥ *p*_***ϕ***,***ψ***_(· | *n, θ*))] = 0 *on a full-support prior π over Θ. Then for every θ* ∈ *C:*

1. (Score orthogonality and Fisher singularity.) The neural score vector satisfies ∇_***θ***_ log *p*_***ϕ***,***ψ***_(*T* | *n, θ*) ⊥ *T*_***θ***_*C* almost surely, and the total, shape, and conditional-timing Fisher matrices satisfy *T*_***θ***_*C* ⊆ ker *ℐ*_**total**_(*θ*) = ker *ℐ*_**shape**_(*θ*) ∩ ker *ℐ*_**timing**_(*θ*), so dim ker *ℐ*_**total**_(*θ*) ≥ *d*_***C***_ and det *I*_**total**_(*θ*) = 0.
2. (Shape Fisher structure under lineage exchangeability.) Suppose in addition that 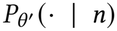 is lineage-exchangeable (Theorem 1) on an open neighborhood *U* ⊂ Θ of *θ*. In the isochronous regime, *ℐ*_**shape**_(*θ*) ≡ 0 identically; in the heterochronous regime, the parent-attachment score vanishes identically (∇_***θ***_ log *q*_***ϕ***_ ≡ 0), leaving *ℐ*_**shape**_(*θ*) = *ℐ*_***e***_(*θ*) (the Fisher information of the event-type law *P*_***θ***_(*e* | *n*), which vanishes along *T*_***θ***_*C* but is generally nonzero transverse to *C*).
3. (Vanishing Information Ratio and identifiable transverse coordinates.) For any strictly positive-definite prior precision matrix *P*(*θ*) ≻ 0, the Information Ratio of [58] (extended continuously to singular *ℐ*_**total**_ via the determinant ratio),

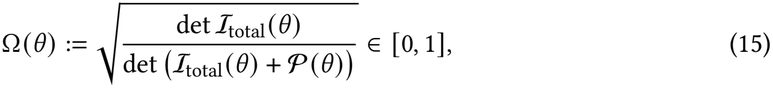 *vanishes identically* (*Ω*(*θ*) *= 0*). *Conversely, if d*_***C***_ *<* dim *Θ*, ker *ℐ*_***total***_(*θ*) *= T*_***θ***_*C* (*exact Fisher-identifiability transverse to C*), *and *θ* ↦* (*ζ*(*θ*), *ν*(*θ*)) *is a local diffeomorphism whose level sets* {*ζ = const*} *coincide locally with C, then the transverse Fisher block ℐ*_***ζζ***_(*θ*) *is strictly positive definite and Ω*_***ζ***_(*θ*) *> 0 for any transverse prior precision P*_***ζ***_(*θ*) ≻ *0*.

*Proof*. At the unconstrained population forward-KL optimum of [81], E_***θ∼π***_[KL(*P*_***θ***_(· | *n*) ∥ *p*_***ϕ***,***ψ***_(· | *n, θ*))] = 0 implies KL(*P*_***θ***_(· | *n*) ∥ *p*_***ϕ***,***ψ***_(· | *n, θ*)) = 0 on a set Θ_**0**_ ⊆ Θ with *π*(Θ_**0**_) = 1, which is dense in Θ by full support of *π*. Picking a countable dense subset *D* ⊂ Θ_**0**_ yields a single measure-zero set 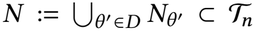 outside which 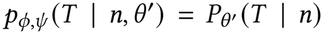 for all *θ′* ∈ *D*, and hence for all *θ′* ∈ Θ by continuity in *θ′*. For any smooth curve *γ*(*s*) ⊂ *C* with *γ*(0) = *θ* and 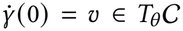, constancy of *θ* ↦ log *P*_***θ***_(*T* | *n*) along *C* yields *v*^⊤^∇_***θ***_ log *p*_***ϕ***,***ψ***_(*T* | *n, θ*) = 0 almost surely. Hence *v*^⊤^*ℐ*_**total**_(*θ*)*v* = E[(*v*^⊤^∇_***θ***_ log *p*_***ϕ***,***ψ***_)^2^] = 0, proving *T*_***θ***_*C* ⊆ ker *ℐ*_**total**_(*θ*) and det *ℐ*_**total**_(*θ*) = 0. Under the stated regularity conditions, the additive decomposition (10) gives *ℐ*_**total**_(*θ*) = *ℐ*_**shape**_(*θ*) + *ℐ*_**timing**_(*θ*) with both summands positive semidefinite, whence ker *ℐ*_**total**_(*θ*) = ker *ℐ*_**shape**_(*θ*) ∩ ker *ℐ*_**timing**_(*θ*), proving (1).

For (2), on the open neighborhood *U* of *θ*, Theorem 1 implies *q*_***ϕ***_(*a*_***i***_ | **s**_***<i***_, *n, θ′*) = *q*^neut^(*a*_***i***_ | **s**_***<i***_) identically for all *θ′* ∈ *U*, so ∇_***θ***_ log *q*_***ϕ***_ ≡ 0 at *θ*. In the isochronous regime, *r*_***ϕ***_ ≡ 1, so ∇_***θ***_ log *p*_***ϕ***_(**s** | *n, θ*) ≡ 0 and *ℐ*_**shape**_(*θ*) ≡ 0. In the heterochronous regime, Theorem 1 factors 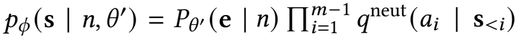, so ∇_***θ***_ log *p*_***ϕ***_(**s** | *n, θ*) = ∇_***θ***_ log *P*_***θ***_(*e* | *n*) and *ℐ*_**shape**_(*θ*) = *ℐ*_***e***_(*θ*), which still annihilates *T*_***θ***_*C* by (1).

For (3), det *ℐ*_**total**_(*θ*) = 0 while *ℐ*_**total**_(*θ*) + *P*(*θ*) ⪰ *P*(*θ*) ≻ 0 has strictly positive determinant, giving Ω(*θ*) = 0. If ker *ℐ*_**total**_(*θ*) = *T*_***θ***_*C* and (*ζ, ν*) is a local diffeomorphism whose constant-*ζ* fibers coincide locally with *C*, then the Jacobian block *J*_***ζ***_ := ∂*θ*/∂*ζ* has full column rank and satisfies col(*J*_***ζ***_) ∩ *T*_***θ***_*C* = {0}; consequently, for every nonzero *w* ∈ ℝ^**dim ζ**^, *J*_***ζ***_*w* ∉ ker *ℐ*_**total**_(*θ*), so *w*^⊤^*ℐ*_***ζζ***_(*θ*)*w* = (*J*_***ζ***_*w*)^⊤^ *ℐ*_**total**_(*θ*)(*J*_***ζ***_*w*) > 0, yielding *ℐ*_***ζζ***_(*θ*) ≻ 0 and Ω_***ζ***_(*θ*) > 0.

##### Proposition S5

**(Exact congruence curve for anagenetic semi-Markov viral birth–death–sampling)**. *Fix n ≥ 2, relative speeds r*_**0**_, *r*_**1**_ *> 0, Weibull shape k*_***w***_ *> 0, and an initial root-state distribution π*_**0**_ *on* {*0, 1*} *independent of the evolutionary parameters *θ* := (*R*_**0**_, *τ*, ρ, q*_**0**_) ∈ (*0, ∞*) × (*0, ∞*) × (*0, 1]* × (*0, ∞*). *Consider an origin-rooted heterochronous viral birth–death–sampling process starting from a single lineage at time t = 0 with initial state s*_**0**_ *∼ π*_**0**_ *and dwell age a*_**0**_ *= 0. In speed state s* ∈ {*0, 1*} *at dwell age a* ≥ *0, each lineage undergoes anagenetic transmission at rate λ*_***s***_ *:= R*_**0**_*γ*_**0**_*r*_***s***_ (*with both daughters inheriting* (*s, a*)), *serial sampling with removal at rate ψ*_***s***_ := *ργ*_**0**_*r*_***s***_, *and unsampled removal at rate μ*_***s***_ := (*1* − *ρ*)*γ*_**0**_*r*_***s***_, *where γ*_**0**_ := *1/*τ* and γ*_***s***_ := *ψ*_***s***_ *+ μ*_***s***_ *= γ*_**0**_*r*_***s***_. *Independently of birth–death–sampling events, each lineage switches from s to 1* − *s and resets a ↦ 0 according to a Weibull dwell time with conditional survival function* 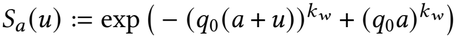 *for u ≥ 0* (*hazard* 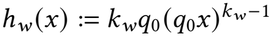 *for x > 0*). *When the process stops at the n-th sampled leaf and is conditioned on the positive-probability event of reaching n sampled tips, the unlabeled timetree density P*_***θ***_(*T* | *n*) *on T*_***n***_ *is invariant along the smooth one-dimensional curve* 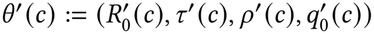 *defined for all c > 0 satisfying cρ ≤ χ*(*c*), *where χ*(*c*) *:= 1 +* (*c*^−1^ − *1*)*R*_**0**_ *≥ cρ > 0:*

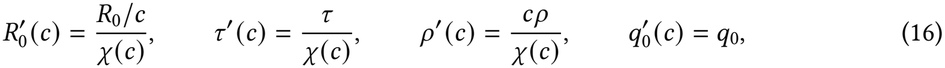

*with* (*r*_**0**_, *r*_**1**_, *k*_***w***_, *π*_**0**_) *held fixed*.

*Proof. Step 1* (*Curve admissibility, rate invariants, and well-posedness*). Because *R*_**0**_ > 0 and *ρ* ∈ (0, 1], the constraint *cρ* ≤ *χ*(*c*) for *c* > 0 is equivalent to 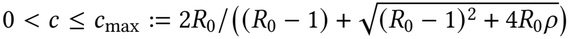 and implies *χ*(*c*) ≥ *cρ* > 0, so *θ′*(*c*) lies in the valid parameter domain with 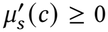 and strictly increasing *ρ′*(*c*) mapping (0, *c*_**max**_] onto (0, 1]. Setting 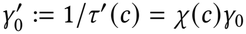 gives 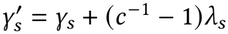, so every state *s* ∈ {0, 1} satisfies

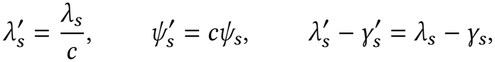

while *S*_***a***_ and *h*_***w***_ remain unchanged. Whenever *I*(*t*) ≥ 1 lineages are extant, the total birth–death–sampling rate 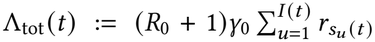 satisfies (*R*_0_ + 1)*γ*_0_ min(*r*_0_, *r*_1_) ≤ Λ_tot_(*t*) ≤ (*R*_0_ + 1)*γ*_0_ max(*r*_0_, *r*_1_)*I*(*t*), ruling out birth–death stalling and explosion almost surely, while i.i.d. Weibull dwell times are strictly positive almost surely (*S*_0_(0^+^) = 1 for every *k*_*w*_ > 0) and thus form a non-explosive renewal process on each lineage. Each birth–death–sampling event independently produces a transmission, sampled removal, or unsampled removal with state-independent probabilities (*R*_0_, *ρ*, 1 − *ρ*)/(*R*_0_ + 1), so the embedded jump chain of extant and sampled counts coincides with constant-rate birth–death–sampling. Hence 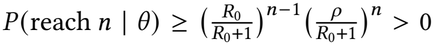, and all 2*n* − 1 reconstructed node times are strictly distinct almost surely.

*Step 2* (*Characteristic reduction and scaling of sampling probability V*_***s***_). Fix an unlabeled timetree *T* ∈ *T*_***n***_ with distinct node times 0 < *t*_**0**_ < *t*_**1**_ < ⋯ < *t*_***m***_ (*m* = 2*n* − 2, where *t*_***m***_ is the *n*-th sample time), and set Ω := {(*t, a*) ∈ ℝ^2^ : 0 ≤ *a* ≤ *t* ≤ *t*_***m***_}. For (*t, a*) ∈ Ω and *s* ∈ {0, 1}, let *V*_***s***_(*t, a*) ∈ [0, 1] be the probability that a lineage in state (*s, a*) at time *t* produces at least one sampled descendant in (*t, t*_***m***_], so *V*_***s***_(*t*_***m***_, *a*) = 0. Because speciation is strictly anagenetic and −d*S*_***a***_(*u*) = *h*_***w***_(*a* + *u*)*S*_***a***_(*u*) d*u* is integrable on (0, *t*_***m***_ − *t*] for every *k*_***w***_ > 0 (including *k*_***w***_ < 1), conditioning on the first event after time *t* gives the renewal equation (with Λ_***s***_ := *λ*_***s***_ + *γ*_***s***_):

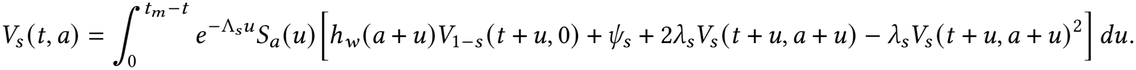

Evaluating at (*t* + *r, a* + *r*) ∈ Ω for *r* ∈ [0, *t*_*m*_ − *t*] and multiplying by 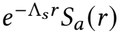 (using *S*_*a*_(*r*)*S*_*a*+*r*_(*w*) = *S*_*a*_(*r* + *w*)) expresses 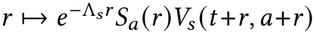 as an indefinite Lebesgue integral; since 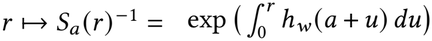 is also absolutely continuous on [0, *t*_*m*_ − *t*] for every *k*_*w*_ > 0, *r* ↦ *V*_*s*_(*t* + *r, a* + *r*) is absolutely continuous on [0, *t*_*m*_ − *t*] and satisfies for almost every *r* ∈ (0, *t*_*m*_ − *t*)

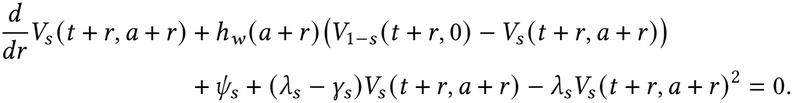

Multiplying by the integrating factor 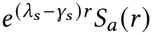 and integrating from *r* = 0 to *r* = *t*_***m***_ − *t* (using *V*_***s***_(*t*_***m***_, ·) = 0 and *S*_***a***_(0) = 1) gives the reduced integral equation

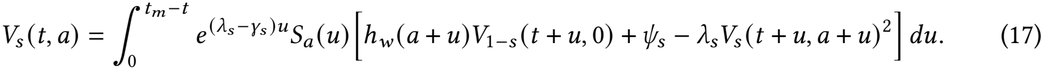

If *V* and *W* are any two bounded measurable solutions of (17) on Ω with |*V*_*s*_|, |*W*_*s*_| ≤ *M* that agree on [*t*_1_, *t*_*m*_], then for *t* ∈ [max(0, *t*_1_ − *δ*), *t*_1_] and *a* ∈ [0, *t*] the difference integral truncates to [0, *t*_1_ − *t*] ⊆ [0, *δ*] and yields 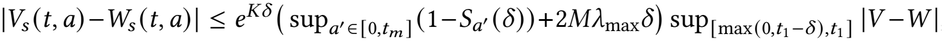, where *K* := max_*s*_ |*λ*_*s*_ − *γ*_*s*_| and *λ*_max_ := max_*s*_ *λ*_*s*_. Because 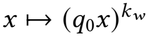 is uniformly continuous on [0, 2*t*_*m*_] for every *k*_*w*_ > 0, choosing *δ* > 0 small enough makes this contraction factor at most 1/2 independently of *t*_1_, forcing *V* = *W* on all of Ω in finitely many backward steps from *t*_1_ = *t*_*m*_. Multiplying (17) by *c* shows that 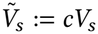 is a bounded measurable solution of (17) under *θ′*(*c*), so uniqueness gives 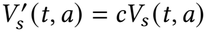 on Ω.

*Step 3* (*Edge likelihood D*_*e,s*_*: a priori bound and reduced linear Volterra equation*). Next, let *E*(*T*) be the 2*n* − 1 edges of *T*, including the root stem *e*_root_ on [0, *t*_0_) and each edge *e* = (*p*(*e*), *c*(*e*)) spanning [*t*_*p*(*e*)_, *t*_*c*(*e*)_). For each *e* ∈ *E*(*T*) with lower endpoint *v* := *c*(*e*), each (*t, a*) ∈ Ω_*e*_ := {(*t, a*) ∈ Ω : *t*_*p*(*e*)_ ≤ *t* < *t*_*v*_}, and *s* ∈ {0, 1}, let *D*_*e,s*_(*t, a*) be the density that a lineage in state (*s, a*) at time *t* generates the unlabeled reconstructed subtree of *T* below (*e, t*) with no other sampled descendants in (*t, t*_*m*_]. Because stopping at *t*_*m*_ leaves all unsampled extant lineages unconstrained after *t*_*m*_ (captured by 1 − *V*_*s*_(*t, a*) with *V*_*s*_(*t*_*m*_, *a*) = 0), every leaf edge *e* (including the *n*-th leaf at *t*_*m*_) satisfies 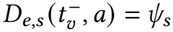. At every internal bifurcation *v* with child edges *e*_1_, *e*_2_, the two child subtrees have distinct event times, so both ordered daughter assignments yield the same unlabeled tree *T* and give 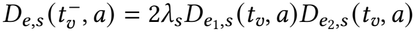. Conditioning on the first event along edge *e* before *t*_*v*_ (either no event, a speed switch, or a transmission whose unsampled daughter avoids sampling in (*t* + *u, t*_*m*_] with probability 1 − *V*_*s*_) yields

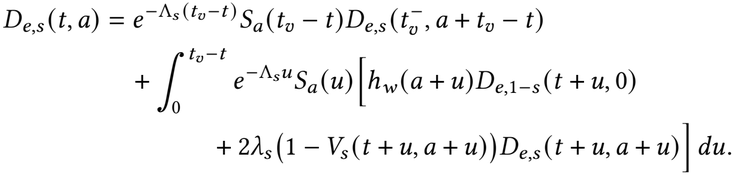

Whenever 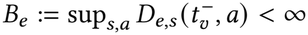, monotone iteration from 0 (counting switches and hidden transmissions along *e*) together with the telescoping identity 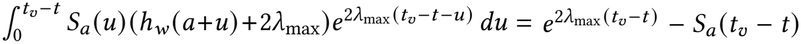 yields 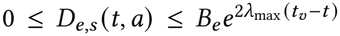 on Ω_*e*_. Post-order induction over *E*(*T*) therefore ensures that *D*_*e,s*_ is bounded on Ω_*e*_ for every edge *e* ∈ *E*(*T*). Applying the same characteristic reduction with integrating factor 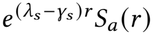 gives the linear integral equation

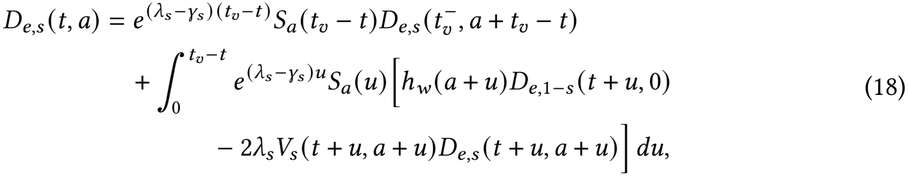

whose bounded measurable solution on Ω_*e*_ is unique by the same finite-step contraction (with 2*λ*_max_ replacing 2*Mλ*_max_).

*Step 4* (*Post-order scaling induction across E*(*T*)). Because *λ*_*s*_ − *γ*_*s*_, *S*_*a*_, *h*_*w*_, and 2*λ*_*s*_*V*_*s*_ are all invariant under *θ* ↦ *θ′*(*c*) 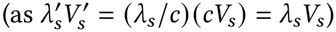, the linear propagation map 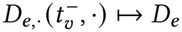 defined by (18) is identical under *θ* and *θ′*(*c*). By post-order induction on *e* ∈ *E*(*T*), every leaf boundary scales as 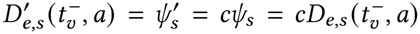 and every internal bifurcation scales as 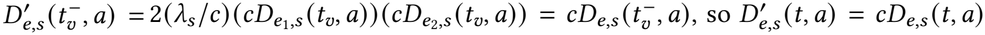 on Ω_*e*_ for every edge *e* ∈ *E*(*T*).

*Step 5 (Root evaluation, unit Jacobian, and conditioning cancellation*). Evaluating on the root stem at (0, 0) shows that the unconditioned unlabeled timetree density satisfies

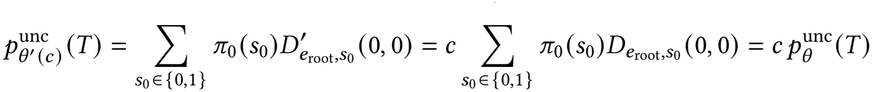

for every *T* ∈ *T*_*n*_. Because the stopped process produces a timetree in *T*_*n*_ (with unit Jacobian between node times (*t*_0_, …, *t*_*m*_) and waiting times Δ**t**) if and only if it reaches *n* sampled tips, integrating over *T*_*n*_ yields *P*(reach *n* | *θ′*(*c*)) = *c P*(reach *n* | *θ*) > 0. Dividing cancels the tree-independent factor *c* and gives 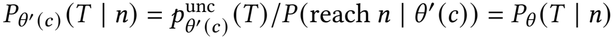 for every *T* ∈ *T*_*n*_.

The same proof extends verbatim to any finite set of positive lineage speeds *r*_*s*_ > 0 with arbitrary state-dependent nonnegative locally integrable dwell-time hazards 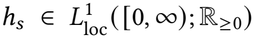 and any *θ*-independent initial distribution *π*_0_ and switching kernel.

#### Empirical verification of Propositions S1–S5 and finite-tree power

All empirical checks in Figures 2 and 5 were evaluated in full `float32` precision across the trained 5-member viral and macroevolutionary `TimetreeLM` ensembles, whereas Supplementary Figure S2 verifies the standalone architectural capacity bounds of Propositions S2 and S3 directly. For Proposition S2 (Supplementary Figure S2a), exact 2^8^-state enumeration with *K*_par_ = 8 open parents (*β* = 4.0) shows the optimal bilinear KL gap declining by about 0.105 nats per key dimension from 0.532 nats at *d*_key_ = 1 to 0.111 nats at *d*_key_ = 5, falling to 0.036 nats at *d*_key_ = 6, and dropping below 10^−6^ nats once *d*_key_ ≥ *K*_par_ − 1 = 7 (< 10^−8^ nats at *d*_key_ = 7). For Proposition S3 (Supplementary Figure S2b), because all Weibull(*ϕ*_*s*_) densities are affine rescalings of the standard Min-Gumbel distribution on the log-coalescent scale, the exact Gaussian-mixture KL drops to ≤ 7.6 × 10^−5^ nats per interval at our single-model width *K*_*m*_ = 8 and ≤ 1.7 × 10^−5^ nats at our 5-member ensemble width *K*_*m*_ = 40, while bimodal exponential mixtures reach 1.3 × 10^−4^ nats at *K*_*m*_ = 8.

For Proposition S5 (Figure 2b), we simulated the strictly likelihood-free Weibull-dwell semi-Markov viral BD model (*r* = (1, 6), *k*_*w*_ = 2.0, focal calendar-time switching rate *q*_**0**_ = 0.50, focal point *θ*_**0**_ = (*R*_0_ = 2.5, *τ* = 5.0, *ρ* = 0.25, *q*_0_ = 0.50)) using dimensionless conditioning 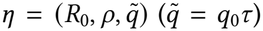 at unit timescale *τ* = 1 (Supplementary Table S6). Two-layer simulator verification confirms exact ODE invariance along (16) at *k*_*w*_ = 1.0 (max spread 2.07 × 10^−12^ across *ρ′* ∈ [0.05, 0.65]; parity vs. Stadler BD at *r* = (1, 1) to 4.66 × 10^−12^) and exact Monte Carlo invariance at *k*_*w*_ = 2.0 (14/14 two-sample Kolmogorov–Smirnov tests passing with *p* ∈ [0.13, 0.99] across 10,000 100-tip trees per point at *ρ′* ∈ {0.12, 0.25, 0.50}), while an independent 2D Stieltjes–Volterra solver for (17)–(18) verifies 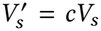 and 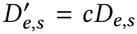 to < 10^−10^ relative error across *k*_*w*_ ∈ {0.5, 1.0, 2.0} and matches Monte Carlo simulations of the continuous-time semi-Markov process for both *k*_*w*_ = 0.5 and *k*_*w*_ = 2.0. Ranked tree shapes are strongly non-neutral: on 50 Weibull versus 50 constant-rate BD trees (*n* = 300), the trained 5-member shape ensemble yields mean log(*P*_Weibull,shape_/*P*_BD,shape_) = +13.29 ± 6.30 nats on Weibull trees (−12.27 ± 3.28 on BD trees; shape-only ROC AUC = 1.0000). Evaluated in `float32` (*n* = 300, 50 trees for Fisher and 1D scans, 20 trees for the 21 × 21 profile grid), the trained 5-member ensemble varies by only 0.207 nats mean |Δ log *L*| along *C* (*ρ′* ∈ [0.05, 0.65]; 0.136 nats shape-only) versus 36.78 nats transversely in *R*_0_ ∈ [1.5, 4.0] (178× contrast) and 6.59 nats in *q*_0_ ∈ [0.20, 1.00]. At fixed *q*_0_ = 0.50, the 3 × 3 standardized Fisher spectrum [0.49, 401.6, 6488.3] (817× gap; Ω = 0.195 unknown *ρ* vs. 0.960 known *ρ*) aligns with the exact tangent to *C* within 0.57° (0.17° raw), the 2 × 2 profile Fisher matrix (*τ* profiled) aligns within 0.74° with 502× steeper transverse curvature (*λ*_min_ = 0.83, *λ*_max_ = 414.0), the clock-free shape marginal alone aligns within 0.68° (1,504× gap), and the full 4 × 4 Fisher matrix in (*R*_0_, *τ, ρ, q*_0_) confirms that *q*_0_ is cleanly identifiable ([0.43, 92.9, 409.4, 6608.7], 216× gap, 1.53° to the 4D tangent with *dq*_0_ = 0; shape Fisher shares 11.1% for *R*_0_, 4.7% for *τ*, 20.4% for *ρ*, and 57.8% for *q*_0_).

As a closed-form analytical control for Proposition S4, we also evaluated the trained constant-rate viral BD ensemble at *θ*_0_ = (*R*_0_ = 2.5, *τ* = 5.0, *ρ* = 0.25) (*n* = 300, 50 trees) along the 1D constant-rate congruence curve *ρ′* ∈ [0.05, 0.65] preserving *r* = (*R*_0_ − 1)/*τ* and *λψ* = *R*_0_*ρ*/*τ*^2^ [42, 45]. Along this curve, Stadler’s exact log-likelihood varies by ≤ 2.1 × 10^−12^ nats and trained `TimetreeLM` varies by only 0.130 nats timed (0.057 nats shape-only), compared to 39.29 nats transversely (44.79 exact, a 302× contrast). On a 21 × 21 physical (*ρ, R*_0_) grid profiling out *τ* (20 trees), the neural profile log-likelihood tracks exact Stadler BD across the high-density ridge (Δ log *L* > −10 nats) with Pearson *r* = 0.996 and MAE 0.43 nats. The neural 3 × 3 standardized Fisher spectrum exhibits a 3,680× spectral gap (*λ*_2_/*λ*_1_) and 46,900× condition number (*λ*_3_/*λ*_1_; eigenvalues [0.12, 434.6, 5536.7] vs. exact [0, 686.2, 5687.8]), with its minimum eigenvector aligning with the analytical congruence tangent to |cos ∠| = 0.99999 in raw coordinates (0.2°; 0.99998 standardized) and to |cos ∠| = 0.99997 (0.5°) in the unit-box 2 × 2 profile Fisher matrix (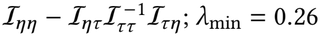, *λ*_max_ = 436, curvature ratio 1,700×).

For Neyman–Pearson efficiency (Figure 2a), testing *H*_0_ : *R*_0_ = 2.0 against *H*_1_ : *R*_0_ = 2.0(1 + *η*) across *η* ∈ {0.05, 0.10, 0.15, 0.25} (known *ρ* = 0.25, *τ* = 4.0, 150 trees per hypothesis) and *n* ∈ {100, 200, 350, 500}, the trained BD ensemble matches exact analytical Stadler likelihood-ratio test AUC within 0.007 in every cell (and calibrated 5%-FPR power within 4.0 percentage points across all 16 cells), even at the unseen tip count *n* = 100 below its [200, 500] training range, with per-tree likelihood-ratio correlation *r* = 0.989–0.999. For finite-tree power across intractable models (Figure 5a; 60 trees/cell macroevolution, 50 trees/cell viral), calibrated 5% power against CRBD reaches 68% at *n* = 50 (73% shape-only), 95% at *n* = 100 (97% shape-only), and 100% by *n* = 200 for ClaDS(*σ* = 0.45, *α* = 0.85, *ε* = 0.20); 68% at *n* = 100, 93% at *n* = 200, and 100% at *n* = 500 for ClaDS(*σ* = 0.30); and 95% at *n* = 50 and 100% by *n* = 200 for ADS(*ϕ*_*s*_ = 0.65). Two-way discrimination between ClaDS(*σ* = 0.45) and ADS(*ϕ*_*s*_ = 0.65) rises from 80.8% at *n* = 50 (80.0% shape-only) and 91.7% at *n* = 100 to 100.0% at *n* ≥ 200. Under misspecification (ClaDS trees at *n* = 200 scored only under homogeneous CRBD vs. DD), DD falsely beats CRBD at BF > 10 on 3.3% of trees while a homogeneous Colless 95% posterior predictive check flags 96.7%, and adding ClaDS beats the best homogeneous model at BF > 10 on 100% of trees. In viral phylodynamics (known *ρ* = 0.25), BDEI (*γ*/*ε*_inc_ ≥ 0.5) reaches 100% calibrated 5% power against BD by *n* = 200, while BDSS(*X*_SS_ = 3.5) reaches 74% at *n* = 200, 92% at *n* = 350, and 86% at *n* = 500 (reflecting finite-sample variance across 50 test trees) and reaches 100% for *X*_SS_ ≥ 5.0.

Finally, across all six regimes in Figure 5b, Parag et al.’s local Information Ratio Ω(*θ*) spans unknown-*ρ* viral BD 3D (Ω = 0.10, exact 0.00), known-*ρ* BD 2D (Ω = 0.96, exact 0.97), viral BDEI 3D (Ω = 0.97–0.99 across *n* = 200–500), viral BDSS 4D (plateauing at Ω = 0.49–0.56 despite diagonal conditional per-parameter Ω = 0.77–1.00 at *n* = 500 because *X*_SS_ and *f*_SS_ trade off along a soft joint ridge), macroevolutionary ADS 2D (*τ* profiled out under complete sampling *ρ* = 1, 100 trees/size: Ω : 0.32 → 0.70, with 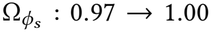 and Ω_*ε*_ : 0.34 → 0.71), and macroevolutionary ClaDS 3D (*τ* profiled, *ρ* = 1: Ω : 0.35 → 0.61, with Ω_*σ*_ : 0.92 → 1.00, Ω_*α*_ : 0.96 → 1.00, and Ω_*ε*_ : 0.49 → 0.77).

**Figure S2.**
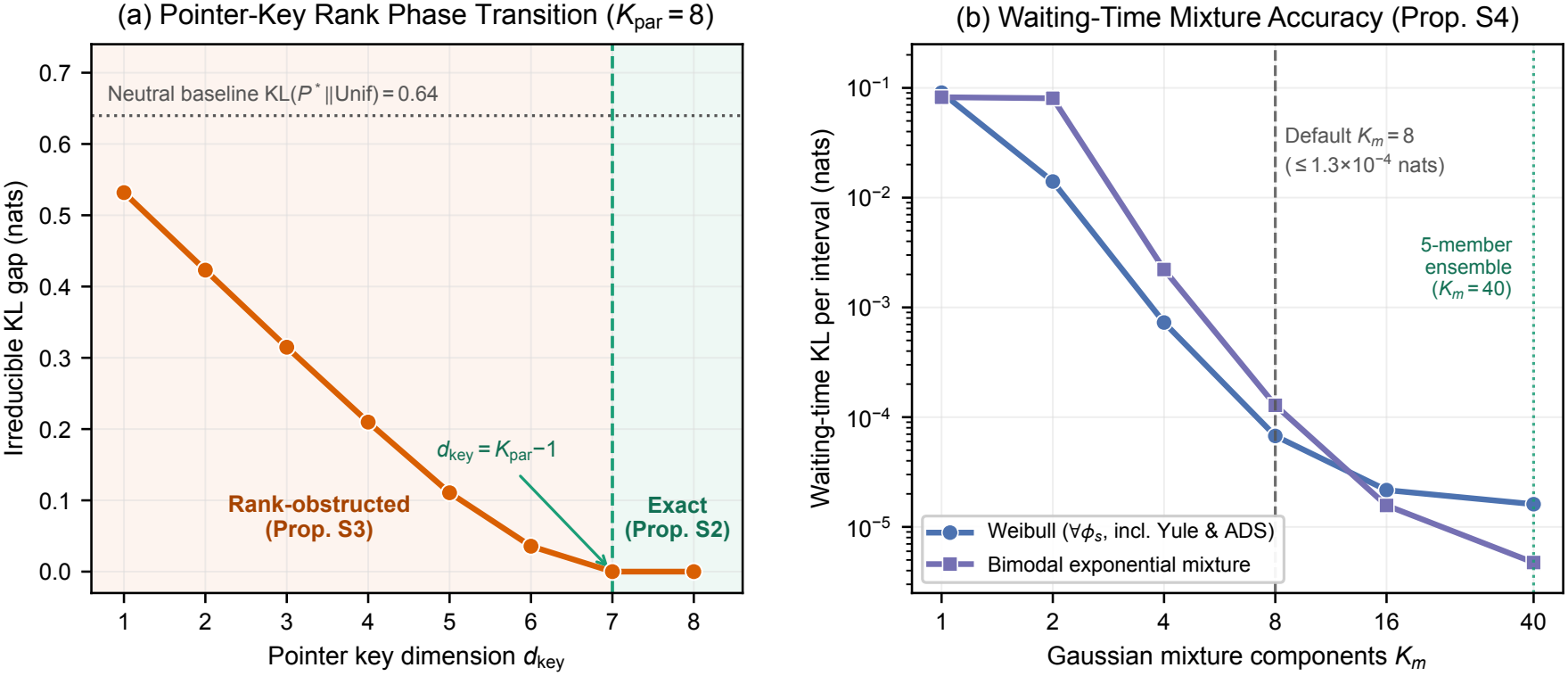
Architectural capacity limits of TimetreeLM verified against Propositions S1–S3. (a) Pointer-key rank phase transition on an exact 2^8^-state retroactive-subtree construction with *K*_par_ = 8 open parents (*β* = 4.0; Propositions S1 and S2): the irreducible KL gap decreases by ≈ 0.105 nats per key dimension and drops below 10^−6^ nats once *d*_key_ ≥ *K*_par_ − 1 = 7 (< 10^−8^ nats at *d*_key_ = 7). (b) Waiting-time Gaussian-mixture KL divergence per interval versus component count *K*_*m*_ on the log-coalescent scale (Proposition S3): all Weibull(*ϕ*_***s***_) laws (including Yule and non-Markovian ADS) reach ≤ 7.6 × 10^−5^ nats at our default single-model width *K*_*m*_ = 8 (≤ 1.7 × 10^−5^ nats for a 5-member ensemble, *K*_*m*_ = 40), while bimodal exponential mixtures reach 1.3 × 10^−4^ nats at *K*_*m*_ = 8.

## S3. Numerical precision, posterior integration, and architecture diagnostics

Because TimetreeLM evaluates exact tree-space log-likelihoods across *O*(*n*) sequential steps, three numerical precautions are essential when deploying trained checkpoints for Bayesian parameter estimation, Bayes factors, or multi-tree evidence pooling. First, evaluate trained checkpoints in `float32` *rather than* `bfloat16:` although `bfloat16` mixed precision accelerates training without degrading held-out NLL, `bfloat16` evaluation shifts the marginal log-evidence of the 674-tip eucalypt tree by approximately 2 nats for CRBD and ADS relative to `float32`. Unlike sequence generation in standard language models, Bayesian evidence sums and model comparisons require exact log-likelihoods: when summing across *K* pooled trees, independent evaluation noise grows as 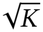 while any systematic quantization bias accumulates linearly with *K*, distorting marginal evidences and narrowing credible intervals. Second, *match quadrature resolution to the O*((*Kn*)^−1/2^) *posterior width*: because timescale and shape posteriors sharpen rapidly with leaf count *n* and pooled tree count *K*, fixed coarse timescale grids or static prior-box quasi-Monte Carlo grids can miss the likelihood peak and collapse effective sample size toward 1 (in our viral *K* = 20 pooling benchmark, replacing `bfloat16` and a fixed 16-node linear *τ* grid with `float32` group-adaptive log*τ* quadrature and QMC defensive Student-*t*_5_ refinement lifted untempered 90% CI coverage from 10%–50% to 75%–95% and cut parameter error roughly in half). Practitioners should therefore use adaptive log*τ* bracketing combined with posterior-focused box refinement (or heavy-tailed adaptive importance sampling), and report effective sample size and stability of log 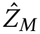 across refinement stages. Third, *cross-check timed inferences against the clock-free ranked-shape marginal*: empirical phylogenies frequently contain rounded sampling dates or resolved simultaneous-split polytomies (such as clamped zero-length intervals in eucalypts or the 18 near-zero ∼ 10^−9^ yr rounded-date ties in the Zurich HIV-1 tree, which flip the timed BDSS-versus-BDEI log-Bayes factor from +19.36 to −24.49 while leaving the clock-free ranked-shape Bayes factor essentially invariant at +21.04 vs. +21.08 over BDEI and +3.55 vs. +3.61 over BD).

### Quadrature grids, verification ledger, and empirical sensitivity checks

In viral phylodynamics, simulation-benchmark shape-only posteriors (Track A) evaluate 128, 256, and 512 scrambled Sobol points for BD, BDEI, and BDSS, whereas empirical Zurich HIV-1 shape-only inference uses the three-stage `float32` grid below. For unlabeled viral timetrees (single trees, *K* ∈ {1, 5, 20} pooled groups, and Zurich HIV-1), each dimensionless point η_*r*_ first scans log*τ* (24 coarse nodes in Stage 1; 16 zoomed nodes in Stages 2–3) on the group-summed timing log-likelihood plus exact uniform-in-*τ* prior log-Jacobian log*τ*− log (*τ*_hi_ − *τ*_lo_) to bracket the window within 20 nats of the peak, then integrates that window by Gauss–Legendre quadrature (12 nodes in Stages 1–2; 16 nodes in Stage 3 with natural cubic-spline upsampling on the canonical Legendre grid for continuous *τ* quantiles). Across the three η refinement stages, we use (64, 64, 384) Sobol points for BD, (128, 128, 512) for BDEI, and (256, 256, 640) for BDSS on single trees (*K* = 1 and Zurich HIV-1), and (96, 96, 384), (192, 192, 512), and (384, 256, 768) on *K* ∈{5, 20} pooled groups. Stages 1 and 2 place scrambled Sobol points uniformly on the full prior box and on the active box enclosing points within 15 nats of the peak, respectively, whereas Stage 3 draws a scrambled-Sobol QMC defensive mixture (75% truncated multivariate Student-*t*_5_ formed by mapping 2^16^ scrambled Sobol points in 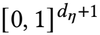 through inverse normal and 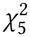 CDFs using the Stage 2 posterior mean and regularized covariance, plus 25% uniform Sobol on the active box). Against an exact 400 × 2,000 Stadler BD reference grid across all 20 BD groups at *K* ∈ {1, 5, 20}, this integrator achieves |Δ log *Z*| ≤ 0.017 nats, 5% and 95% quantiles within 5% of reference interval width, and ESS ≥ 265 in every cell (whereas a fixed 16-node linear *τ* grid incurs up to 10.0 nats of error at *K* = 20); two-seed checks on BDEI and BDSS confirm |Δ log *Z*| ≤ 0.090 nats across *K* ∈ {1, 5, 20 }( ≤ 0.028 nats for 17 /18 cells). On the empirical Zurich HIV-1 tree, full timed BDSS posterior medians and 95% CIs are *R*_0_ = 1.56 [1.30, 1.89] (BEAST2 1.41 [1.14, 1.72] ), 1/ γ = 9.62 [7.74, 12.27] yr (9.4 [7.6, 11.7] yr), *f*_SS_ = 0.094 [0.052, 0.183] (0.106 [0.05, 0.17] ), and *X*_SS_ = 7.10 [4.88, 9.58] (vs. unconstrained BEAST2 14.5 [8.0, 26.1] ); decisive BDSS support persists when restricting the prior to the training cap 1/γ ∈ [1, 10] yr (log BF = +19.43 over BD, +18.89 over BDEI) and across sampling fractions *ρ* ∈ {0.20, 0.30} (log BF ≥+16.63).

In macroevolution, simulated trees use 32, 64, 96, 192, and 128 dimensionless Sobol points for CRBD, DD, Protracted, ClaDS, and ADS crossed with 20-point Gauss–Legendre quadrature over the full log*τ* prior range. On empirical clades, each Sobol point first scores 24 evenly spaced log*τ* values, places Gauss–Legendre nodes (20 for birds, 24 for the three focal clades of [33]) on the interval within 20 nats of the peak, and weights the sum by the fraction of the prior range covered; on a Yule likelihood this rule stays within 10^−3^ nats of exact integration at *n* = 40 and *n* = 500 (versus *>* 0.5 nats error for a fixed 24-node rule at *n* = 500). For the three focal clades and the 42 Jetz bird clades (per-clade and pooled; the 42 bird trees contain only 2/5,153 waiting times ≤ 10^−8^), each posterior is refined in `float32` across three Sobol grids (4,096 points over the full prior box [1,024 for 1D DD], then 1,024 and 4,096 points on boxes enclosing all previous points within 15 nats of the peak, adding the log volume ratio to 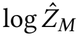). Across every per-clade and focal-clade target, third-grid 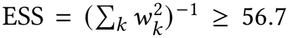 and 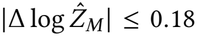 nats relative to the second grid; pooled bird ClaDS posteriors attain ESS = 30 (timed) and 14 (shape-only) with stage shifts of 0.35 and 0.74 nats. Across the 42 bird clades, per-clade shape-only σ correlates with published ClaDS2 MCMC MAPs at r = 0.426; two clades have published MAPs above our σ ≤ 0.90 prior box, and on the remaining 40 interior clades MAP-to-MAP comparison yields slopes of 0.95 for σ and 0.91 for α. For the three focal clades of Gutiérrez de la Peña et al. [33], clock-free ADS beats homogeneous models by +10.4 to +404.8 nats, while ClaDS beats ADS by +3.2, +35.8, and +142.6 nats in clock-free shape on cetaceans, conifers, and eucalypts (and +1.5 and +66.8 nats timed on cetaceans and conifers). Across the 42 pooled bird clades, ADS improves over CRBD by +138.0 nats timed and +93.7 shape-only (pooled *ϕ*_*s*_ = 0.805 [0.786, 0.823]), while timed ClaDS beats DD by +232.5, Protracted by +254.0, ADS by +282.8, and CRBD by +420.8 nats; pooled ClaDS posteriors are σ = 0.68 [0.65, 0.72] and *α* = 0.58 [0.56, 0.60] timed (median per-clade MCMC MAP σ = 0.533, *α* = 0.667) and σ = 0.29 [0.21, 0.38], *α* = 0.96 [0.90, 1.01] from clock-free shapes alone.

### Token-feature, neutral-baseline, and relative-bias diagnostics

To test which architectural components matter across regimes, we ablated the three derived token shortcuts, the relative-bias head *b*_rel_, and the neutral log *D*_i−1,j_ / ballot zero-initialization (single-seed models evaluated in `float32`; Supplementary Table S2, with scripts and summaries archived in the `TimetreeLM-experiments` repository). No single variant wins every column, and most sub-nat shifts across these single-seed runs are small relative to the 30–160 nats of non-neutral signal in the larger benchmarks. Even the minimal 4-feature core (*e*_i_, *a*_i_/*m, i*/*m*, log n) captures 95–100% of the non-neutral topological signal across domains and attains the lowest NLL on short (*n* ≤ 50) Jaffe BCR trees (8.521 vs. 8.563 nats/tree). Only two ablations produce a substantial drop in likelihood quality: omitting depth(i)/log_2_ *n* on deep imbalanced ClaDS trees (+2.74 nats/tree vs. Minimal-4 +depth, consistent with pointer-chasing limits in shallow 3–4 layer transformers) and omitting *b*_rel_ on BDEI (+14.14 nats/tree, losing 9.0% of all non-neutral signal, alongside +1.13 nats/tree on ClaDS). The other two shortcuts, *N*_i_/*n* and (*i* − *a*_i_)/*m*, shift NLL by at most 0.35 nats across benchmarks, and removing *b*_rel_ produces only small shifts on ADS (+0.17 nats test), BDSS (+0.17 nats), and Jaffe BCR (+0.044 nats), where smooth lag trends or subtree histories are easily represented by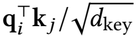. Removing the neutral log *D*_i−1,j_ and ballot zero-initialization stays competitive on ClaDS (−0.29 nats) while slightly worsening heterochronous Jaffe BCR (+0.057 nats) and BDSS (+0.49 nats); however, it keeps the exact same network complexity while giving up exact neutral initialization (Corollary 1) and direct interpretability of the neutral residual. Across benchmarks, Full-7 is the one configuration that retains exact neutral initialization without suffering a large drop on any regime.

Inspecting the learned *b*_rel_ ((*i*− *j*) / *m*, *D*_*i*−1,*j*_) curves across the trained 5-member ensembles explains why removing this 0.3%-parameter head hits BDEI hardest while remaining modest on ADS and ClaDS (Supplementary Figure S3). After removing the additive per-seed softmax gauge constant, all five ensemble seeds agree tightly (SD ≤ 0.010 across the plotted ADS, ClaDS, and constant-rate BD regimes, and ≤ 0.012 across all tested ClaDS regimes, while neutral BD stays at 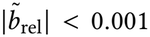). The learned *D*_*i*−1,*j*_ = 2 versus *D*_*i*−1,*j*_ = 1 contrast separates BDEI’s sharp short-lag incubation cliff and recovery from the smoother, opposite slot-count signatures of asymmetric budding in ADS (*D* = 2 *> D* = 1) and heritable clade rates in ClaDS (*D* = 1 *> D* = 2).

**Figure S3.**
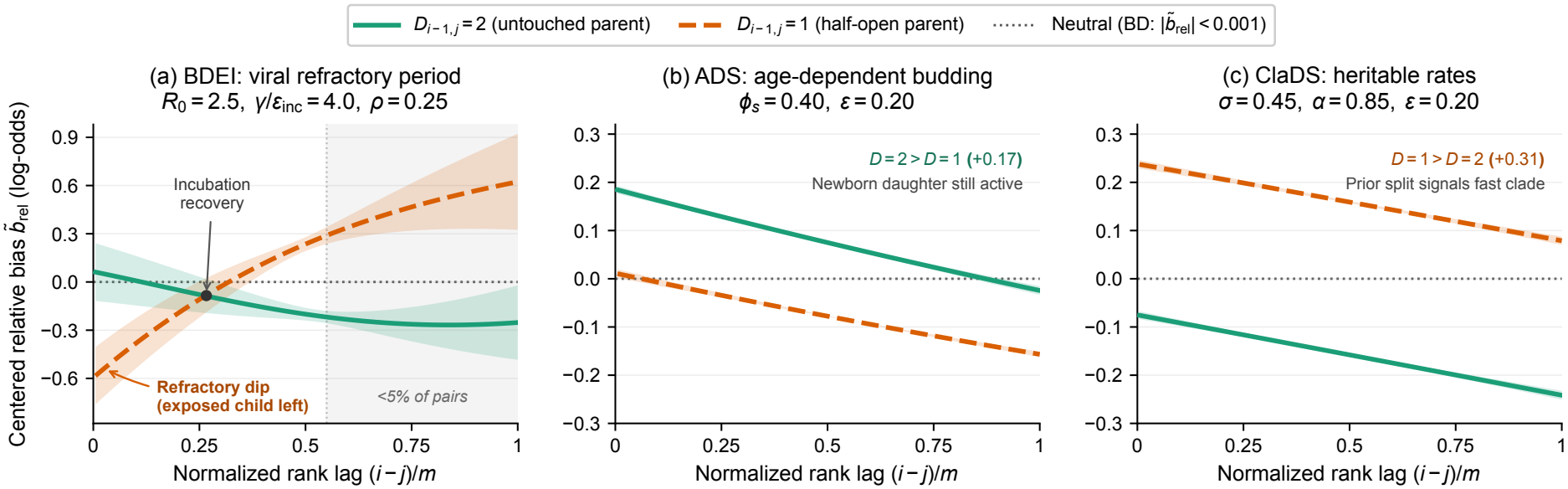
Learned relative-bias curves 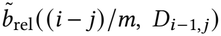 recover distinct phylogenetic conditioning mechanisms across untouched (*D* = 2) and half-open (*D* = 1) parents. In (2), the neutral term log *D*_*i*−1,*j*_ already gives an untouched parent (*D*_*i*−1,*j*_ = 2, two open lineages) twice the baseline probability of a half-open parent (*D*_*i*−1,*j*_ = 1, one open lineage remaining after its sister has already branched or been sampled). Differences between the *D* = 2 (solid green) and *D* = 1 (dashed orange) curves therefore measure how the *per-lineage* hazard shifts depending on whether the parent’s other daughter has already acted, across normalized rank lag (*i* – *j*)/ *m* since node *j* arose. Because adding any constant independent of (*j, D*) cancels in the softmax over active parents, we subtract each ensemble member’s mean over (0, 1] × {1, 2} before plotting the mean and ±1 SD across the 5-member ranked-shape ensemble; constant-rate neutral BD stays flat at 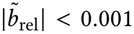 (dotted zero line). (a) **Viral BDEI (***R*_0_ = 2.5, γ / *ε*_inc_ = 4.0, *ρ* = 0.25**): incubation-period refractory dip and recovery**. Every transmission at node *j* produces two asymmetric daughters: the already-infectious donor (which can transmit or be sampled immediately) and the newly exposed recipient (which enters an incubating state and cannot act until progressing to infectiousness at rate *ε*_inc_). At small lag, an untouched parent (*D* = 2) still carries its fast-acting infectious donor, whereas a half-open parent (*D* = 1) almost certainly had that donor act first, leaving the non-transmitting exposed recipient as its sole open lineage and depressing *D* = 1 by −0.65 below *D* = 2. Past the incubation timescale ((*i* − *j*)/*m* ≈0.26), the exposed recipient becomes infectious and *D* = 1 recovers its full hazard, crossing above *D* = 2 (whose long silence increasingly selects for lineages stalled in the exposed state, e.g., after an unobserved transmission and donor removal). Gray shading marks sparse lags *>* 0.55 (*<* 5% of active pairs), where ensemble seeds vary in how they split the tail slope between *b*_rel_ and 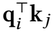 . (b) **Asymmetric age-dependent speciation (ADS**, *ϕ*_*s*_ *= 0*.*40, ε* = 0.20**): age-dependent budding (***D* = 2 *> D* = 1). Under decreasing Weibull speciation hazard (*ϕ*_*s*_ *< 1) wi*th asymmetric budding, each split resets the newborn daughter’s age to zero (high hazard) while the mother retains her accumulated age (lower hazard). Both curves decline with lag as lineages age, and untouched parents (*D* = 2) stay +0.13 to +0.17 above half-open parents (*D* = 1) across all lags because they still carry their fast-speciating newborn daughter, whereas a half-open parent most likely already had that newborn daughter split first, leaving the older, slower mother. (c) **Heritable-rate diversification (ClaDS**, *σ = 0*.*45, *α* = 0*.*85, ε* = 0.20**): Bayesian clade-rate updating (***D* = 1 *> D* = 2). Here both daughters inherit correlated speciation rates symmetrically from parent *j* . Both curves again decline with lag as lineages that remain unbranched across many ranks are selected for lower rates, yet on the same vertical scale as (b) the *D* ordering reverses completely: half-open parents (*D* = 1) sit +0.31 above untouched parents (*D* = 2) everywhere because an observed first split provides Bayesian evidence of a fast-speciating clade, raising the expected rate of its remaining sister lineage.

**Table S2.**
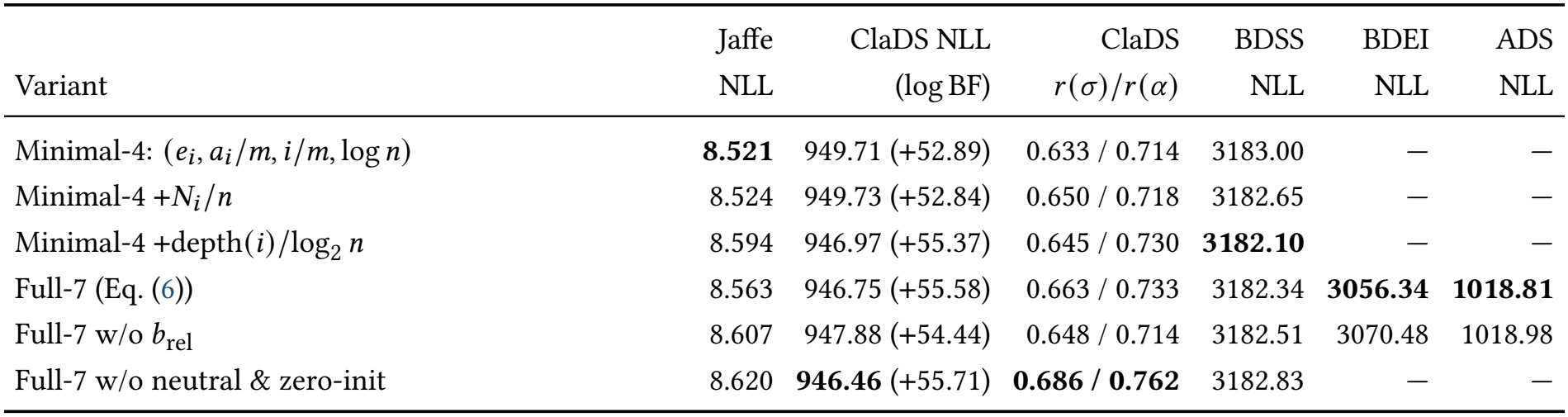
Ablation of event-token features, relative-bias head *b*_rel_, and neutral-baseline zero-initialization across application domains. All models are single-seed ranked-shape networks evaluated in `float32` (lower NLL in nats/tree is better; exact neutral baselines: 9.853 on Jaffe BCR, 1003.61 on ClaDS, 3328.24 on BDSS, 3213.77 on BDEI, 1049.89 on ADS). Jaffe BCR: empirical heterochronous trees (*n* ∈ [3, 50], 22,168 train / 5,542 test, *d*_*model*_ *=* 64, 3 layers, 60 epochs). ClaDS and ADS: isochronous macroevolutionary trees (*n* ∈ [50, 700], 6,000 train / 500 val / 100 ClaDS or 200 ADS test, *d*_*model*_ *=* 128, 4 layers, 14 epochs; ClaDS mean log BF vs. Yule and Pearson *r* via 192-point Sobol shape posteriors). BDSS and BDEI: heterochronous viral trees (*n* ∈ [200, 500], 6,000 train / 500 val, *d*_*model*_ *=* 128, 4 layers, 12 epochs); dashes indicate variants not run on BDEI and ADS.

|  | Jaffe | ClaDS NLL | ClaDS | BDSS | BDEI | ADS |
| Variant | NLL | (log BF) | *r*(*σ*)/*r*(*α*) | NLL | NLL | NLL |
|---|---|---|---|---|---|---|
| Minimal-4: (*e<sub>i</sub>*, *a<sub>i</sub>*/*m*, *i*/*m*, log *n*) | **8.521** | 949.71 (+52.89) | 0.633 / 0.714 | 3183.00 | — | — |
| Minimal-4 +*N<sub>i</sub>*/*n* | 8.524 | 949.73 (+52.84) | 0.650 / 0.718 | 3182.65 | — | — |
| Minimal-4 +depth(*i*)/log<sub>2</sub> *n* | 8.594 | 946.97 (+55.37) | 0.645 / 0.730 | **3182.10** | — | — |
| Full-7 (Eq. (6)) | 8.563 | 946.75 (+55.58) | 0.663 / 0.733 | 3182.34 | **3056.34** | **1018.81** |
| Full-7 w/o *b*<sub>rel</sub> | 8.607 | 947.88 (+54.44) | 0.648 / 0.714 | 3182.51 | 3070.48 | 1018.98 |
| Full-7 w/o neutral & zero-init | 8.620 | **946.46** (+55.71) | **0.686 / 0.762** | 3182.83 | — | — |

## S4. Supplementary benchmark tables and experimental protocols

**Table S3.** Multi-tree viral phylodynamics pooling across *K* ∈ {1, 5, 20} replicate outbreaks (20 groups per model, 1,200 trees total). Parameter rows report mean relative error (MRE, lower is better) for timed `TimetreeLM` (TTLM, exact summed log-likelihoods in `float32` with untempered 90% CI coverage in parentheses) versus averaged PhyloDeep CNN-CBLV (CNN) and FFNN-SS (FFNN) estimates. TTLM achieves the lowest MRE on all 10 / 10 targets at both *K* = 5 and *K* = 20 while maintaining mean untempered 90% CI coverage of 87.0% at *K* = 20.

|  | *K* = 1 tree |  |  | *K* = 5 pooled trees |  |  | *K* = 20 pooled trees |  |  |
| Target | TTLM (CI90) | CNN | FFNN | TTLM (CI90) | CNN | FFNN | TTLM (CI90) | CNN | FFNN |
|---|---|---|---|---|---|---|---|---|---|
| 3-way accuracy (%) | **98.3** | 86.7 | 95.0 | **100.0** | **100.0** | 98.3 | **100.0** | **100.0** | **100.0** |
| BD *R*<sub>0</sub> | **0.084** (90%) | 0.099 | 0.096 | **0.040** (90%) | 0.046 | 0.047 | **0.015** (90%) | 0.028 | 0.027 |
| BD 1/*γ* | **0.072** (85%) | 0.083 | 0.081 | **0.030** (95%) | 0.038 | 0.039 | **0.012** (95%) | 0.020 | 0.021 |
| BDEI *R*<sub>0</sub> | 0.055 (100%) | 0.064 | **0.046** | **0.038** (90%) | 0.049 | 0.045 | **0.022** (85%) | 0.028 | 0.026 |
| BDEI 1/*γ* | **0.064** (85%) | 0.082 | 0.087 | **0.027** (85%) | 0.045 | 0.042 | **0.019** (95%) | 0.038 | 0.036 |
| BDEI *γ*/*ε*<sub>inc</sub> | **0.093** (95%) | 0.136 | 0.128 | **0.045** (95%) | 0.104 | 0.082 | **0.031** (85%) | 0.070 | 0.064 |
| BDEI 1/*ε*<sub>inc</sub> | **0.065** (95%) | 0.103 | 0.081 | **0.041** (95%) | 0.064 | 0.051 | **0.023** (85%) | 0.044 | 0.042 |
| BDSS *R*<sub>0</sub> | **0.096** (85%) | 0.109 | 0.105 | **0.047** (85%) | 0.052 | 0.051 | **0.027** (75%) | 0.041 | 0.042 |
| BDSS 1/*γ* | **0.076** (90%) | 0.088 | 0.085 | **0.047** (80%) | 0.054 | 0.050 | **0.027** (80%) | 0.044 | 0.041 |
| BDSS *X*<sub>SS</sub> | **0.088** (95%) | 0.121 | 0.114 | **0.055** (95%) | 0.107 | 0.083 | **0.040** (85%) | 0.104 | 0.086 |
| BDSS *f*<sub>SS</sub> | 0.288 (85%) | 0.321 | **0.270** | **0.129** (95%) | 0.196 | 0.178 | **0.104** (95%) | 0.193 | 0.183 |

**Table S4.** Macroevolutionary simulation benchmark across five diversification models (1,000 held-out test trees). Zero-signal control: a trained CRBD ranked-shape network differs from the exact analytical Yule law by 0.0001 nats/tree on 50 held-out CRBD trees.

| Evaluation benchmark | Timed TimetreeLM | Clock-free shape only | Notes / per-class breakdown |
|---|---|---|---|
| *Model selection accuracy (*200 *held-out test trees per model, n* ∈ [50, 700]*)* |  |  |  |
| 4-way (CRBD/DD/Protr./ClaDS) | 84.6% | — | 80.5 / 73.0 / 96.5 / 88.5% |
| 5-way (+ non-Markovian ADS) | 80.8% | — | 75.0 / 72.0 / 97.0 / 87.5 / 72.5% |
| 2-way ClaDS vs. ADS (400 trees) | 95.3% | 89.5% | 5-way matrix: 0/200 ADS as ClaDS, 4/200 ClaDS as ADS |
| *Parameter recovery (Pearson r, RMSE, and shape-only* 90% *CI coverage)* |  |  |  |
| ClaDS dispersion *σ* | *r* = 0.809 (RMSE 0.148) | *r* = 0.726 (CI90 88%) | 94.4% Fisher info in shape |
| ClaDS trend *α* | *r* = 0.854 (RMSE 0.118) | *r* = 0.843 (CI90 88%) | 70.4% Fisher info in shape |
| ClaDS turnover *ε* | *r* = 0.574 | *r* = 0.415 (CI90 90%) | Extinction-limited at small *n* |
| ADS Weibull shape *ϕ<sub>s</sub>* | *r* = 0.974 (RMSE 0.074) | *r* = 0.973 (RMSE 0.075, 87%) | 49.4% Fisher info in shape |
| ADS turnover *ε* | *r* = 0.610 (RMSE 0.170) | *r* = 0.094 | 42.9% Fisher info in shape |
| *Quadratic fossil-dating clock warp (t* ↦ *t*<sup>2.0</sup>*)* |  |  |  |
| ClaDS *σ* recovery (*r*) | 0.795 → 0.505 | 0.699 (invariant) | Identical shape log-evidences |
| ADS *ϕ<sub>s</sub>* recovery (RMSE / *r*) | RMSE 0.066 → 0.111 | *r* = 0.981 (invariant) | Identical shape log-evidences |

**Table S5.** Empirical macroevolutionary evidence for ClaDS over homogeneous models and Colless posterior predictive checks (PPC). Left columns report relative support as natural-log Bayes factors (log BF) comparing ClaDS against the best homogeneous model (CRBD or DD); values ≥ 4.61 indicate *>* 100:1 odds, and *Shape only* discards all branch lengths. Right columns test absolute model adequacy by simulating 200 trees per clade from each model’s posterior and checking whether the 95% interval of normalized Colless imbalance brackets the observed tree: homogeneous models under-predict imbalance on all three clades of Gutiérrez de la Peña et al. [33] (fail), whereas ClaDS resolves this failure on cetaceans and eucalypts (**pass**) and over-predicts imbalance on conifers (over, flagging residual misspecification despite log BF = +60.3). The 42-bird-clade row sums per-clade log-likelihoods at shared dimensionless parameters.

|  |  | ClaDS vs. Homog. (log BF) |  | Absolute fit (Colless 95% PPC) |  |  |
| Empirical dataset | Tips *n* | Timed | Shape only | Observed | Homog. 95% PPC | ClaDS 95% PPC |
|---|---|---|---|---|---|---|
| Cetaceans [33] | 87 | +9.5 | +13.6 | 0.164 | [0.050, 0.121] (fail) | [0.062, 0.293] (**pass**) |
| Conifers [33] | 489 | +60.3 | +51.3 | 0.032 | [0.016, 0.027] (fail) | [0.063, 0.120] (over) |
| Eucalypts [33] | 674 | +578.7 | +547.5 | 0.060 | [0.012, 0.021] (fail) | [0.019, 0.087] (**pass**) |
| 42 Jetz bird clades | 54–316 | +232.5 | +333.4 | — | — | — |

**Table S6.**
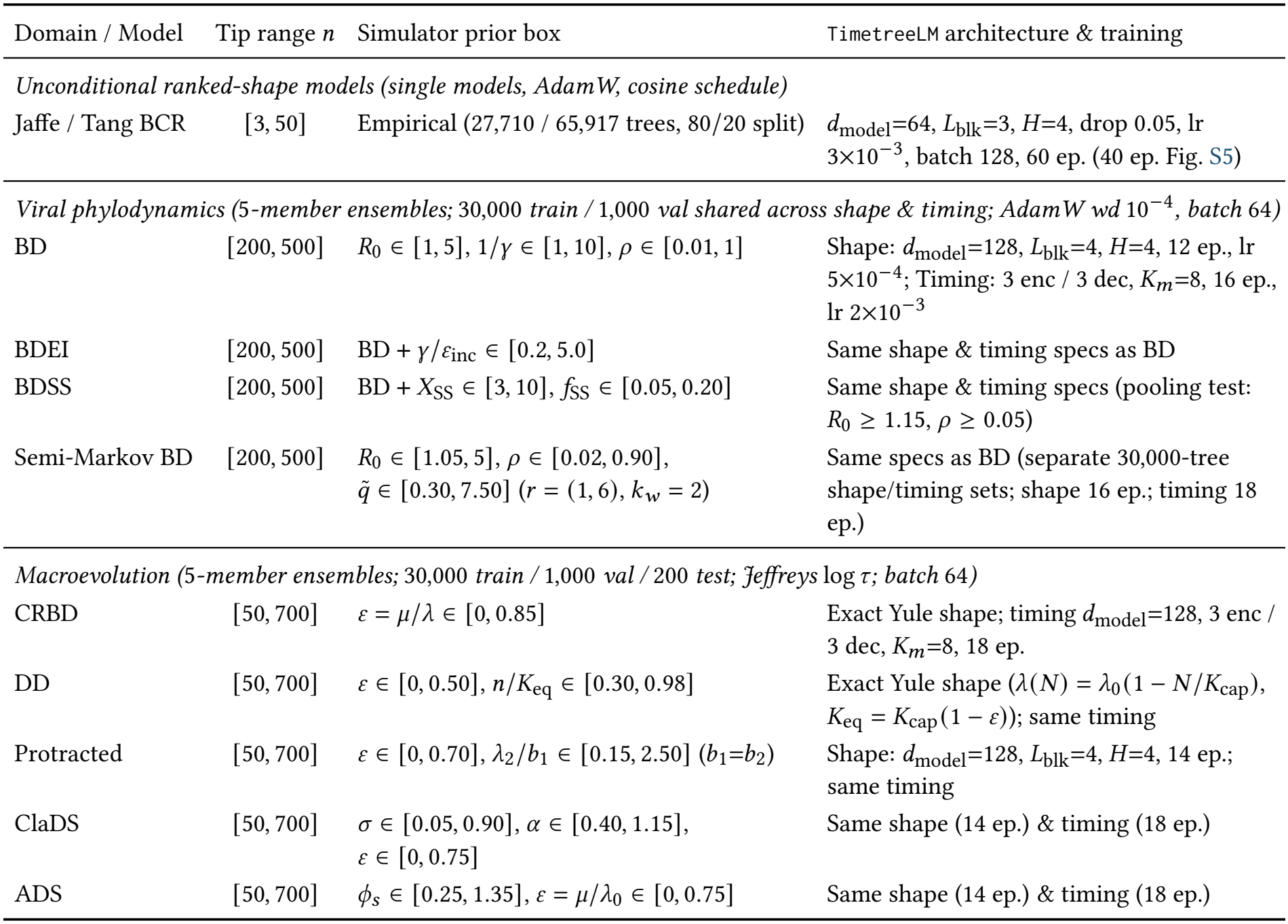
Summary of simulators, parameter prior boxes, and TimetreeLM training hyperparameters across all application domains. Viral simulators train at unit timescale 1/*γ* = 1 using exact dimensional equivariance (8); macroevolutionary models marginalize *τ* = 1/*λ*_0_ under a scale-invariant Jeffreys prior.

| Domain / Model | Tip range *n* | Simulator prior box | TimetreeLM architecture & training |
|---|---|---|---|
| *Unconditional ranked-shape models (single models, AdamW, cosine schedule)* |  |  |  |
| Jaffe / Tang BCR | [3, 50] | Empirical (27,710 / 65,917 trees, 80/20 split) | *d*<sub>model</sub>=64, *L*<sub>blk</sub>=3, *H*=4, drop 0.05, lr 3×10<sup>−3</sup>, batch 128, 60 ep. (40 ep. Fig. S5) |
| *Viral phylodynamics (*5*-member ensembles;* 30,000 *train /* 1,000 *val shared across shape & timing; AdamW wd* 10<sup>−4</sup>*, batch* 64*)* |  |  |  |
| BD | [200, 500] | *R*<sub>0</sub> ∈ [1, 5], 1/*γ* ∈ [1, 10], *ρ* ∈ [0.01, 1] | Shape: *d*<sub>model</sub>=128, *L*<sub>blk</sub>=4, *H*=4, 12 ep., lr 5×10<sup>−4</sup>; Timing: 3 enc / 3 dec, *K<sub>m</sub>*=8, 16 ep., lr 2×10<sup>−3</sup> |
| BDEI | [200, 500] | BD + *γ*/*ε*<sub>inc</sub> ∈ [0.2, 5.0] | Same shape & timing specs as BD |
| BDSS | [200, 500] | BD + *X*<sub>SS</sub> ∈ [3, 10], *f*<sub>SS</sub> ∈ [0.05, 0.20] | Same shape & timing specs (pooling test: *R*<sub>0</sub> ≥ 1.15, *ρ* ≥ 0.05) |
| Semi-Markov BD | [200, 500] | *R*<sub>0</sub> ∈ [1.05, 5], *ρ* ∈ [0.02, 0.90], *q̃* ∈ [0.30, 7.50] (*r* = (1, 6), *k<sub>w</sub>* = 2) | Same specs as BD (separate 30,000-tree shape/timing sets; shape 16 ep.; timing 18 ep.) |
| *Macroevolution (*5*-member ensembles;* 30,000 *train /* 1,000 *val /* 200 *test; Jeffreys* log *τ; batch* 64*)* |  |  |  |
| CRBD | [50, 700] | *ε* = *μ*/*λ* ∈ [0, 0.85] | Exact Yule shape; timing *d*<sub>model</sub>=128, 3 enc / 3 dec, *K<sub>m</sub>*=8, 18 ep. |
| DD | [50, 700] | *ε* ∈ [0, 0.50], *n*/*K*<sub>eq</sub> ∈ [0.30, 0.98] | Exact Yule shape (*λ*(*N*) = *λ*<sub>0</sub>(1 − *N*/*K*<sub>cap</sub>), *K*<sub>eq</sub> = *K*<sub>cap</sub>(1 − *ε*)); same timing |
| Protracted | [50, 700] | *ε* ∈ [0, 0.70], *λ*<sub>2</sub>/*b*<sub>1</sub> ∈ [0.15, 2.50] (*b*<sub>1</sub>=*b*<sub>2</sub>) | Shape: *d*<sub>model</sub>=128, *L*<sub>blk</sub>=4, *H*=4, 14 ep.; same timing |
| ClaDS | [50, 700] | *σ* ∈ [0.05, 0.90], *α* ∈ [0.40, 1.15], *ε* ∈ [0, 0.75] | Same shape (14 ep.) & timing (18 ep.) |
| ADS | [50, 700] | *ϕ<sub>s</sub>* ∈ [0.25, 1.35], *ε* = *μ*/*λ*<sub>0</sub> ∈ [0, 0.75] | Same shape (14 ep.) & timing (18 ep.) |

## S5. Equivalence with cell-level F-matrix models and scaling baselines

For completeness and to establish exact equivalence with the cell-level F-matrix autoregressive baseline motivated by [37], we review the F-matrix representation of [35–37] and prove the bijection ℱ_*n*_ ↔ *S*_*n*_. All results in this section (Supplementary Lemmas S2–S4 and Supplementary Theorems S1–S2) are machine-checked end-to-end in Lean 4 in `lean/TimetreeLM/EventBijection.lean`, `NonTrivial.lean`, and `HazardEquiv.lean`.

For an isochronous or fully heterochronous ranked tree shape with *n* ≥ 2 leaves (*m* = *n* − 1 or 2*n* − 2), its F-matrix is the 0-indexed lower-triangular *m* × *m* matrix *F* (0 ≤ *j* ≤ *i* ≤ *m* − 1) whose entry *F*_*i,j*_ equals the number of directed edges from nodes of rank at most *j* to nodes of rank strictly greater than *i*, with convention *F*_*i,j*_ = 0 for invalid indices (*i <* 0, *j <* 0, or *j > i*). Write 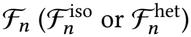 for the set of all such F-matrices. In [36, 37], it was shown that *F*_*i,j*_ ∈ {*L*_*F*_ (*i, j* ), *U*_*F*_ (*i, j*)} for 0 ≤ *j* ≤ *i* ≤ *m* − 1, where

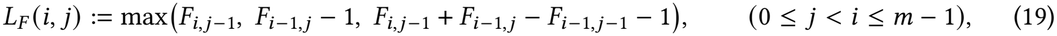

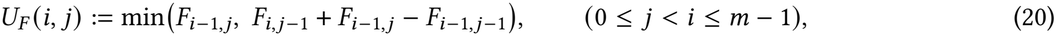

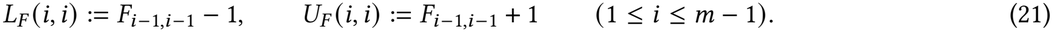

The formal characterization is restated in the following theorem.

### Theorem A

(Characterization of F-matrices [36, 37]). *A lower-triangular matrix F of non-negative integers belongs to* 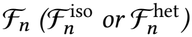 *if and only if:*

1. *F has size m* × *m (m* = *n* − 1 *isochronous, m* = 2*n* − 2 *heterochronous);*
2. *its diagonal entries are positive and satisfy F*_*i,i*_ = *i* + 2 *for* 0 ≤ *i* ≤ *n* − 2 *(isochronous), or F*_0,0_ = 2, *F*_*i*+1,*i*+1_ = *F*_*i,i*_ ± 1, *and F*_2*n*−3,2*n*−3_ = 1 *(heterochronous); and*
3. *every off-diagonal entry (*0 ≤ *j < i* ≤ *m* − 1*) satisfies F*_*i,j*_ ∈ {*L*_*F*_ (*i, j* ), *U*_*F*_ (*i, j*)}, *with F*_*i,j*_ = *L*_*F*_ (*i, j* ) *whenever F*_*i*−1,*j*_ = *F*_*i*−1,*i* −1_.

Under strict lexicographic (row-major) order on {(*i, j*) : 0 ≤ *j* ≤ *i* ≤ *m* − 1}, write *F*_*<*(*i,j* )_ for all entries preceding (*i, j* ). Call an entry (*i, j* ) *trivial* (forced) if the preceding entries *F*_*<*(*i,j* )_ uniquely determine *F*_*i,j*_ across all valid matrices in ℱ_*n*_, and *non-trivial* otherwise (that is, both *L*_*F*_ (*i, j* ) and *U*_*F*_ (*i, j* ) extend *F*_*<*(*i,j* )_ to some valid matrix *F*^*′*^ ∈ ℱ_*n*_, with *L*_*F*_ (*i, j* ) *< U*_*F*_ (*i, j* )); let *N* (*F*) denote the set of all non-trivial entries of *F* . Set *N*_off,*i*_ (*F*) := {(*i, j* ) ∈ *N* (*F*) : 0 ≤ *j < i*} and define column differences *D*_*i,j*_ := *F*_*i,j*_ − *F*_*i,j* −1_. The number of directed edges from the node(s) of rank *j* to nodes of rank greater than *i* is exactly *D*_*i,j*_ .

### Lemma S2

(Open-lineage dynamics; unifying [36, 37]). *Let F* ∈ ℱ_*n*_. *Then for every* 0 ≤ *i* ≤ *m* − 1:

1. *D*_*i,j*_ ∈ {0, 1, 2} *for all* 0 ≤ *j* ≤ *i, and* 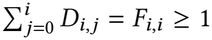.
2. *If i* ≥ 1, *there exists a unique parent rank a*_*i*_ ∈ *A*_*i*_ := { *j* ∈ {0,…, *i* − 1} : *D*_*i*−1,*j*_ ≥ 1} *such that F*_*i*−1,*j*_ − *F*_*i,j*_ = I(*a*_*i*_ ≤ *j* ) *and D*_*i,j*_ = *D*_*i*−1,*j*_ − I( *j* = *a*_*i*_) *for* 0 ≤ *j* ≤ *i* − 1.
3. *If i* ≥ 1, *setting e*_*i*_ := *F*_*i,i*_ − *F*_*i*−1,*i*−1_ *gives D*_*i,i*_ = 1 + *e*_*i*_ ∈ {0, 2} *and e*_*i*_ ∈ *ℰ*_*i*_ (*F*_*i*−1,*i*−1_). *In* 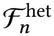, *every i satisfies* 1 ≤ *F*_*i,i*_ ≤ *m* − *i and F*_*i,i*_ ≡ *i* (mod 2), *forcing F*_*m*−2,*m*−2_ = 2 *and e*_*m*−1_ = −1.

*Proof of Lemma S2*. Let *F* be the F-matrix of a rooted binary ranked tree shape *T* with *n* leaves. We read each claim off the definition of *F*_*i,j*_ as a count of edges. We use three facts about *T* : the nodes of rank at most *m* − 1 have distinct ranks, every non-root node has exactly one parent and the parent has smaller rank, and every node has either 0 or 2 children.

For 0 ≤ *j* ≤ *i* ≤ *m* − 1, the difference *D*_*i,j*_ = *F*_*i,j*_ − *F*_*i,j* −1_ counts the edges from the node of rank *j* to nodes of rank greater than *i*. A node has at most two children, so *D*_*i,j*_ ∈ {0, 1, 2}, and 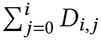 telescopes to *F*_*i,i*_. By Clause 2 of Theorem A, *F*_*i,i*_ is a positive integer. This proves Item 1.

For Item 2, let *i* ≥ 1 and let *a*_*i*_ be the rank of the parent of the node of rank *i*. The edge from the parent demonstrates that 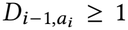, so *a*_*i*_ ∈ *A*_*i*_. The difference *F*_*i* − 1,*j*_ − *F*_*i,j*_ counts the edges from nodes of rank at most *j* to the node of rank *i*, of which there is exactly one when *a*_*i*_ ≤ *j* and otherwise there are none. So

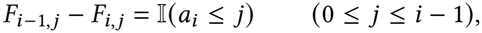

which also uniquely determines *a*_*i*_. Similarly, *D*_*i* − 1,*j*_ − *D*_*i,j*_ counts the number of edges from the node of rank *j* to the node of rank *i* (there is a single node of rank *i*, even in the isochronous case, because *i < m*). So

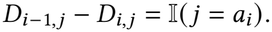

For Item 3, first let *i* ≥ 1. Taking *j* = *i* − 1 in Item 2 gives *F*_*i,i*−1_ = *F*_*i*−1,*i*−1_ − 1, so

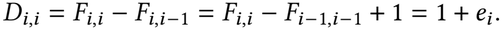

Since *D*_*i,i*_ counts the children of the node of rank *i, D*_*i,i*_ ∈ {0, 2} and *e*_*i*_ ∈ {−1, +1}. In the isochronous case, *ℰ*_*i*_ (*F*_*i*−1,*i*−1_) = {+1} and *i < m* means the node of rank *i* is an internal node, so *D*_*i,i*_ = 2 and *e*_*i*_ = +1. For the remainder of the proof, we assume the heterochronous setting and consider any 0 ≤ *i* ≤ *m* − 1. As *F*_*i,i*_ is a positive integer, 1 ≤ *F*_*i,i*_. There are *m* − *i* nodes of rank larger than *i*, so *F*_*i,i*_ ≤ *m* − *i*. When *i* ≥ 1, *ℰ*_*i*_ (*F*_*i*−1,*i*−1_) = {*e* ∈ {−1, +1} : 1 ≤ *F*_*i*−1,*i*−1_ + *e* ≤ *m* − *i*} and *F*_*i*−1,*i*−1_ + *e*_*i*_ = *F*_*i,i*_, so we have *e*_*i*_ ∈ *ℰ*_*i*_ (*F*_*i*−1,*i*−1_). That *F*_*i,i*_ ≡ *i* (mod 2), *F*_*m*−2,*m*−2_ = 2, and *e*_*m*−1_ = −1 all follow directly from Clause 2 of Theorem A.

### Theorem S1

(Event-rank bijection *ℱ*_*n*_ ↔ *S*_*n*_). *For every n* ≥ 2, *the map* Φ : *ℱ*_*n*_ → *S*_*n*_ *sending F to* s = ((*a*_1_, *e*_1_), …, (*a*_*m*−1_, *e*_*m*−1_)) *via Lemma S2 is a bijection. Its inverse* Ψ : *S*_*n*_ → *ℱ*_*n*_ *runs Definition 1 to obtain D*_*i,j*_ *and sets* 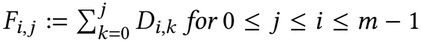 *and F*_*i,j*_ := 0 *for j > i*.

*Proof of Theorem S1*. We show that Φ maps *ℱ*_*n*_ into S_*n*_ with Ψ(Φ(*F*)) = *F*, and then that Ψ maps *S*_*n*_ into *ℱ*_*n*_ with Φ(Ψ(s)) = s.

Let *F* ∈ *ℱ*_*n*_ and s = Φ(*F*). By Clause 2 of Theorem A, *F*_0,0_ = 2 = *N*_0_. When *i* ≥ 1, *F*_*i,i*_ = *F*_*i*−1,*i*−1_ + *e*_*i*_ and *N*_*i*_ = *N*_*i*−1_ + *e*_*i*_, so *F*_*i,i*_ = *N*_*i*_ for every *i*. By Lemma S2, the column differences of *F* satisfy

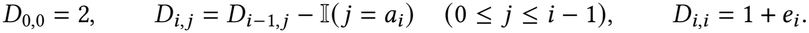

This is the recursion of Definition 1, so the matrix *D* that the definition builds from s is the matrix of column differences of *F* . When *i* ≥ 1, Lemma S2 also gives *a*_*i*_ ∈ *A*_*i*_ and *e*_*i*_ ∈ *ℰ*_*i*_ (*F*_*i*−1,*i*−1_) = E_*i*_ (*N*_*i*−1_), so s satisfies Items 1 and 2 of Definition 1 and s ∈ *S*_*n*_. Summing *D*_*i,k*_ over *k* ≤ *j* telescopes to *F*_*i,j*_, so Ψ(Φ(*F*)) = *F* .

For the converse, let s ∈ *S*_*n*_. We build a ranked tree shape *T* one rank at a time and show that Ψ(s) is its F-matrix. The root has rank 0 and two open lineages. For *i* = 1, …, *m* − 1, the node of rank *i* closes an open lineage of the node of rank *a*_*i*_, and it opens two lineages of its own if *e*_*i*_ = +1 and none if *e*_*i*_ = −1.

Each step changes the open-lineage counts as Item 3 of Definition 1 changes *D* and *N*, so after step *i* the node of rank *j* has *D*_*i,j*_ open lineages and *T* has *N*_*i*_ in total. Since *a*_*i*_ ∈ A_*i*_, the node of rank *a*_*i*_ has an open lineage to close, so every step is possible. Leaves of rank *m* then close the *N*_*m*−1_ lineages still open. In the isochronous case, *ℰ* _*i*_ ( *N*_*i*−1_) = {+ 1 }, so every *e*_*i*_ = +1, *N*_*m* − 1_ = *m* +1 = *n*, and *T* has *n* leaves, all of rank *m*. In the heterochronous case, *e*_*m*−1_ ∈ *ℰ*_*m*−1_ (*N*_*m*−2_) means 1 ≤ *N*_*m*−2_ + *e*_*m*−1_ ≤ 1, so *N*_*m*−1_ = 1 and *T* has *m*+1 = 2*n* − 1 nodes with distinct ranks. Each node has zero or two children, so *T* has *n* leaves.

An open lineage of the node of rank *k* after step *i* is an edge from that node to a node of rank greater than *i*. So 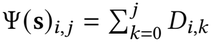 counts the edges from nodes of rank at most *j* to nodes of rank greater than *i*, which makes Ψ(s) the F-matrix of *T* . Since *ℱ*_*n*_ is the set of F-matrices of ranked tree shapes with *n* leaves, Ψ(s) ∈ *ℱ*_*n*_. When *i* ≥ 1, the parent of the node of rank *i* in *T* has rank *a*_*i*_, so Ψ(s)_*i*−1,*j*_ − Ψ(s)_*i,j*_ = I(*a*_*i*_ ≤ *j* ) and Item 2 of Lemma S2 recovers *a*_*i*_. The diagonal entry Ψ(s)_*i,i*_ counts all lineages open after step *i*, so it equals *N*_*i*_, and Ψ(s)_*i,i*_ −Ψ(s)_*i*−1,*i*−1_ = *N*_*i*_ −*N*_*i*−1_ = *e*_*i*_. Thus Φ(Ψ(s)) = s.

### Lemma S3

(Active-parent characterization of non-trivial entries). *Let F* ∈ *ℱ*_*n*_ *with* s = Φ(*F*). *For* 1 ≤ *i* ≤ *m* − 1 *and* 0 ≤ *j* ≤ *i, a matrix F* ^′^ ∈ *ℱ*_*n*_ *with* s^′^ = Φ(*F*^′^) *agrees with F on F*_*<*(*i,j* )_ *if and only if* 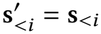 *and* min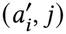 = min(*a*_*i*_, *j* ).

1. *For* 1 ≤ *i* ≤ *m* − 1 *and* 0 ≤ *j* ≤ *i* − 1, (*i, j* ) ∈ *N*_off,*i*_ (*F*) *if and only if j* ∈ *A*_*i*_, *j* ≤ *a*_*i*_, *and j <* max *A*_*i*_ . *Whenever this holds, L*_*F*_ (*i, j* ) = *F*_*i*−1,*j*_ − 1 *< F*_*i*−1,*j*_ = *U*_*F*_ (*i, j* ), *with F*_*i,j*_ = *L*_*F*_ (*i, j* ) ⇐⇒ *j* = *a*_*i*_ .
2. *Every diagonal entry is trivial in* 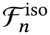. *In* 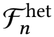, (0, 0), (*m* − 2, *m* − 2), *and* (*m* − 1, *m* − 1) *are trivial, and for* 1 ≤ *i* ≤ *m* − 3, (*i, i*) ∈ *N* (*F*) *if and only if* 2 ≤ *F*_*i*−1,*i*−1_ ≤ *m* −*i* − 1 *(equivalently* |*ℰ*_*i*_ (*F*_*i*−1,*i*−1_) | = 2*), with F*_*i,i*_ = *L*_*F*_ (*i, i*) ⇐⇒ *e*_*i*_ = −1.

*Proof of Lemma S3*. We first show that every valid start of an event sequence comes from a matrix in *ℱ*_*n*_, then prove the description of shared prefixes, and then the two items.

For 1 ≤ ℓ ≤ *m* − 1, every valid start (*a*_1_, *e*_1_), …, (*a*_ℓ − 1_, *e*_ℓ − 1_) (one satisfying Items 1 and 2 of Definition 1 at each of its steps) extends to a full sequence, because step ℓ always has an admissible choice. Since 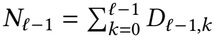 and Item 2 at the earlier steps keeps *N*_ℓ−1_ ≥ 1, *A*_ℓ_ is nonempty and *a*_ℓ_ may be chosen from it. In the isochronous case, *ℰ*_ℓ_ (*N*_ℓ−1_) = {+1}, so *e*_ℓ_ = 1. In the heterochronous case, Item 2 also gives *N*_ℓ−1_ ≤*m* − ℓ + 1 (or *N*_0_ = 2 ≤ *m* when ℓ = 1), so −1 ∈ *ℰ*_ℓ_ (*N*_ℓ−1_) when *N*_ℓ−1_ ≥ 2. When *N*_ℓ−1_ = 1, ℓ is even because *N*_0_ = 2 and each step changes *N* by ±1, so ℓ ≤ *m* − 2 (as *m* is even) and +1 ∈ *ℰ*_ℓ_ (*N*_ℓ−1_) . By Theorem S1, it follows that every valid start is the start of Φ (*F* ^′^) for some *F* ^′^∈ *ℱ*_*n*_.

For the description of shared prefixes, fix 1 ≤ *i* ≤ *m* − 1 and 0 ≤ *j* ≤ *i*, and let *F* ^′^ ∈ *ℱ*_*n*_ with s^′^ = Φ (*F* ^′^) . The prefix *F*_*<* (*i,j*)_ consists of rows 0, …, *i* − 1, which correspond to s_*<i*_ by Theorem S1 and Items 2 and 3 of Lemma S2, and the entries *F*_*i,k*_ with *k < j* . Given those rows, Item 2 of Lemma S2 gives *F*_*i,k*_ = *F*_*i*−1,*k*_ − I(*a*_*i*_ ≤ *k*), so these entries record exactly min(*a*_*i*_, *j* ), which proves the description.

For Item 1, let 0 ≤ *j* ≤ *i* − 1. If *j > a*_*i*_, every *F* ^′^ sharing the prefix *F*_*<*(*i,j* )_ has 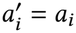 so (*i, j* ) is trivial. If *j* ≤ *a*_*i*_, the parent ranks 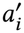 of the matrices sharing the prefix are the elements of *A*_*i*_ that are at least *j*, since appending any such *a* and an admissible *e* to s_*<i*_ gives a valid start. Since 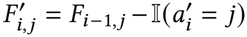 for these matrices, they disagree at (*i, j* ) if and only if *j* ∈ *A*_*i*_ and *j <* max *A*_*i*_, which proves the equivalence. In that case, *F*_*i,j* −1_ = *F*_*i*−1,*j* −1_ because *j* ≤ *a*_*i*_, and substituting into (19) and (20) with *D*_*i*−1,*j*_ ≥ 1 gives *L*_*F*_ (*i, j* ) = *F*_*i*−1,*j*_ − 1 *< F*_*i*−1,*j*_ = *U*_*F*_ (*i, j* ). Since *F*_*i,j*_ = *F*_*i*−1,*j*_ − I(*a*_*i*_ = *j* ), we have *F*_*i,j*_ = *L*_*F*_ (*i, j* ) if and only if *j* = *a*_*i*_ .

For Item 2, Clause 2 of Theorem A gives *F*_*i,i*_ = *i* +2 for every matrix in 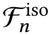, and *F*_0,0_ = 2, *F*_*m*−2,*m*−2_ = 2, and *F*_*m*−1,*m*−1_ = 1 for every matrix in 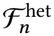, so these diagonal entries are trivial. For the remainder of the proof, we assume the heterochronous setting and let 1 ≤ *i* ≤ *m* − 3. Taking *j* = *i* above, the matrices sharing the prefix *F*_*<*(*i,i*)_ are those with 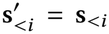 and 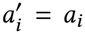, and among them 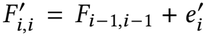 with 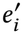 ranging over *ℰ*_*i*_ (*N*_*i*−1_). So (*i, i*) ∈ *N* (*F*) if and only if |E_*i*_ (*N*_*i*−1_) | = 2. As *N*_*i*−1_ = *F*_*i*−1,*i*−1_ and *ℰ*_*i*_ (*F*_*i*−1,*i*−1_) = {*e* ∈ {−1, +1} : 1 ≤ *F*_*i*−1,*i*−1_ + *e* ≤ *m* − *i*}, this holds if and only if 2 ≤ *F*_*i*−1,*i*−1_ ≤ *m* − *i* − 1. Finally, *L*_*F*_ (*i, i*) = *F*_*i*−1,*i*−1_ − 1, so *F*_*i,i*_ = *L*_*F*_ (*i, i*) if and only if *e*_*i*_ = −1. □

### Discrete hazard telescoping and exact distributional equivalence

#### Lemma S4

(Discrete hazard telescoping). *Let A* = { *j*_1_ *<* · · · *< j*_*κ*_ } *(κ* ≥ 1).

1. *For any probability mass function (PMF) q on A, set* 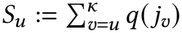 *and h*_*u*_ := *q*( *j*_*u*_)/*S*_*u*_ *when S*_*u*_ *>* 0 *(arbitrary c*_*u*_ ∈ [0, 1] *when S*_*u*_ = 0*) for* 1 ≤ *u* ≤ *κ* − 1. *Then for every* 1 ≤ *w* ≤ *κ*,

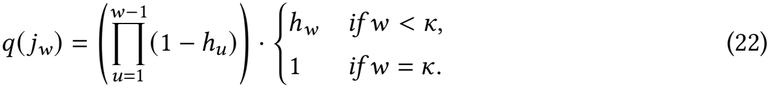
2. *Conversely, any* (*h*_1_, …, *h*_*κ*−1_) ∈ [0, 1]^*κ*−1^ *defines a normalized PMF q on* A *via* (22) *with tail sums* 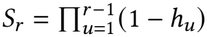 *and q*( *j*_*u*_)/*S*_*u*_ = *h*_*u*_ *whenever S*_*u*_ *>* 0.

*Proof*. For (1), if *S*_*w*_ *>* 0 then 1 − *h*_*u*_ = *S*_*u*+1_/*S*_*u*_ telescopes to *S*_*w*_; if *S*_*w*_ = 0 then the first *u*^*^ *< w* with 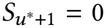 has 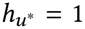, forcing the product to 0 = *q*(*j*_*w*_). For (2), downward induction on *r* = *κ*, …, 1 gives 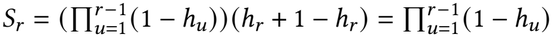, so *S*_1_ = 1.

#### Theorem S2

(Exact distributional equivalence). *Fix n* ≥ 2. *Every probability distribution P on* F_*n*_ *admits the event factorization* (1) *with* s = Φ(*F*), *and defining the cell-level lower-value probabilities (with arbitrary convention on zero tails) by discrete hazard telescoping*,

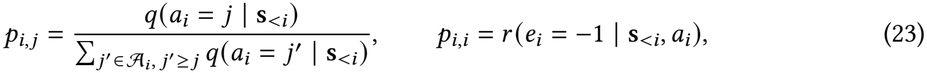

*satisfies*

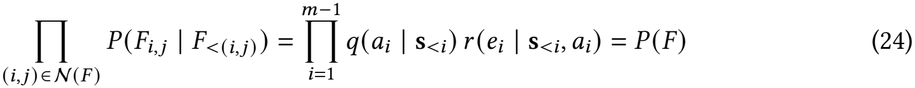

*for every F* ∈ *ℱ*_*n*_, *where P* (*F*_*i,j*_ | *F*_*<*(*i,j* )_ ) := *p*_*i,j*_ *if F*_*i,j*_ = *L*_*F*_ (*i, j* ) *and* 1−*p*_*i,j*_ *if F*_*i,j*_ = *U*_*F*_ (*i, j* ). *Conversely, any cell-level model assigning p*_*i,j*_ ∈ [0, 1] *on N* (*F*) *as a function of F*_*<*(*i,j* )_ *induces an event-level factorization* (*q, r* ) *via Lemma S4(2) with the identical joint distribution on ℱ*_*n*_.

*Proof*. Fix row *i* and enumerate *A*_*i*_ = { *j*_1_ *<* · · · *< j*_*κ*_ } with *a*_*i*_ = *j*_*w*_. By Lemma S3 and its Item (1), for every (*i, j*_*u*_) ∈ *N*_off,*i*_ (*F*), the event 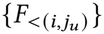 coincides with {s_*<i*_, *a*_*i*_ ≥ *j*_*u*_ }, and 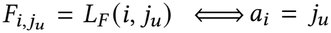. Applying Lemma S4(1) yields 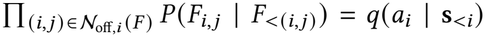. On the diagonal, Lemma S3 with *j* = *i* and its Item (2) give *P* (*F*_*i,i*_ | *F*_*<*(*i,i*)_ ) = *r* (*e*_*i*_ | s_*<i*_, *a*_*i*_). Multiplying over *i* = 1, …, *m*−1 proves (24). For the converse, every non-trivial (*i, j*_*u*_) (*u < κ*) has *F*_*i,v*_ = *F*_*i*−1,*v*_ for all *v < j*_*u*_, so its prefix 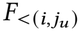 depends only on s_*<i*_; hence 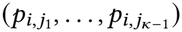 depends solely on s_*<i*_ and defines *q*(· | s_*<i*_) via Lemma S4(2), while *p*_*i,i*_ defines *r* (· | s_*<i*_, *a*_*i*_) on non-trivial diagonal steps (with *r* = 1 on the forced increment whenever (*i, i*) *∉ N* (*F*)).

#### Cell-level F-matrix baselines, scaling, and density parity

Following the entry-by-entry autoregressive formulation proposed in [37], the cell-level F-matrix baseline implementation serializes every lower-triangular cell of an F-matrix that can be non-trivial—padded in the heterochronous case for *n* ≥ 3 with the two always-trivial cells (*m* − 2, *m* − 2) and (*m* − 1, *m* − 3) (the latter is forced because *N*_*m* −2_ = 2 implies either *D*_*m* −2,*m* − 2_ = 2, so *m* − 3 ∉ *A*_*m* − 1_, or *D*_*m* − 2,*m* − 2_ = 0, so *m* − 3 ≥ max *A*_*m* − 1_)—into a flat sequence of length *L*_cell_ = (*n* − 3) (*n* − 2)/ 2 (isochronous) or *L*_cell_ = (*n* − 2) (2*n* − 1) (heterochronous). Each cell (*i, j*) is predicted as a binary choice between *L*_*F*_ (*i, j*) and *U*_*F*_ (*i, j*) given its local dependencies (*F*_*i*,*j* −1_, *F*_*i* −1,*j*−1_, *F*_*i*−1,*j*_, *F*_*i*−1,*i* −1_) and, for variable-tip models, the unpadded matrix size *m*. Two autoregressive traversal orders were evaluated in the reference implementation: diagonal-first (all diagonal entries top to bottom, then off-diagonal entries row by row) and strict lexicographic (row by row, left to right, matching Theorem S2). Baseline architectures compared in Supplementary Table S8 include:

- *Constant probability:* a single shared Bernoulli parameter *p*_0_ across all non-trivial entries.
- *Encoding Transformer (Encoding XF /* `xf_shared_shared_vt`): concatenates each cell’s dependency vector with a learned per-coordinate positional embedding (*i, j*) and applies a causal transformer encoder across all *L*_cell_ positions.
- *Binary Transformer (Binary XF /* `xf_binary_vt`): maps each cell to its binary indicator *I* (*F*_*i,j*_ = *L*_*F*_ (*i, j*) ), shifts the sequence by one position in traversal order, and predicts the next indicator through a causal transformer.

For the Beta-Bernoulli cell-independent synthetic benchmark, each (*α, β*) ∈ { (1, 1), (10, 1) } draws a single lower-triangular probability matrix *p*_*i,j*_ *∼* Beta(*α, β*) (*m* = 18) and samples 1,000 training and 250 test trees for each *n* ∈ {3, …, 10} (8,000 train, 2,000 test). For the grape-bunch synthetic benchmark (*g* = 30 grapes, *s* = 5 shoulders), each of the 5 leaves of a central caterpillar stem is replaced by a caterpillar shoulder whose leaf count *k* satisfies *k* − 1 *∼* Binomial(4, 3/4), with ⌈*k*/2⌉ uniformly chosen leaves per shoulder replaced by cherries and ranked depth-first (*n* ∈ [10, 40], exact conditional ground truth − log *P* (*F*|*n*) = 12.312 nats/tree). We verified all bijection, hazard-equivalence, simulator, timing, ensemble, constructive-UAT, rank-obstruction, and 2D Volterra invariants across a 270-test suite (225 core tests plus 45 cell-level reference equivalence tests): exhaustive enumeration of *S*_*n*_ matches [37] for all isochronous trees with *n* ∈ [2, 7] and heterochronous trees with *n* ∈ [2, 5], incremental KV-cached autoregressive sampling matches parallel forward log-probabilities to ≤ 10^−11^ on trees with *n* ≤ 50, and extracting induced (*q, r*) conditionals from four lexicographic cell-level baseline architectures reproduces their per-tree log-likelihoods and per-entry probabilities to float32 precision ( ≤10^−5^), including a B-cell checkpoint trained on trees with up to 50 leaves (absolute error ≤ 10^−4^ on test trees with *n* ≤ 20). On the 100 heterochronous birth–death trees from the PhyloDeep large-tree benchmark (the `Fig_3` test set of Voznica et al. [26]; *n* ∈ [200, 500], mean 679.4 intervals), the trained 5-member `TimetreeLM` ensemble gives 1109.50 versus 1109.32 nats/tree against Stadler’s exact unlabeled density (3083.65 ranked-shape plus −1974.15 waiting-time nats; mean absolute error 0.0006 nats/event; signed KL 0.0002 nats/event; per-tree log-likelihood Pearson *r* = 1.00000). On the grape-bunch benchmark, `TimetreeLM` reaches 12.419 nats/tree in 87 s (0.107 nats from ground truth), improving by 1.104 nats/tree over the best 2,000-epoch cell-level transformer (13.523; Supplementary Table S8). On empirical BCR cohorts, 60 epochs of `TimetreeLM` take 117 s on Jaffe (8.134 train, 8.584 test nats/tree) and 196 s on Tang (8.378 train, 8.846 test nats/tree).

**Figure S4.**
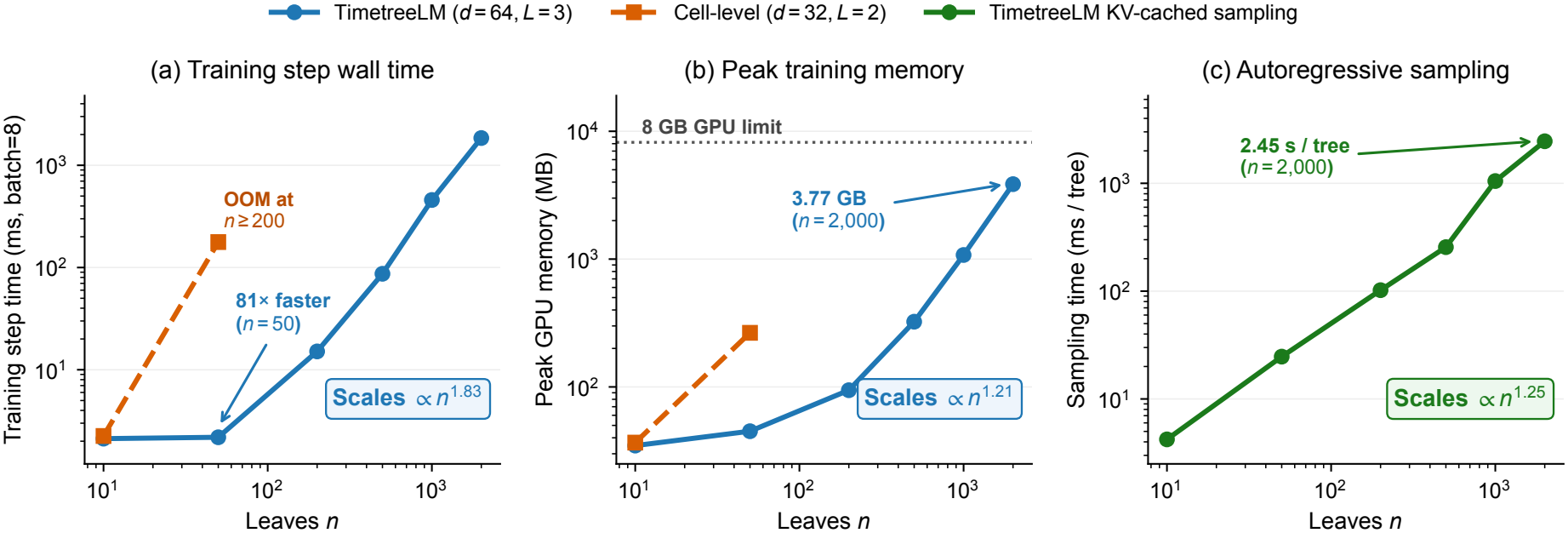
TimetreeLM exhibits subquadratic empirical scaling through 2,000-leaf heterochronous trees on an 8 GB laptop-class GPU. Training step wall time (a, forward plus backward pass, batch size 8, *∝ n*^1.83^ over *n* = 50–2,000), peak training GPU memory (b, *∝ n*^1.21^), and KV-cached autoregressive sampling time per tree (c, *∝ n*^1.25^) for heterochronous `TimetreeLM` (*d*_model_ = 64, 3 layers, 4 heads) across *n* ∈ {10, 50, 200, 500, 1,000, 2,000}, compared with a smaller cell-level `FARMRATS` transformer (*d*_model_ = 32, 2 layers) where it fits in memory (*n* ∈ {10, 50} ). Full timings (with forward likelihood scoring scaling as *O* ( *n*^1.37^) over *n* = 50–2,000) appear in Supplementary Table S7.

**Table S7.** Single-GPU scaling of heterochronous TimetreeLM (*d*_model_ = 64, 3 layers) versus cell-level FARMRATS (*d*_model_ = 32, 2 layers). All timings use batch size 8 on an NVIDIA GeForce RTX 5050 (8 GB VRAM); cell-level `FARMRATS` exceeds 8 GB VRAM at *n* ≥ 200.

| Model | Leaves *n* | Seq. len. *L* | Fwd (ms) | Train step (ms) | Peak mem (MB) | Sample (ms/tree) |
|---|---|---|---|---|---|---|
| TimetreeLM | 10 | 17 | 0.66 | 2.12 | 34.8 | 4.22 |
| TimetreeLM | 50 | 97 | 0.67 | 2.19 | 45.0 | 24.69 |
| TimetreeLM | 200 | 397 | 1.64 | 15.11 | 94.2 | 102.06 |
| TimetreeLM | 500 | 997 | 7.47 | 86.84 | 323.7 | 255.79 |
| TimetreeLM | 1,000 | 1,997 | 28.32 | 457.69 | 1,076.8 | 1,049.12 |
| TimetreeLM | 2,000 | 3,997 | 106.49 | 1,847.65 | 3,858.1 | 2,454.10 |
| FARMRATS | 10 | 152 | — | 2.25 | 36.7 | — |
| FARMRATS | 50 | 4,752 | — | 177.40 | 265.0 | — |

**Table S8.** Held-out negative log-likelihood (nats per tree, lower is better) across synthetic and empirical heterochronous benchmarks. Beta-Bernoulli models are evaluated on identical 8,000/2,000 train/test splits. Every model we trained for this table trains without a validation set and is scored at its final epoch, so the test set never selects a checkpoint. Retrained on the same splits from `farmrats` with lexicographic traversal (120 epochs on grape-bunch, 20 on BCR), the cell-level Binary and Encoding XF baselines reach 14.313 and 13.219 on grape-bunch, 9.273 and 8.984 on Jaffe, and 9.973 and 9.297 on Tang. On Jaffe (22,168 / 5,542 80% /20% split), grape-bunch, and Tang (52,733 / 13,184), `TimetreeLM` (*d*_model_ = 64, 3 layers, 4 heads) is compared against published cell-level F-matrix reference runs from `farmrats` (^†^lexicographic traversal on a 22,185 / 5,525 Jaffe split; ^*^diagonal-first traversal).

| Benchmark | Ground truth | Neutral init | Cell-level Binary XF | Cell-level Encoding XF | TimetreeLM |
|---|---|---|---|---|---|
| Beta-Bernoulli (*α*=1, *β*=1; *n* ∈ [3, 10]) | 7.011 | 10.093 | 7.109 | 7.092 | 7.198 |
| Beta-Bernoulli (*α*=10, *β*=1; *n* ∈ [3, 10]) | 2.120 | 5.387 | 2.140 | 2.135 | 2.168 |
| Grape-bunch (*g*=30, *s*=5; *n* ∈ [10, 40]) | 12.312 | 66.345 | 13.968<sup>*</sup> | 13.523<sup>*</sup> | **12.419** |
| Jaffe BCR (*n* ∈ [3, 50], 5,542 test) | — | 9.853 | 9.137<sup>†</sup> | 9.038<sup>†</sup> | **8.584** |
| Tang BCR (*n* ∈ [3, 50], 13,184 test) | — | 11.060 | 9.208<sup>*</sup> | 9.056<sup>*</sup> | **8.846** |

## S6. Unconditional B-cell modeling and Tang polytomy diagnostics

Trained directly on empirical human BCR lineage trees (93,627 trees, *n* ∈ [3, 50] ) from the Jaffe [79] and Tang [80] cohorts [78] without a parametric simulator, unconditional `TimetreeLM` substantially improves held-out tree-shape likelihoods over cell-level F-matrix transformers (fulfilling the BCR modeling goal of [37]): on Jaffe, held-out negative log-likelihood drops from 9.853 nats/tree at neutral initialization to 8.584 nats/tree (beating the best cell-level baseline at 9.038 by 0.454 nats/tree), and on Tang it drops from 11.060 to 8.846 nats/tree (beating 9.056 by 0.210 nats/tree; Supplementary Table S8). Neutral-deviation heatmaps of the trained pointer distribution over active pairs (*D*_*i*−1,*j*_ ≥ 1) render every neutral law identically white and immediately isolate a sequencing-error polytomy artifact in Tang BioProject PRJNA591804 (26,284 trees, held-out NLL 10.944) that is absent in PRJNA381394 (39,633 trees, held-out NLL 7.827, whose subdiagonal enrichment pattern matches Jaffe; Supplementary Figure S5).

**Figure S5.**
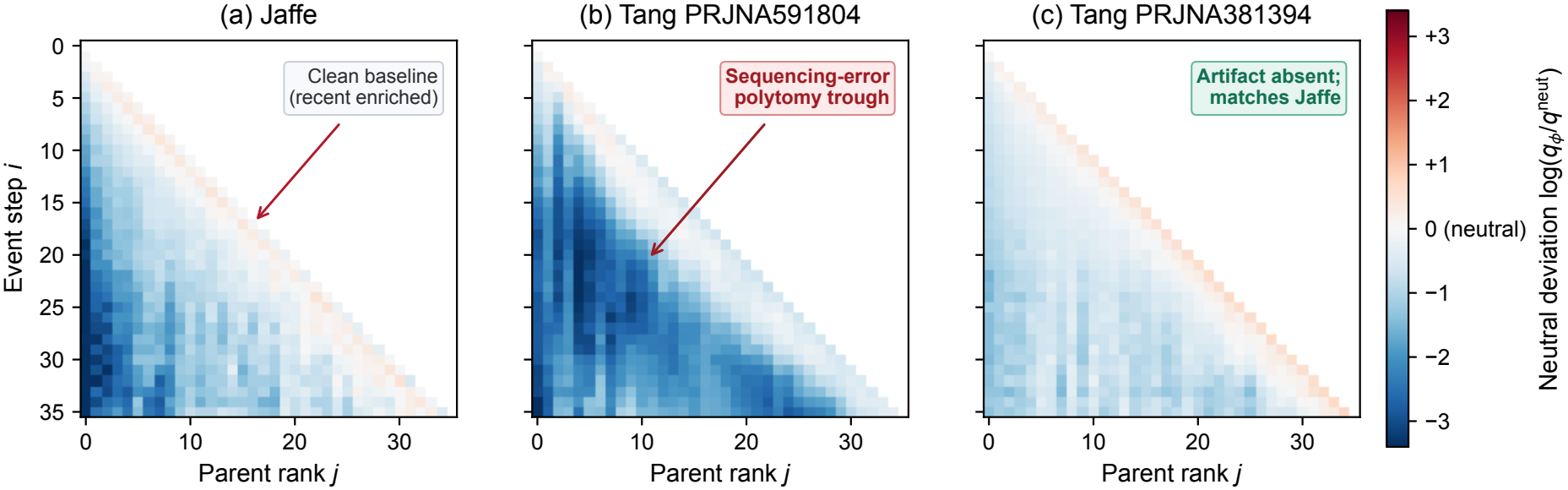
Neutral-residual TimetreeLM provides unsupervised, depth-resolved tree-shape diagnostics that localize sequencing-error polytomies in human B-cell repertoires. Plotting the mean log-ratio log (*q*_*ϕ*_ /*q*^neut^) of learned parent-attachment probability to the exact neutral baseline *q*^neut^ (*a*_*i*_ = *j* | s_*<i*_) = *D*_*i* − 1,*j*_ /*N*_*i* − 1_ over active pairs (*D*_*i* − 1,*j*_ ≥ 1, ≥ 10 test trees per cell, ranks 0 to 35) renders every neutral model flat white (0). (a) Jaffe trees show consistent subdiagonal enrichment (*j* ≈ *i* − 1) and depletion at early ancestral ranks (*j* ≈ 0). (b) Tang BioProject PRJNA591804 exhibits severe depletion across recent and mid-depth ranks from low-mutation sequencing-error polytomies. (c) In Tang BioProject PRJNA381394, the artifact is absent and the enrichment pattern matches Jaffe.

Alongside this primary neutral-deviation heatmap (Supplementary Figure S5), we compute three companion lower-triangular diagnostics on the (*i, j*) grid (0 ≤ *j* ≤ *i < m*): (i) direct pointer probability *q*_*ϕ*_ (*a*_*i*_ = *j* | s_*<i*_) off the diagonal and *r*_*ϕ*_ (*e*_*i*_ = −1 | s_*<i*_, *a*_*i*_) on non-trivial diagonal steps (Supplementary Figure S11); (ii) hazard-recovered cell conditional probability *p*_*ϕ,i,j*_ via (23) over non-trivial F-matrix cells (*i, j*) ∈ *N* (*F*) (Supplementary Figure S10); and (iii) hazard-recovered cell log-likelihood log *p*_*ϕ*_ (*F*_*i,j*_ | *F*_*<* (*i,j*)_ ) over ( *i, j*) ∈ *N* ( *F*) (Supplementary Figure S12).

The mid-rank (*i, i* / 2) band and recent-rank depletion trough observed in the Tang et al. [80] BCR cohort (Supplementary Figure S5b and Supplementary Figures S10–S12) arise from breadth-first-resolved low-mutation polytomies driven by sequencing error on pendant branches in BioProject PRJNA591804. In larger Tang trees, leaf nucleotide sequences frequently differ by at most two sites, yielding very low median pairwise Hamming distances that are absent in Jaffe (Supplementary Figure S6). Consider *n* = 2^*h*^ sequences (for integer *h* ≥ 1) each differing from a common ancestor at a single distinct site (pairwise Hamming distance 2). In a multifurcating tree, this forms a star polytomy with equal pendant edges; resolving the polytomy into a binary tree yields a complete full binary tree whose internal edges have near-zero length and whose pendant edges share a common length, so node ranks follow a breadth-first traversal placing all internal nodes ahead of leaves.

### Proposition S6

(Trivial entries of level-ranked complete binary trees). *Suppose* 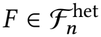 *is the* F*-matrix of a complete full binary tree on n tips whose ranking respects tree level (if node v lies in a shallower level than node w, then* rank(*v*) *<* rank(*w*)*). Let h* := ⌈log_2_ *n*⌉ *denote the tree height, set h*^*^ := *h* − 1 *if n* = 2^*h*^ *and h*^*^ := *h* − 2 *otherwise, and let h*_*i*_ := ⌊log_2_(*i* + 1)⌋ *denote the level of rank i. Then the diagonal entry F*_*i,i*_ *is trivial whenever h*_*i*_ = *h, and an off-diagonal entry F*_*i,j*_ *(j < i) is trivial whenever h*_*j*_ ≤ *h*_*i*_ − 2, *h*_*j*_ = *h*_*i*_, *or j* ≥ 2^*h*^ − 2. *Moreover*,

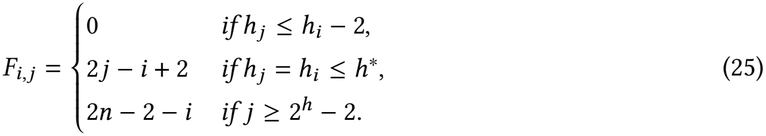

*Proof*. When *h*_*i*_ = *h*, all *n* − 1 internal nodes lie in levels 0,…, *h* − 1 and therefore already appear in ranks 0,…, *i* − 1; hence *F*_*i*−1,*i*−1_ = 1 + (*n* − 1)− (*i* − (*n* − 1)) = 2*n* − 1 − *i* = *m* − *i* + 1, so (*i, i*) is trivial by Lemma S3(2) with *F*_*i,i*_ = *F*_*i*−1,*i*−1_ − 1. Every edge connects adjacent levels, so the parent of rank *i* lies in level *h*_*i*_ − 1. If *h*_*j*_ ≤ *h*_*i*_ − 2, no edge spans from rank ≤ *j* to rank ≥ *i*, forcing *F*_*i*−1,*j*_ = *F*_*i,j*_ = 0; in particular *D*_*i*−1,*j*_ = 0 (*j* ∉ *A*_*i*_), so (*i, j* ) is trivial by Lemma S3(1). If *h*_*j*_ = *h*_*i*_, the parent of rank *i* has level *h*_*j*_ − 1 and thus rank strictly less than *j*, so *j > a*_*i*_ and (*i, j* ) is trivial by Lemma S3(1); when additionally *h*_*j*_ ≤ *h*^*^, every node in level *h*_*j*_ is internal (with two children in level *h*_*j*_ + 1, both of rank *> i*), so counting edges crossing rank *i* from level *h*_*j*_ − 1 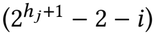 and from level 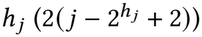 gives *F*_*i,j*_ = 2*j* − *i* + 2. If *j* ≥ 2^*h*^ − 2, all internal nodes have rank at most *j* (so *j* ≥ max *A*_*i*_ and *i* ≥ 2^*h*^ − 1, giving *h*_*i*_ = *h* and *F*_*i*−1,*j*_ = *F*_*i*−1,*i*−1_ = 2*n* − 1 − *i*); hence (*i, j* ) is trivial by Lemma S3(1) with *F*_*i,j*_ = *F*_*i*−1,*j*_ − 1 = 2*n* − 2 − *i*. □

By Proposition S6, non-trivial off-diagonal cells of breadth-first complete binary trees are confined to dyadic rectangles with top-left corner (2^*k*+1^ − 1, 2^*k*^ − 1), width 2^*k*^, and height 2^*k*+1^ along *j* ≈ *i*/2 (truncated at the matrix boundary *i* ≤ *m* − 1 and column bound *j <* 2^*h*^ − 2; Supplementary Figure S7). Stratifying Tang by its two BioProjects, PRJNA381394 (39,633 trees with *n* ∈ [3, 50]) and PRJNA591804 (26,284 trees with *n* ∈ [3, 50]), reveals that PRJNA591804 alone drives the low-Hamming-distance population (Supplementary Figure S8). Analyzing pendant-edge nucleotide substitutions further shows that Jaffe and Tang PRJNA381394 share canonical somatic hypermutation profiles (high transition and activation-induced cytidine deaminase [AID]-hotspot fractions, stable framework-3 [FWR3] mutation fractions across tree sizes), whereas large PRJNA591804 trees show sharply declining transition and AID-hotspot fractions paired with rising FWR3 mutations (Supplementary Figure S9), pointing to surviving sequencing errors in low-read-support sequences. Removing PRJNA591804 restores the Jaffe-like subdiagonal neutral-deviation heatmap in Supplementary Figure S5c.

**Figure S6.**
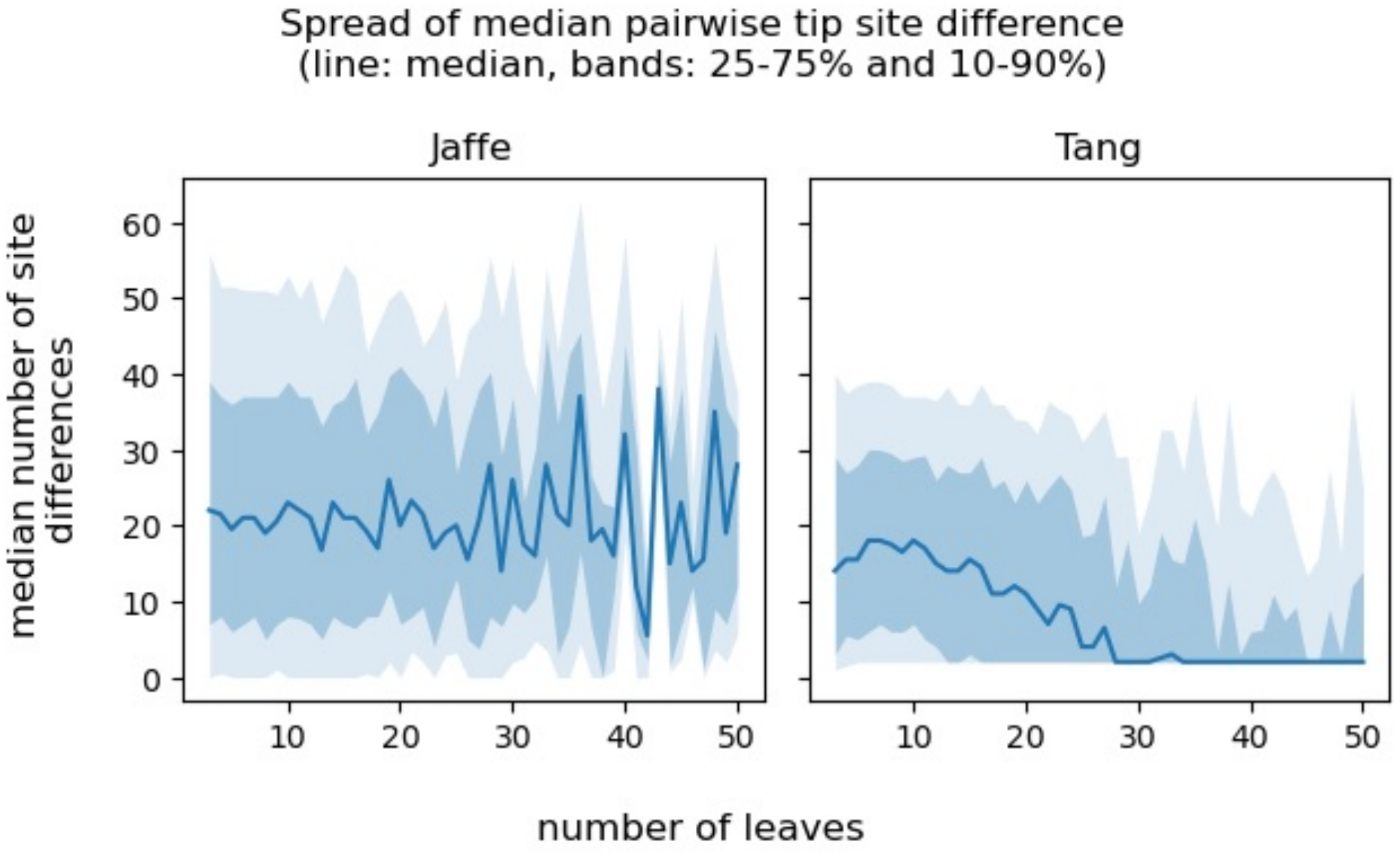
Distribution of within-tree median pairwise leaf Hamming distances in Jaffe (left) and Tang (right). Larger Tang trees show a heavy concentration near pairwise Hamming distance ≤ 2 absent in Jaffe.

**Figure S7.**
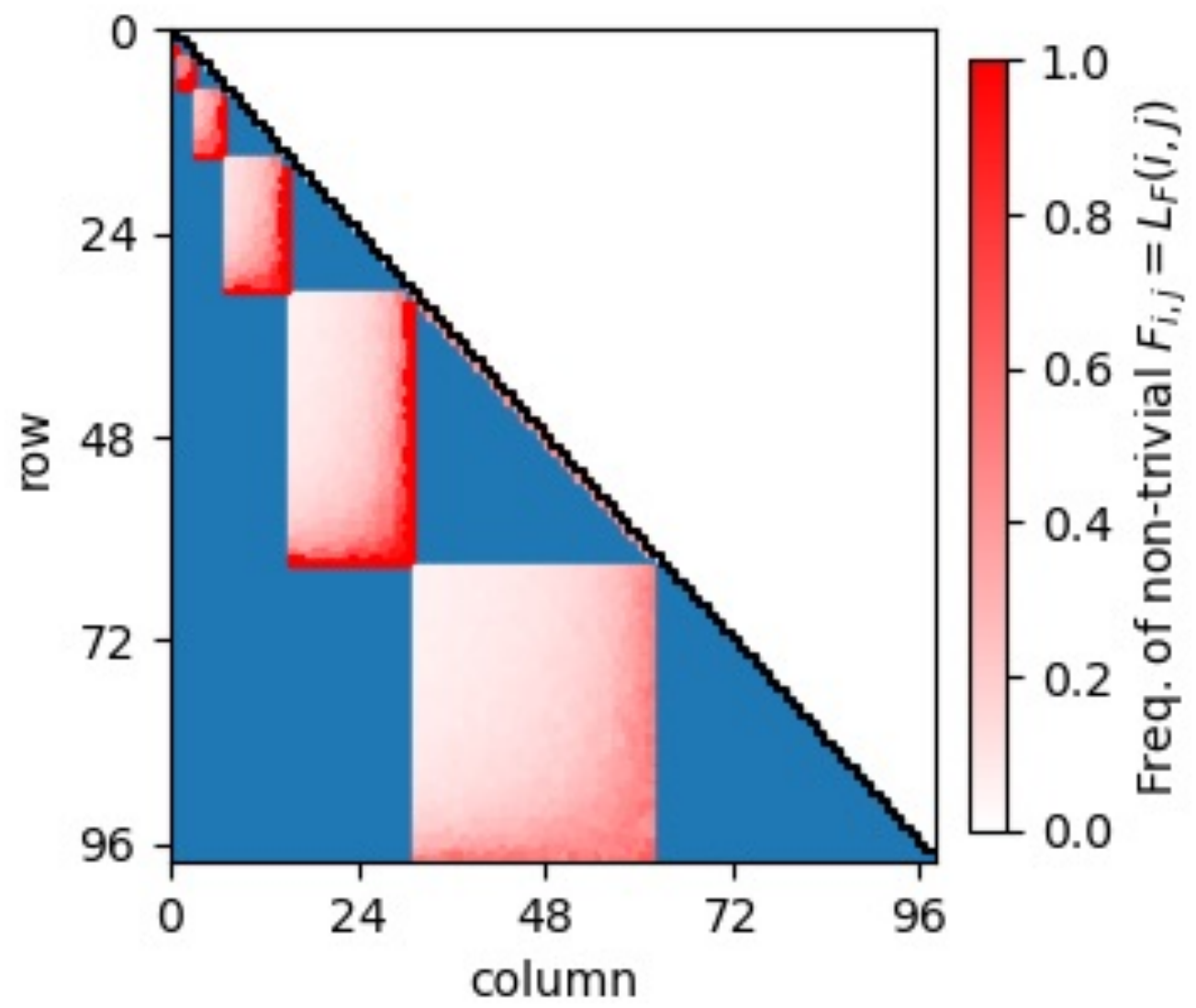
Non-trivial cell structure of level-ranked complete full binary trees (*n* = 50 tips, 10,000 random level-respecting rankings). Blue cells are guaranteed trivial by Proposition S6; red shading shows the empirical frequency of *F*_*i,j*_ = *L*_*F*_ (*i, j* ) within the dyadic rectangles along *j* ≈ *i*/2.

**Figure S8.**
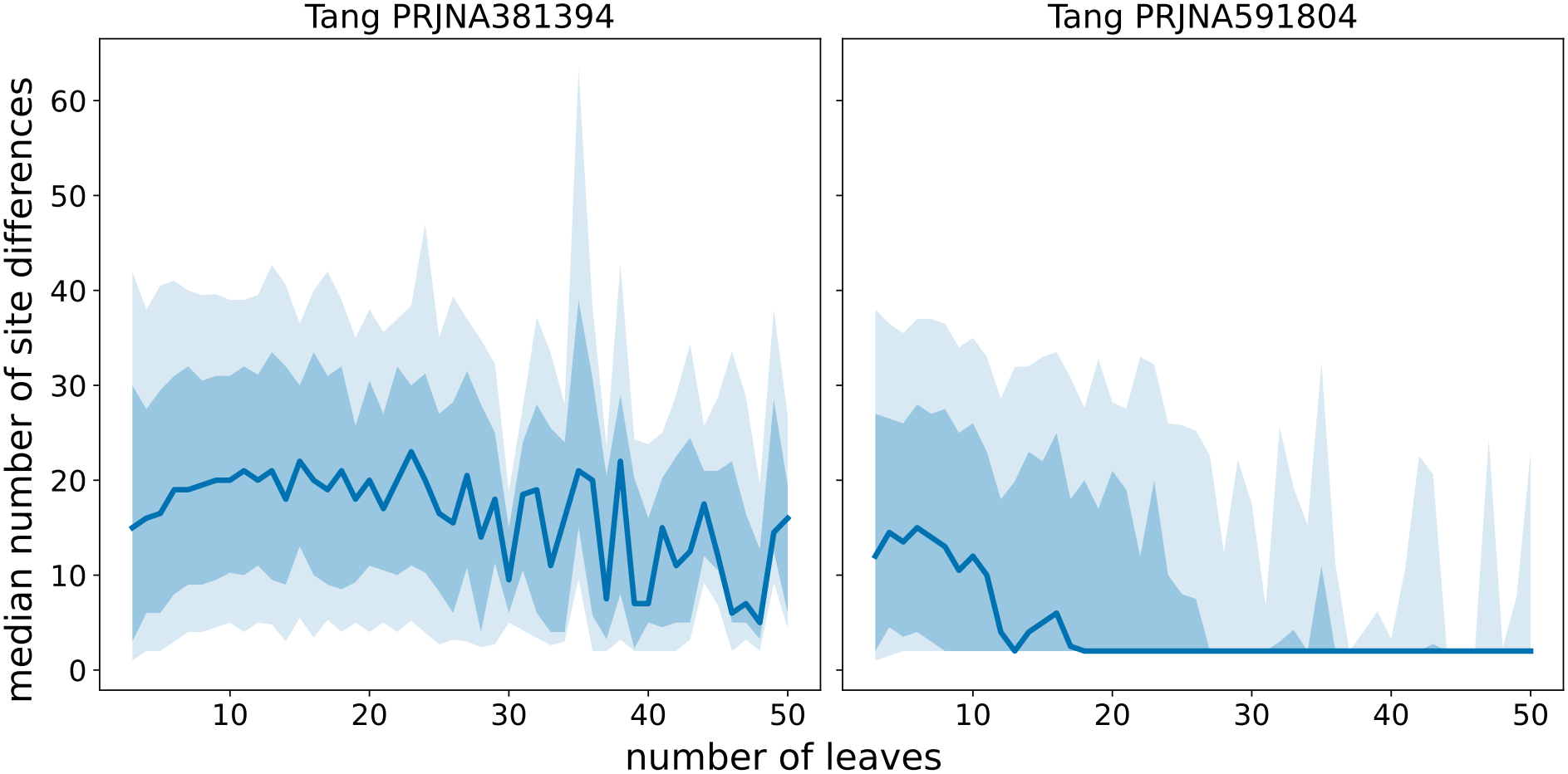
Median pairwise leaf Hamming distances stratified by the two Tang BioProjects (PRJNA381394 vs. PRJNA591804). Low-Hamming-distance large trees originate almost exclusively from PRJNA591804.

**Figure S9.**
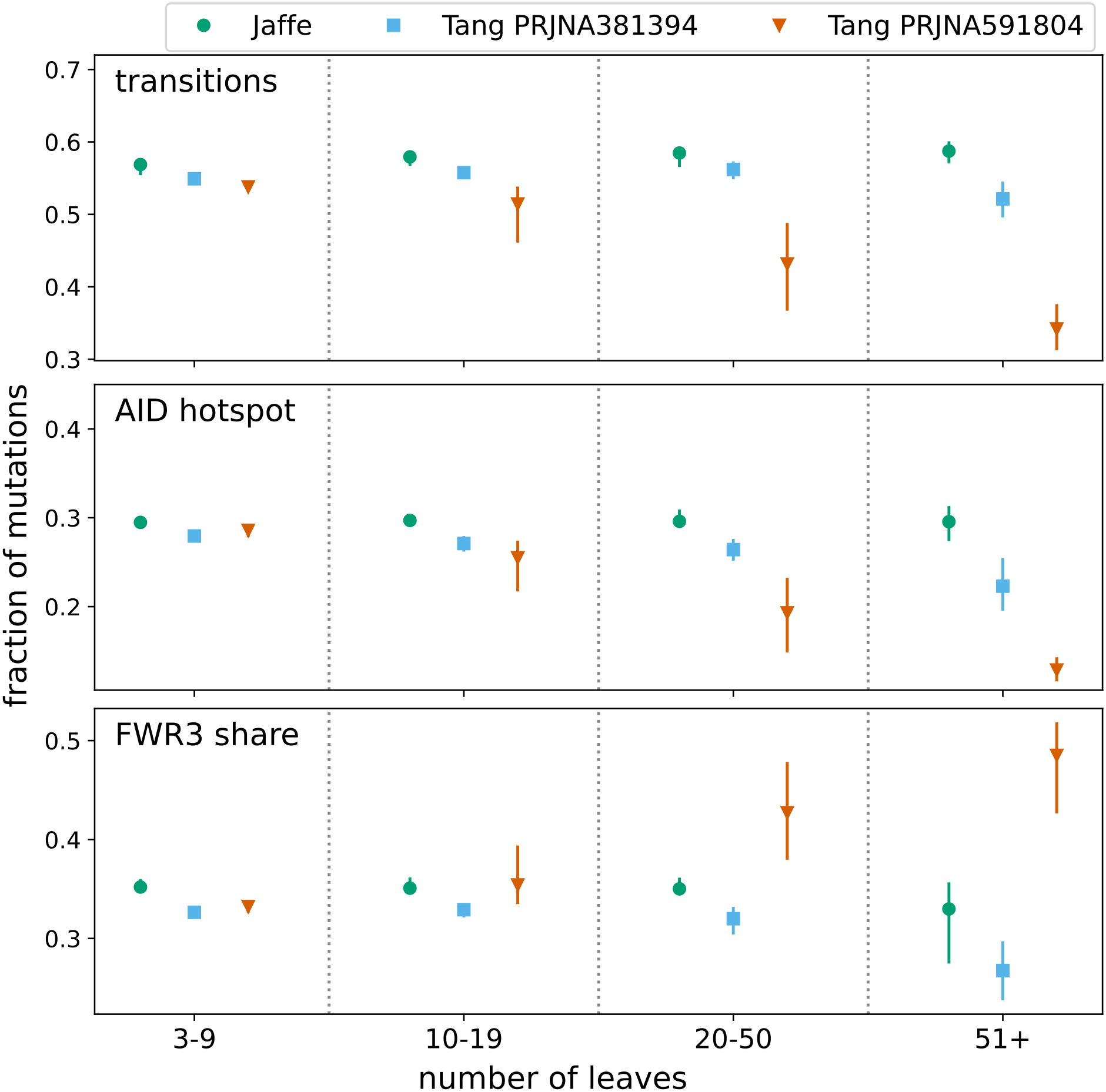
Pendant-edge mutation profiles across tree sizes for Jaffe, Tang PRJNA381394, and Tang PRJNA591804. Large PRJNA591804 trees exhibit depressed transition and AID-hotspot fractions and elevated FWR3 mutation fractions relative to Jaffe and PRJNA381394 (error bars: 95% sample-clustered bootstrap CIs over 1,000 replicates).

**Figure S10.**
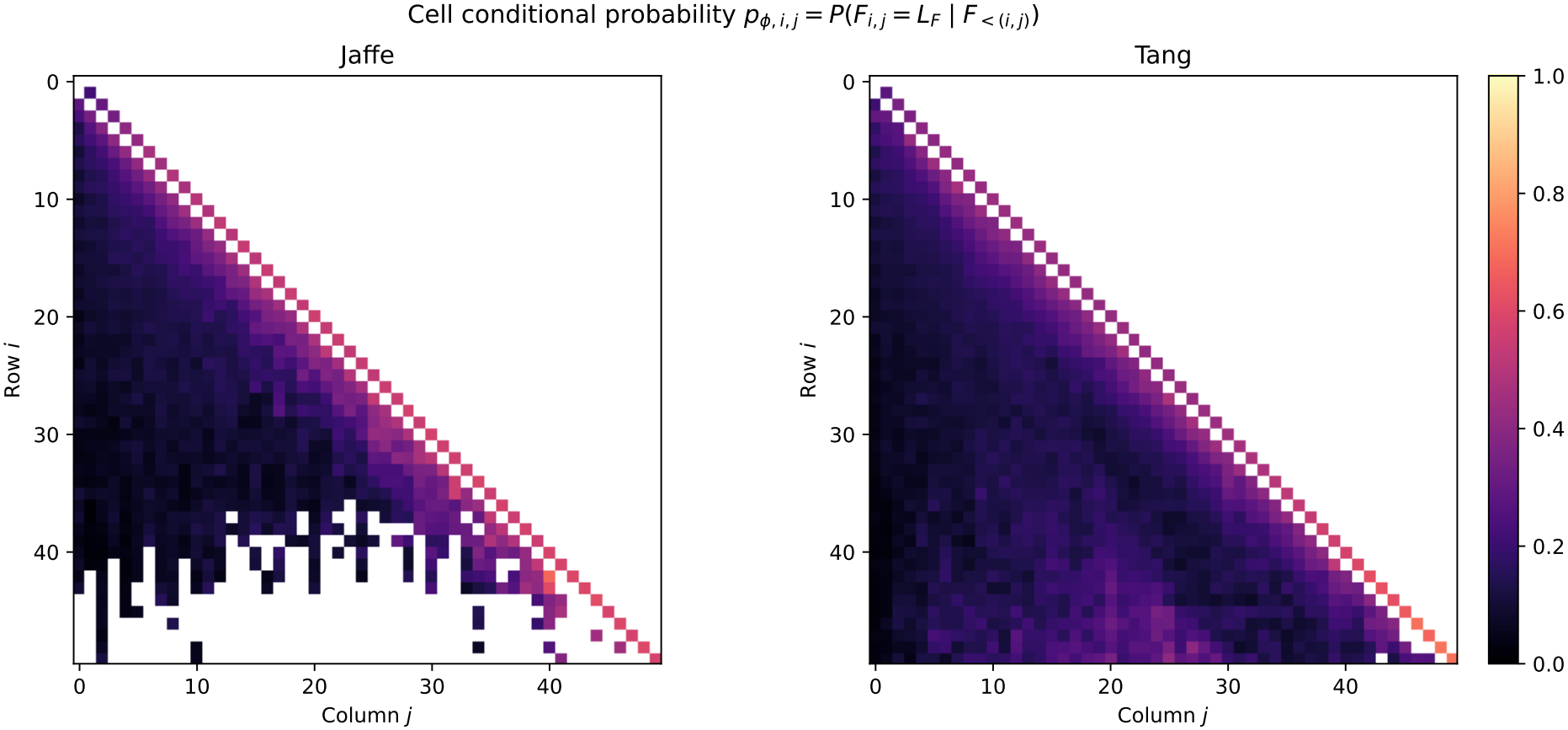
Hazard-recovered cell conditional probabilities *p*_*ϕ,i,j*_ reproduce the F-matrix heatmap diagnostic in a single reverse cumulative sum. Mean lower-value conditional probability *p*_*ϕ,i,j*_ = *p*_*ϕ*_ (*F*_*i,j*_ = *L*_*F*_ (*i, j*) | *F*_*<*(*i,j* )_ ) computed from the trained `TimetreeLM` models via (23) over non-trivial test cells for Jaffe (left) and Tang (right). Tang exhibits the elevated diagonal band near *j* ≈ *i*/2 characteristic of resolved polytomies, while the rightward climb toward 1 along every row reflects the survival-tail inflation removed by Supplementary Figure S5.

**Figure S11.**
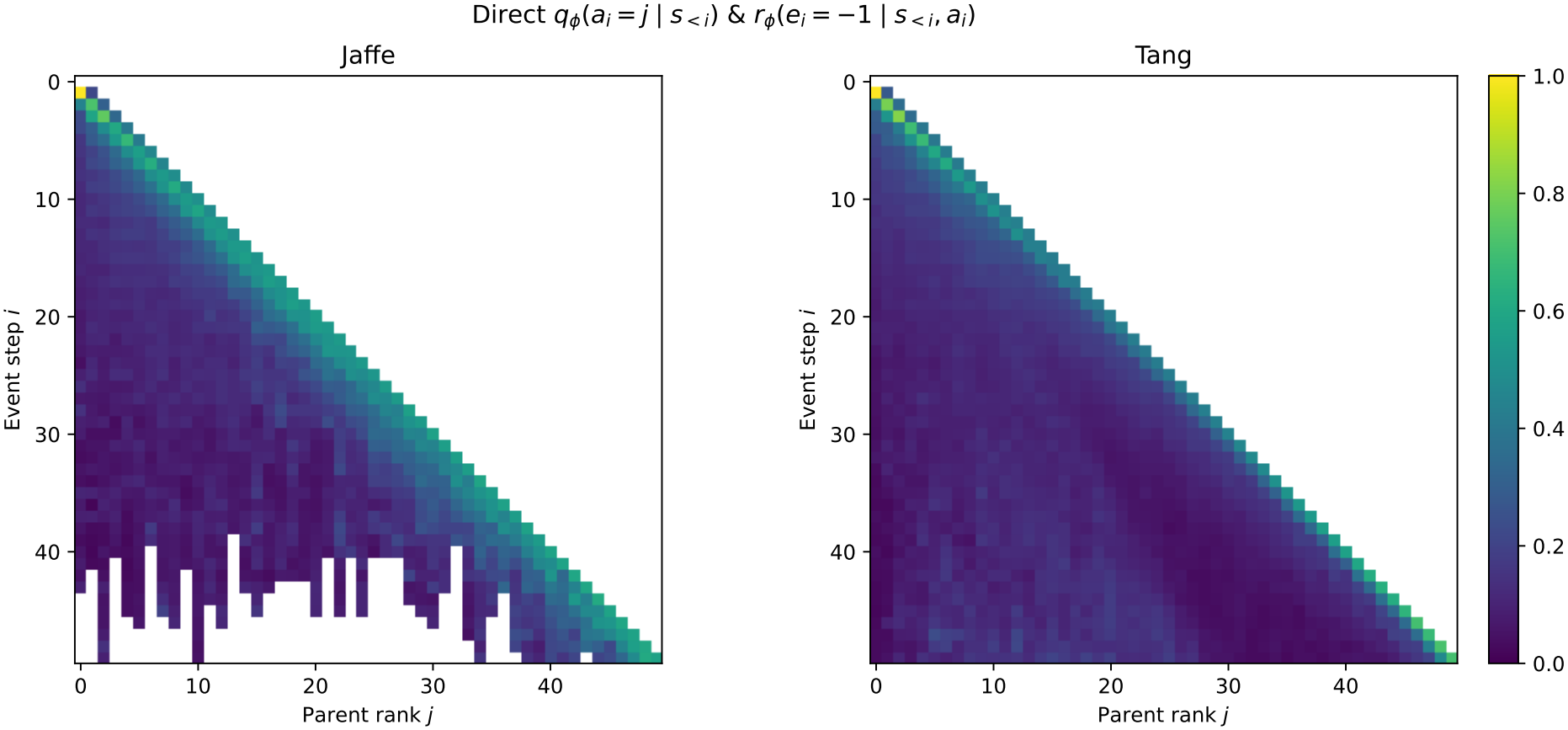
Direct parent-attachment probabilities *q*_*ϕ*_ (*a*_*i*_ = *j* | s_*<i*_ ) and diagonal sampling probabilities *r*_*ϕ*_ (*e*_*i*_ = −1 | s_*<i*_, *a*_*i*_ ) on Jaffe and Tang B-cell trees. Off-diagonal entries show mean attachment probabilities over active candidates (*D*_*i*−1,*j*_ ≥ 1); diagonal entries show mean sampling probabilities on non-trivial steps. Tang (right) displays a distinct low-probability valley across *j* ∈ [20, 35] for *i* ∈ [30, 49] absent in Jaffe (left).

**Figure S12.**
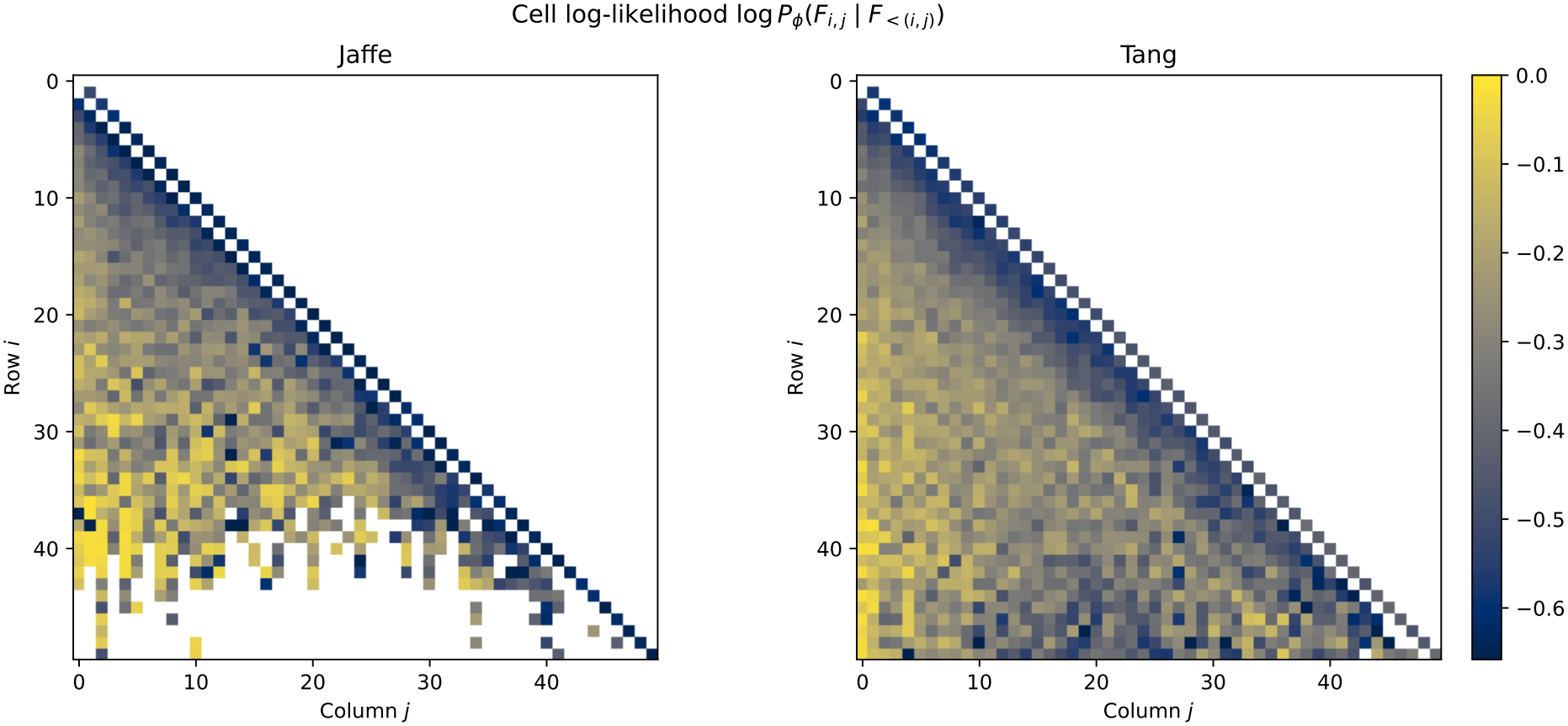
Hazard-recovered cell log-likelihoods log *p*_*ϕ*_ (*F*_*i,j*_ | *F*_*<*(*i,j* )_ ) on Jaffe and Tang B-cell trees. Computed directly from the trained `TimetreeLM` models via (23) over non-trivial test cells.

